# Normative modelling of morphological representations for zero-shot anomaly detection in brain MRI

**DOI:** 10.64898/2026.12.10.772855

**Authors:** Jichang Zhang, Feng Li, Jingwen Hu, Zekun Yang, Shaoxian Li, Yiyu Zhang, Jie Jiang, Alzheimer’s Disease Neuroimaging Initiative, Tongtong Che, Shuyu Li

## Abstract

Unsupervised anomaly detection models typically learn normative image appearances from healthy brain MRI scans and quantify deviations from these norms to flag potential pathology. However, robust detection across diverse disorders and age groups remains challenging. Here we present Normorph, a normative morphological representation framework that models healthy brain anatomy across the human lifespan for zero-shot anomaly detection. Normorph jointly learns age- and sex-specific anatomical templates and their alignment to individual scans, generating multiscale morphological representations through a pyramid registration network. Normalising flows model the joint feature distribution given age, sex, spatial coordinates and coarser-scale features, yielding likelihood-based voxel-wise anomaly maps. We evaluated Normorph across multiple brain disorders in participants aged 6–98 years. Across synthetic abnormalities, glioma and stroke lesions, Normorph achieved a mean voxel-wise AUROC of 0.821, and relative gains over each benchmark’s best baseline averaged 24.0%. The same model identified atypical brain morphology across the lifespan, ranging from neurodevelopmental to neurodegenerative disorders. As a unified framework for interpreting structural brain MRI across the human lifespan, Normorph illustrates the clinical promise of disease-agnostic abnormality detection.

## Introduction

Detecting anatomical abnormalities in structural brain MRI, i.e. identifying regions of potential pathology, is important for assessing individual brain health. However, reviewing volumetric scans such as T1-weighted (T1w) MRI is time-consuming, with expert visual assessment taking around 3–15 minutes per scan [1, 2]. Artificial intelligence (AI)-based methods can assist clinicians and researchers by providing automated abnormality assessments within seconds. Many existing approaches rely on supervised learning from clinical images paired with expert annotations. These include disease classification from diagnostic labels [3, 4] and lesion segmentation from expert-provided masks [5, 6]. However, large brain MRI datasets are often assembled around specific disorders and therefore cover only part of the spectrum of abnormalities seen in clinical practice [7]. Even when a disorder is represented, there may be too few labelled scans for supervised models to learn patterns that generalise to new patients, an *n=small* problem that is particularly acute for rare disorders [8].

An alternative learning paradigm is *unsupervised anomaly detection*, which requires no annotated pathological scans for training. A common strategy is to learn anatomical patterns from healthy training scans and quantify local deviations from these patterns in new individuals [9]. This idea of assessing individuals against healthy population norms is also central to *normative modelling* in neuroimaging, which uses statistical models to estimate how anatomical measures vary with demographic covariates [10–12]. In unsupervised anomaly detection, *normative representation modelling* realises this principle with deep learning, often using generative models to learn healthy anatomical patterns directly from MRI [13]. By scoring deviations from learned healthy patterns rather than disease examples, it enables zero-shot detection of unseen pathologies. In practice, anomaly scores are commonly derived in two ways. Reconstruction-residual scoring uses models such as variational autoencoders (VAEs) or diffusion models to reconstruct or restore an input image. Differences between the input and its reconstruction serve as anomaly scores, under the assumption that models trained on healthy scans reproduce abnormalities less faithfully than healthy anatomy [13, 14]. Normative-distribution scoring instead uses deep generative models to estimate the distribution of healthy variation and quantify how atypical an observation is under it. Scores can be based on the likelihood of learned MRI representations [15] or on standardised deviations from covariate-specific population norms [16].

Although the two approaches score abnormalities differently, what they can detect depends on which anatomical features they use to characterise healthy patterns. In structural brain MRI, morphology informs clinical interpretation and research on development, ageing and disease [11]. Representing brain morphology is challenging because it is geometrically complex, encompassing the local shapes and topology of brain structures. This complexity also reflects spatial dependencies: morphology covaries across brain regions [17]. Existing methods struggle to represent this complexity, leaving two key obstacles for accurate detection across anomaly types. (i) Reconstruction and contrastive learning encode MRI into latent representations that capture rich anatomical information [13, 18]. However, their objectives can prioritise image appearance without explicitly requiring features to encode anatomical geometry. Specifically, reconstruction emphasises low-level image details such as pixel intensities [19], whereas contrastive learning may favour texture over shape [20]. (ii) Spatial context helps assess whether a local anatomical feature is unusual given the anatomy elsewhere in the brain. Existing methods incorporate this context during feature encoding via convolution or attention [21, 22], or by modelling dependencies across locations. Spatial context also depends on scale: different spatial resolutions reveal complementary aspects of brain anatomy and distinct patterns of development and ageing [23]. Yet assessing deviations at one scale in isolation overlooks how local features vary with broader anatomical patterns.

To address (i), we turn to *deformable registration*, a geometric alignment task that estimates a dense deformation field describing individual morphology relative to a reference image. Deformation-based morphometry (DBM) uses these fields to quantify local expansion, contraction and displacement [24]. For example, registration-derived Jacobian determinants have revealed stable and replicable anatomical signatures of lifespan adversity [25]. The features a registration network learns to match anatomical structures can themselves represent individual morphology and have been used for segmentation, brain MRI classification and synthesis [26–28]. In practice, systematic anatomical differences between an individual scan and a demographically mismatched reference (e.g. a scan from another individual or a public template) can complicate alignment [29, 30]. Conditioning templates on demographic factors, particularly age, can improve anatomical alignment across the lifespan and may in turn help registration networks better represent individual brain morphology. To address (ii), coarse-to-fine (pyramid) registration learns representations across multiple spatial resolutions by progressively refining alignment [31]. Modelling joint distributions of these multiscale representations in healthy populations would incorporate cross-scale anatomical relationships into anomaly detection, allowing local deviations at finer scales to be evaluated in the context of broader anatomical patterns captured at coarser scales.

Here we introduce Normorph, a normative representation modelling framework combining registration-based feature learning with cross-scale probability modelling to detect anatomical abnormalities in T1w brain MRI (Fig. 1). A pyramid registration network (PRNet) aligns age- and sex-specific templates to individual scans to extract geometrically grounded multiscale representations from intermediate layers. Conditional normalising flows—a class of deep generative models—learn their healthy joint distribution conditioned on age, sex, spatial coordinates and coarser-scale latent representations, yielding voxel-wise anomaly scores from feature likelihoods at inference. We evaluate Normorph across nine abnormality types spanning ages 6–98 years, including external datasets without age or sex metadata, benchmarking focal localisation on four synthetic abnormalities and annotated glioma and stroke lesions, and assessing distributed alterations in autism spectrum disorder (ASD) and across the Alzheimer’s disease (AD) spectrum as neurodevelopmental and neurodegenerative exemplars. We also introduce a morphological ageing score (MAS) indicating whether abnormal morphology appears older or younger than chronological age, develop a retraining-free new-site adaptation strategy to mitigate site effects, and measure inference time and resource requirements to assess deployment feasibility.

**Figure 1:**
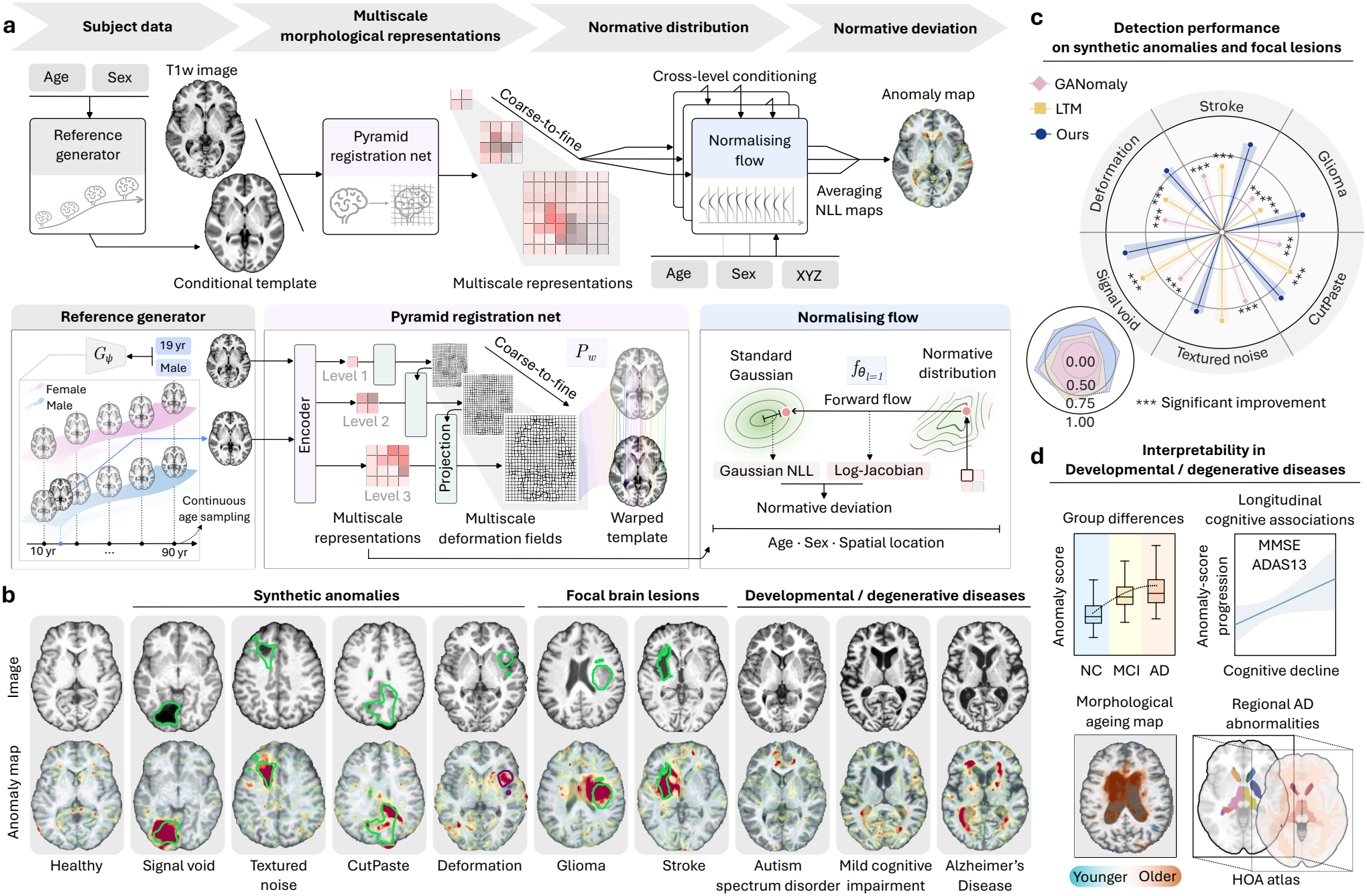
Normorph detects individual anatomical abnormalities. **a**, Normorph inference. Given a T1w image and the participant’s age and sex, Normorph generates a conditional template and registers it to the individual image. Morphological representations extracted at three spatial scales are evaluated by conditional normalising flows given age, sex, spatial coordinates and coarser-scale context. Level-specific deviation maps are averaged at image resolution to form an anomaly map of departures from healthy morphology. Insets show template generation, coarse-to-fine registration with pre-displacement feature extraction, and local likelihood scoring at a Level 1 location. **b**, Example anomaly maps for a control scan, four synthetic abnormalities, glioma, stroke, ASD, mild cognitive impairment (MCI) and AD. Outlines indicate lesion or synthetic-anomaly masks where available. **c**, Mean voxel-wise AUROC for Normorph, LTM and GANomaly across six anomaly-localisation tasks. Stars indicate significant improvements by Normorph over baselines (\*\*\**P* < 0.001, two-sided paired Wilcoxon tests, Holm–Bonferroni-adjusted). **d**, Schematic overview of clinical applications across neurodevelopmental and neurodegenerative diseases (illustrated using the AD spectrum as an example): diagnostic group differences in anomaly scores, longitudinal associations between anomaly progression and cognitive decline, voxel-wise morphological ageing maps indicating older- or younger-appearing anatomy relative to chronological age, and regional analyses of AD-associated abnormalities and ageing.

## Results

### Conceptual framework of Normorph

We developed Normorph, a normative representation modelling framework for unsupervised detection of structural brain abnormalities using only healthy training data (Fig. 1a). Its central idea is to treat registration-derived intermediate features as multiscale descriptors of individual morphology. To this end, the framework integrates three components: a reference generator producing age- and sex-conditioned templates, a pyramid registration network learning these multiscale representations, and conditional normalising flows modelling their age- and sex-specific joint distributions to capture expected morphological patterns and cross-scale dependencies. With conventionally preprocessed T1w MRI as its sole imaging input, Normorph uses these learned distributions to map voxel-wise deviations from healthy morphology.

First, Normorph describes individual morphology relative to a *template*, a reference image of typical healthy brain anatomy. Registering this template to an individual’s MRI captures brain shape under topology-preserving regularisation. Because healthy anatomy varies with age and sex, a single fixed template fits some groups better than others, limiting consistent registration across the lifespan. Normorph therefore jointly trains a reference generator and a registration network on control scans to produce age- and sex-conditioned templates [32, 33]. This generator models template anatomy as a continuous, nonlinear function of age for each sex, enabling template generation at intermediate ages unseen in training. During training, a centrality constraint drives displacement fields towards zero mean across demographically matched controls, anchoring each conditional template near the geometric centre of its healthy cohort. At inference, generating the template from age and sex alone (Fig. 1a, left inset) prevents pathology in the target scan from biasing the reference.

Second, to retain the complementary anatomical information expressed across spatial scales [23], Normorph learns *morphological representations* through pyramid registration. A shared-weight three-dimensional convolutional feature pyramid encodes the conditional template and individual image, capturing local neighbourhood context at each location. Alignment proceeds from coarse to fine across feature grids with spacings of 8, 4 and 2 mm (Fig. 1a, middle inset), with coarser anatomical context guiding finer-scale matching to help resolve local alignment ambiguity [34, 35]. During alignment, the network combines individual-image features, warped template features and their local correlations. These representations describe local shape and spatial relationships to the conditional template in individual-image space. We extract these representations prior to predicting the displacement field and use them for normative modelling.

Third, estimating the high-dimensional joint distribution of these multiscale representations requires flexible generative models with tractable likelihoods for anomaly scoring. Further, morphology can be typical of the healthy population overall yet atypical for an individual’s age and sex, motivating conditional modelling across the lifespan. Normorph therefore learns these age- and sex-specific distributions from healthy cohorts using *conditional normalising flows* based on RealNVP [36]. Through invertible transformations and the change-of-variables formula, they enable exact density evaluation. At each scale, a conditional normalising flow models the joint distribution of feature channels given age, sex and spatial location (Fig. 1a, right inset). Finer-scale distributions are additionally conditioned on coarser-scale representations, so local matching patterns are assessed within the individual’s broader anatomical context. Under these learned distributions, lower likelihoods (higher negative log-likelihood, NLL) indicate less typical patterns. At inference, we standardise local NLLs against healthy validation scans, retain positive deviations and average the three scale-specific maps at image resolution.

Thus, a single Normorph model operates across disorders and the lifespan, including on scans lacking age or sex metadata (Fig. 1b). Across the six focal-lesion benchmarks (synthetic abnormalities, glioma and stroke), Normorph significantly outperformed LTM [37] and GANomaly [38] in voxel-wise area under the receiver operating characteristic curve (AUROC) on five tasks (Fig. 1c). Anomaly maps aggregate into whole-brain scores—supporting AD and ASD group comparisons and longitudinal cognitive analyses—and Harvard–Oxford atlas (HOA) profiles identifying the most strongly deviating regions and their age-related trajectories. Varying the age condition of both the template and feature distributions further yields voxel-wise maps of older- and younger-appearing morphology relative to chronological age, offering interpretable anatomical views for clinical MRI review and neuroimaging research (Fig. 1d, AD example).

### Study data

The study included development, internal test and external test sets (Fig. 2a,b). The development set comprised 4,200 scans spanning 5.9–95.0 years (35.4 ± 22.9 years; 2,179 scans from female participants), with 561 scans reserved for model selection, NLL calibration and anomaly-threshold estimation. The internal test set included 4,324 acquired scans from normal controls (NC) and individuals with ASD, mild cognitive impairment (MCI) or AD, spanning 6.0–98.0 years (52.1 ± 27.5 years; 1,930 scans from female participants). An additional 2,000 synthetically altered scans were generated from control scans in the internal test set. The external test set comprised 1,971 glioma and stroke scans. Internal test scans came from datasets that also contributed healthy scans to the development set, whereas external test scans came from datasets not used for development and lacked age and sex metadata. Detailed dataset composition is provided in Supplementary Tables 1–3.

**Figure 2:**
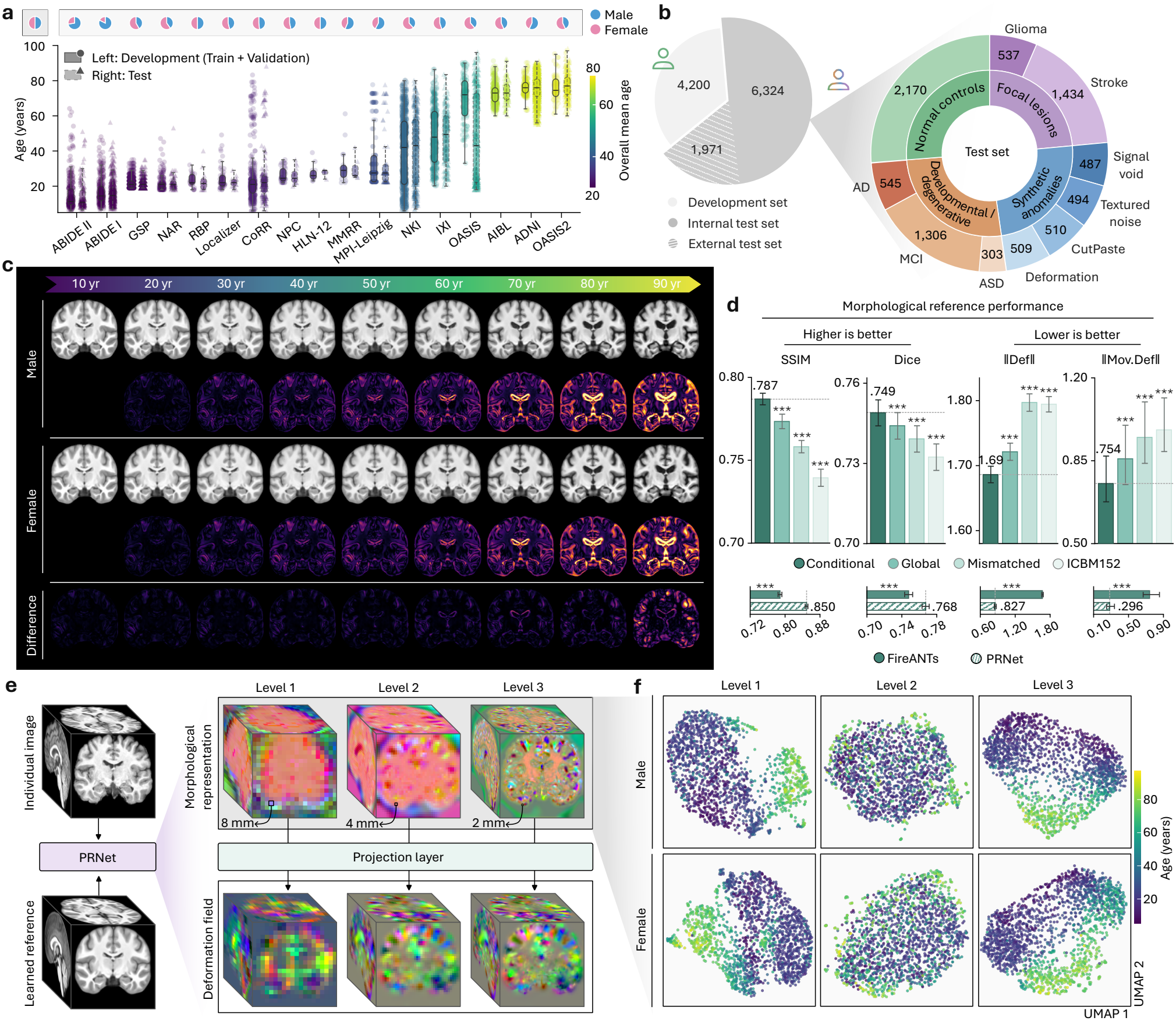
Study data, conditional templates and multiscale representations. **a**, Scan-level age distributions across development (training and validation) and test partitions; colour indicates mean age and pie charts show sex proportions. **b**, Dataset composition. Left, scan counts and proportions across development, internal test and external test sets. Right, internal test data include controls, developmental and degenerative diseases and synthetic abnormalities; external test data include focal lesions. Synthetic abnormalities were generated from internal control scans. **c**, Age- and sex-conditioned templates across the lifespan. Heatmaps show within-sex differences from the age-10 template and between-sex differences at each age. **d**, Template (top, FireANTs) and registration (bottom, conditional templates) evaluation on the validation set. Bars show means with 95% bootstrap confidence intervals (CIs); \*\*\**P* < 0.001 versus the conditional template (top; Holm–Bonferroni-adjusted) or FireANTs (bottom), two-sided paired Wilcoxon tests. SSIM (*n* = 561 scans) and tissue Dice (*n* = 290 pairs) measure anatomical agreement; ‖Def‖ (*n* = 561 scans) and ‖Mov.Def‖ (*n* = 18 age bins) quantify individual and age-bin mean displacement magnitude, respectively. **e**, Principal-component visualisations of eight-channel morphological representations at three levels and their corresponding displacement fields. **f**, UMAP embeddings of scan-level morphological representations, displayed separately by sex and coloured by age. Each point represents a scan.

### Learned conditional templates and morphological representations

The learned conditional templates exhibited age-related morphological changes—including ventricular enlargement and alterations in surrounding brain tissue—alongside sex-related anatomical differences (Fig. 2c). To test whether demographic conditioning improved anatomical correspondence, we compared four templates within a registration-based evaluation framework using FireANTs [39] on the validation set (Fig. 2d, top): the age- and sex-matched conditional template, an unconditioned global template learned from the development set, a mismatched conditional template assigned a different age or sex, and the external ICBM152 template. Across all metrics, the matched conditional template significantly outperformed every alternative (all *P <* 0.001); relative to the next-best global template, it improved mean SSIM (0.787 versus 0.773) and tissue Dice (0.749 versus 0.744) while reducing both the mean individual deformation magnitude (1.686 versus 1.721 mm) and the magnitude of the age-bin mean deformation field (0.754 versus 0.858 mm).

We next evaluated our trained PRNet against FireANTs on the matched conditional templates (Fig. 2d, bottom). PRNet further significantly improved mean SSIM (0.850 versus 0.787) and tissue Dice (0.768 versus 0.749), while reducing the mean individual deformation magnitude from 1.686 to 0.827 mm and the magnitude of the age-bin mean deformation field from 0.754 to 0.296 mm (all *P <* 0.001). These gains came with minimal local folding: 0.3% of voxels had negative Jacobian determinants with PRNet, versus 0% for FireANTs.

The intermediate registration features provided multiscale morphological representations for normative modelling, with intermediate features at the three levels capturing distinct spatial patterns (Fig. 2e). In UMAP embeddings of scan-level representations, both sexes exhibited clear age-related organisation at levels 1 and 3, whereas level 2 showed greater mixing across ages (Fig. 2f). This residual age structure in the learned feature space directly motivates demographic conditioning of the normative distributions.

### Assessment of Normorph using synthetic abnormalities

To evaluate localisation under controlled conditions, we generated 2,000 synthetic scans by injecting four abnormality types—signal voids, textured-noise perturbations, CutPaste lesions and local deformations (Fig. 3a)—into internal control test scans using irregular masks of systematically varied sizes that provided voxel-level ground truth (Fig. 3b). We benchmarked Normorph against seven established normative methods for anomaly detection (MorphAEus [40], LTM [37], AutoDDPM [14], GANomaly [38], CRADL [15], PostCVAE [41] and PriorCVAE [16]).

**Figure 3:**
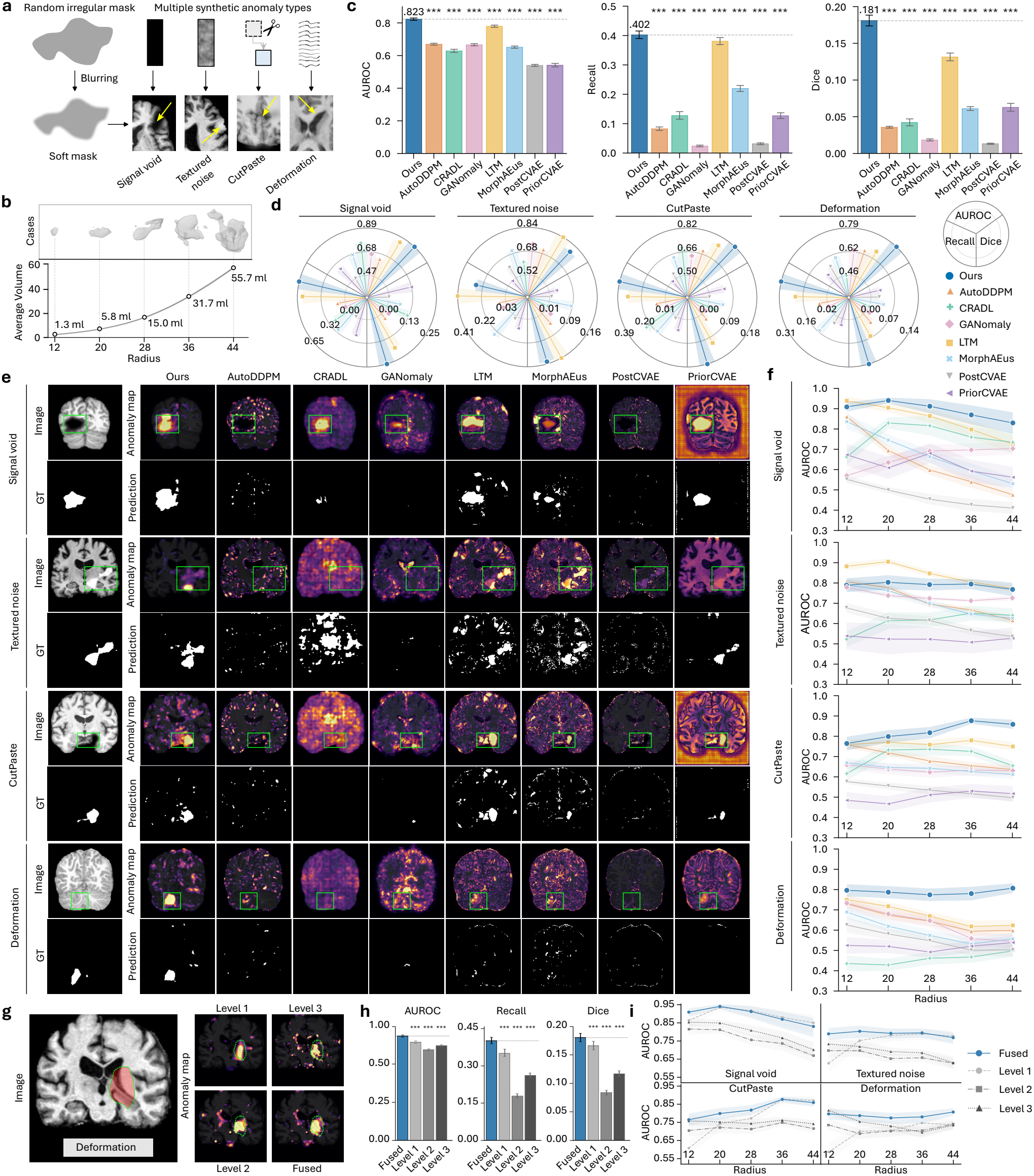
Normorph improves localisation of diverse synthetic abnormalities. **a**, Synthesis of signal voids, textured noise, CutPaste and local deformation. **b**, Example masks and volumes across synthesis radii (voxels; volumes in ml). **c**, AUROC, recall and Dice for Normorph and seven baselines. **d**, Mean performance by anomaly type; sectors denote metrics and rays denote methods, with separate radial scales. **e**, Example anomaly maps and binary predictions alongside input images and ground-truth masks (GT). Green boxes mark abnormality locations. **f**, Mean AUROC across anomaly types and radii. **g**, Level-specific and fused anomaly maps for an example of a synthetic local deformation, with the anomaly mask outlined in dashed green throughout and shaded in red on the input image. **h**, Level-specific and fused performance. **i**, Level-specific and fused AUROC across anomaly types and radii. Overall evaluations (**c,h**) used all 2, 000 synthetic scans, which were stratified by anomaly type and radius in **d,f,i**; **c,f,h,i** show means with 95% bootstrap CIs. Stars indicate significant improvements of Normorph over baselines and of fusion over individual levels (\*\*\**P* < 0.001, two-sided paired Wilcoxon tests, Holm–Bonferroni-adjusted).

Across all 2,000 synthetic scans, Normorph significantly outperformed all seven comparators in mean AUROC (0.823), recall (0.402) and Dice (0.181; all *P <* 0.001; Fig. 3c), representing relative gains of 5.5%, 5.6% and 37.7%, respectively, over the strongest baseline, LTM. Stratified by abnormality type, Normorph achieved the highest mean AUROC on signal voids, CutPaste and local deformations, trailing only LTM on textured noise (0.789 versus 0.839; Fig. 3d). Qualitative maps illustrated localised responses across all four types, with particularly sharp localisation of geometric deformations where comparators produced diffuse activations (Fig. 3e). Across abnormality radii, Normorph exhibited stronger size robustness than competing methods (Fig. 3f). It matched or led all comparators across signal voids and held steady on textured noise as LTM declined toward convergence at the largest radius; on deformations and CutPaste, it avoided the large-lesion drop-off seen in strong baselines, outperforming LTM at the largest radius on both (0.807 versus 0.624 and 0.859 versus 0.750, respectively).

Scale-specific anomaly maps (ordered coarse to fine, levels 1–3) showed that multiscale fusion preserved the target signal while suppressing off-mask responses at the finer scales (levels 2 and 3; Fig. 3g). Overall, fusion significantly outperformed every individual scale across all metrics (all *P <* 0.001; Fig. 3h), improving over the strongest single scale (level 1) in mean AUROC (0.823 versus 0.776), recall (0.402 versus 0.352) and Dice (0.181 versus 0.167). The best-performing single scale varied by abnormality type and radius (Fig. 3i). Level 1 led at all radii for signal voids and at larger radii for textured noise and CutPaste, while level 3 led at the smallest radius for the other three types. For local deformations, level 2 showed the least variation in AUROC across radii and had the highest single-scale AUROC at the largest radius. Fusion achieved the highest mean AUROC in 13 of the 20 type–radius combinations.

### Assessment of Normorph using real-world data

Moving beyond synthetic perturbations, we evaluated Normorph across real-world clinical cohorts. In Alzheimer’s disease and autism spectrum disorder, we assessed diagnostic deviations, cognitive relevance, regional abnormalities and morphological ageing. We then tested out-of-distribution lesion localisation in external glioma and stroke cohorts, alongside ablations of learned representations, multiscale modelling and cross-scale conditioning.

#### Normative deviations across the Alzheimer’s disease spectrum

Across the age range shown, Normorph whole-brain anomaly scores were generally highest in AD, intermediate in MCI and lowest in NC (Fig. 4a), aligning with prior observations of greater neuroanatomical deviation with increasing clinical impairment along the AD spectrum [42]. Among scans acquired at ages 55 years and older, all three diagnostic-group comparisons were significant for Normorph (*P <* 0.001); LTM also distinguished the three groups, whereas GANomaly showed no significant group differences. Among participants whose diagnostic category changed during follow-up, Normorph scores generally rose with greater clinical impairment, whereas corresponding trajectories from LTM and GANomaly were less consistent. Spatially, group-average maps showed progressively prominent abnormalities around the lateral ventricles and hippocampal regions across NC, MCI and AD (Fig. 4b)—matching AD-associated ventricular enlargement and hippocampal atrophy [43]—patterns that were less apparent in maps from LTM and GANomaly.

**Figure 4:**
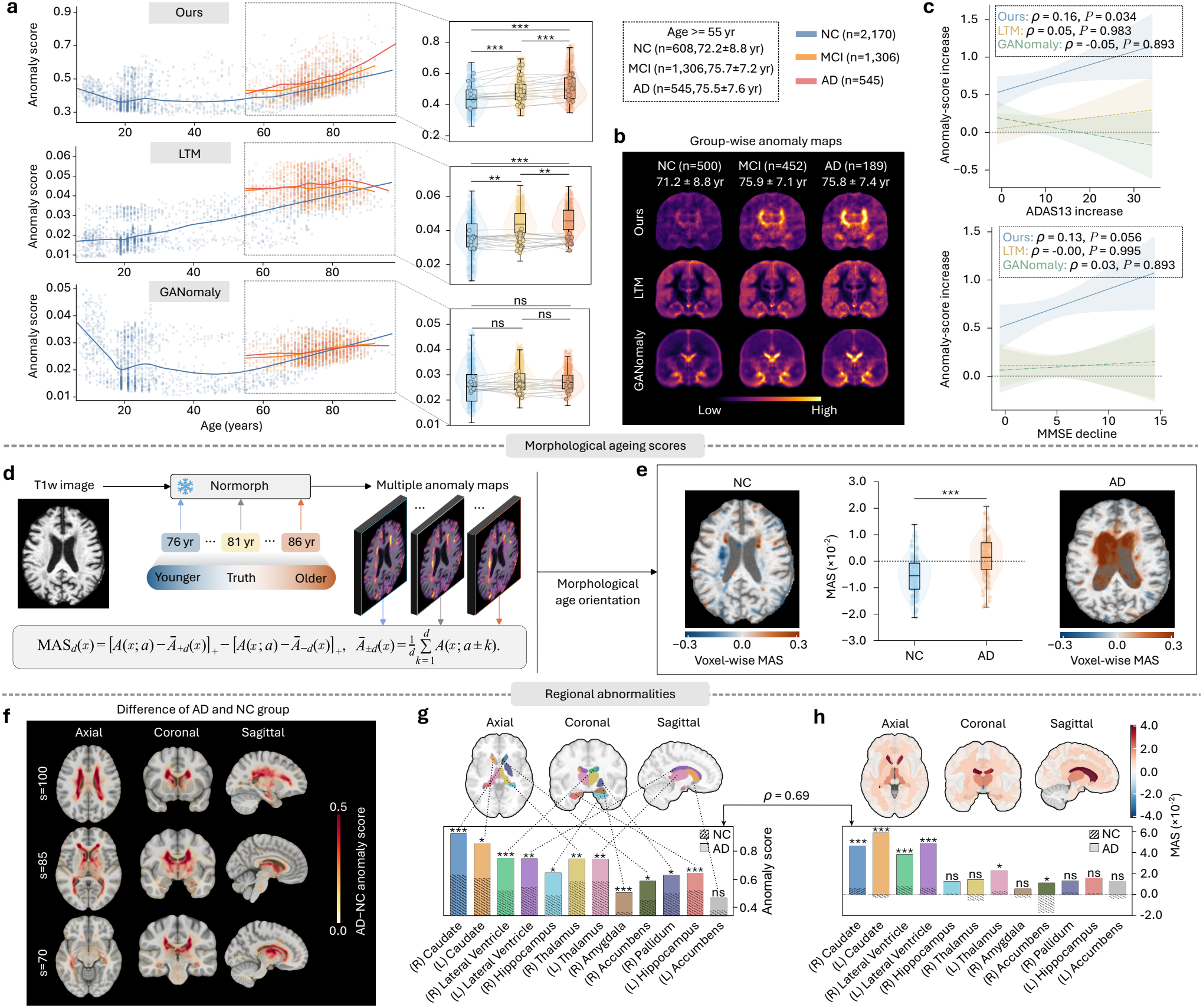
Normorph maps disease-associated morphological deviations and ageing patterns. **a**, Whole-brain anomaly scores across age in NC, MCI and AD for Normorph, LTM and GANomaly (*n* = 4, 021 scans; lines connect consecutive visits within participants). Curves show age trends; dashed boxes mark scans at age ≥ 55 years, with group comparisons shown alongside (*n* indicates scans). **b**, Group-mean anomaly maps across methods for scans at age ≥ 55 years. **c**, Associations between cognitive and anomaly-score slopes in ADNI (*n* = 234 participants per association). MMSE slopes are sign-reversed and anomaly-score slopes standardised within method. Lines show linear fits with 95% CI; annotations report two-sided Spearman’s *ρ* and Holm–Bonferroni-adjusted *P* values. **d**, Derivation of MAS from anomaly-score changes under older and younger age conditions; *x* denotes a voxel location in the preprocessed individual image. **e**, Whole-brain MAS distributions and example NC and AD maps. Positive and negative MAS indicate older- and younger-appearing morphology relative to chronological age. **f**, AD–NC difference in group-mean Normorph anomaly maps registered to ICBM152; *s* denotes slice index. **g**, Twelve Harvard–Oxford regions with the largest AD–NC mean anomaly-score differences and their group means. **h**, Corresponding regional AD–NC MAS differences and group means. Hatched and solid bars in **g,h** denote NC and AD. Analyses in **e–h** included 131 NC and 133 AD participants aged ≥ 55 years (one scan per participant). Box plots show medians (centre lines), interquartile ranges (boxes) and 1.5× interquartile range whiskers. Stars indicate two-sided, Holm–Bonferroni-adjusted group differences (\**P* < 0.05, \*\**P* < 0.01, \*\*\**P* < 0.001; ns, not significant; see Methods).

To assess the clinical interpretability of Normorph’s anomaly scores longitudinally, and motivated by evidence linking faster brain atrophy to more rapid memory decline [44], we examined whether steeper increases in anomaly scores accompanied faster cognitive worsening (Fig. 4c). Across longitudinal ADNI test participants (*n* = 234 per association after slope-based outlier exclusion; Methods), Normorph anomaly-score slopes correlated positively with worsening 13-item Alzheimer’s Disease Assessment Scale–Cognitive Subscale (ADAS13) scores (*ρ* = 0.16, *P* = 0.034) and showed a positive but non-significant trend with Mini-Mental State Examination (MMSE) decline (*ρ* = 0.13, *P* = 0.056). By contrast, corresponding correlations for LTM and GANomaly were close to zero for both measures (|*ρ*| ≤ 0.050). Together, these findings suggest a modest link between progressive morphological abnormalities captured by Normorph and longitudinal cognitive worsening.

#### Morphological ageing scores distinguish older- and younger-appearing anatomy

Age conditioning allowed us to assess the age-related direction of morphological deviations. We derived MAS by comparing each scan’s anomaly map at its chronological age with those obtained at ages up to five years below or above it (Fig. 4d; Methods). Positive MAS values indicate a greater reduction in anomaly score under older than under younger age conditions (older-appearing morphology), whereas negative values indicate the reverse (younger-appearing morphology).

For the AD–NC comparison, MAS and subsequent regional analyses used a shared cross-sectional ADNI test subset aged 55 years and older, comprising 131 NC (76.6 ± 5.1 years) and 133 AD (74.9 ± 7.6 years) participants (one scan per participant). Whole-brain MAS was predominantly negative in NC (mean −0.54 × 10^−2^) and shifted towards positive values in AD (mean 0.11 × 10^−2^), with a significant AD–NC group difference (*P <* 0.001; Fig. 4e). Individual maps resolved this age-related direction spatially: in the illustrated AD participant, positive MAS was concentrated around the enlarged lateral ventricles, consistent with ventricular expansion in ageing and AD [43].

#### Regional abnormalities and their age-related direction

Subtracting the group-average NC anomaly map from the AD map revealed higher deviations around the ventricles, deep grey matter and medial temporal regions (Fig. 4f). Regional quantification using HOA parcellations mapped to each participant [45, 46] showed that the 12 largest AD–NC anomaly-score differences involved the bilateral caudate, lateral ventricles, hippocampus, thalamus and accumbens, together with the right amygdala and pallidum (Fig. 4g). Eleven of these regions showed significant group differences (*P <* 0.05; full 69-region results in Supplementary Fig. 5).

Within these 12 regions, mean MAS was positive in AD and higher than in NC, with six regions—including the bilateral caudate and lateral ventricles—reaching significance (*P <* 0.05; Fig. 4h). AD–NC differences in anomaly scores correlated positively with MAS differences both across these 12 regions (*ρ* = 0.69, *P* = 0.013) and across all 69 atlas regions (*ρ* = 0.64, *P <* 0.001; Supplementary Fig. 5), linking greater AD-associated morphological deviations to stronger shifts towards older-appearing morphology. Together, these regional profiles resolve both the magnitude and age-related direction of local abnormalities beyond whole-brain summaries.

#### Morphological deviations and age-related patterns in autism spectrum disorder

We next extended normative evaluation to neurodevelopmental variation in 303 participants with ASD (16.2 ± 6.4 years) and 296 NC participants (15.7 ± 7.8 years) from the Autism Brain Imaging Data Exchange (ABIDE), after excluding two controls in age bands with no ASD participants. Across the whole brain, ASD showed a consistent elevation in anomaly scores across evaluated age bands (ASD 0.417 ± 0.058 versus NC 0.406 ± 0.060; *P <* 0.001; Fig. 5a). In contrast, whole-brain MAS did not differ significantly between groups (ASD 0.0060 ± 0.0037 versus NC 0.0053 ± 0.0034; *P* = 0.26) and showed no consistent directional shift across age bands (Fig. 5b), aligning with longitudinal evidence that maturational differences in ASD are regionally heterogeneous rather than following a uniform developmental shift [50].

**Figure 5:**
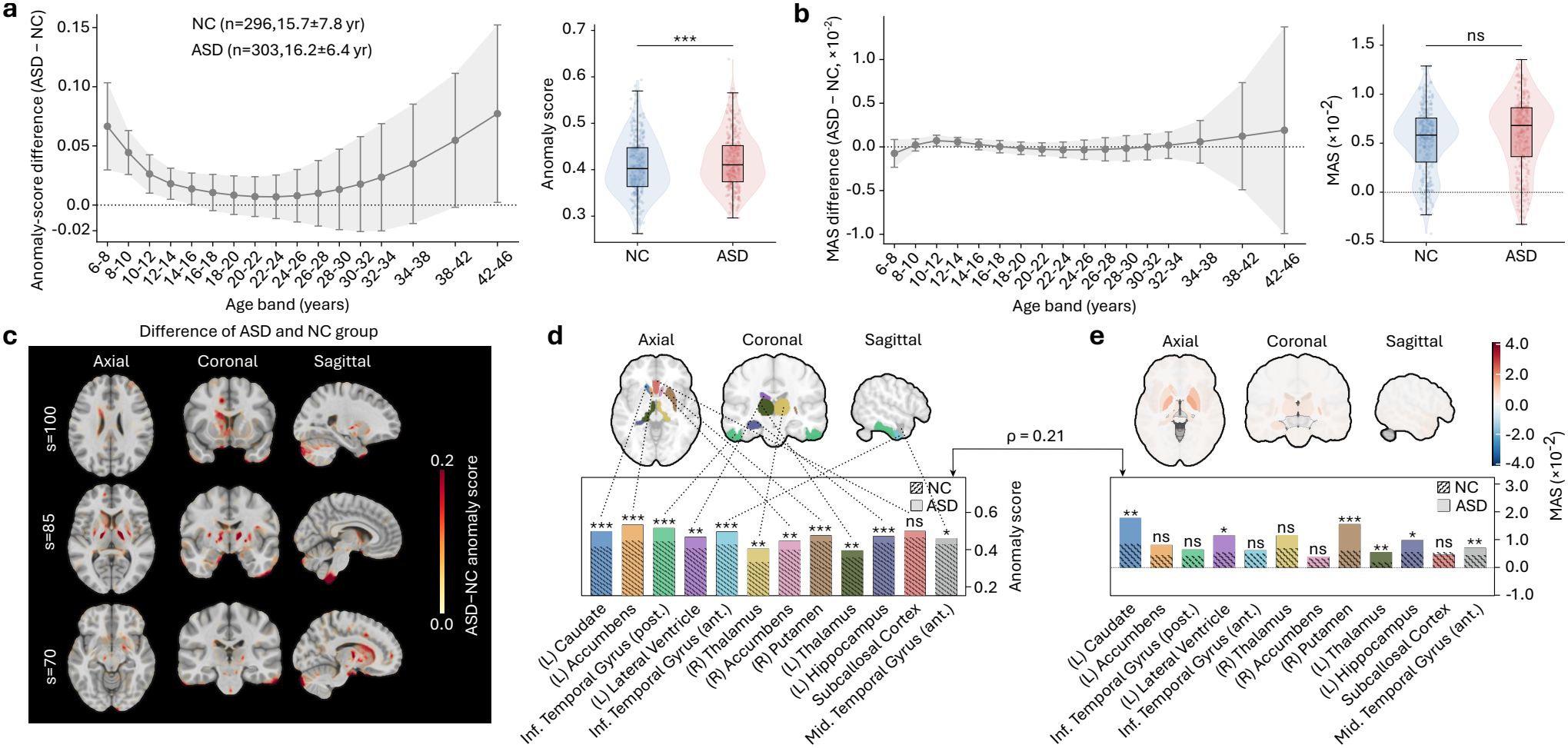
Normorph characterises morphological deviations and age-related patterns in autism spectrum disorder. **a**, ASD–NC differences in whole-brain anomaly scores across age bands (left) and overall (right). **b**, ASD–NC differences in whole-brain MAS across age bands (left) and overall (right). Curves, shading and error bars in **a,b** (left) show covariate-adjusted age-binned contrasts with point-wise 95% CIs from cubic B-spline models (Methods). **c**, ASD–NC differences in group-mean anomaly maps; *s* denotes slice index. **d**, Twelve Harvard–Oxford regions with the largest positive ASD–NC mean anomaly-score differences and their group means. **e**, Corresponding regional ASD–NC MAS differences and group means. Hatched and solid bars in **d,e** denote NC and ASD. Box plots in **a,b** (right) show medians (centre lines), interquartile ranges (boxes) and 1.5× interquartile range whiskers. Asterisks indicate two-sided, Holm–Bonferroni-adjusted group differences (\**P* < 0.05, \*\**P* < 0.01, \*\*\**P* < 0.001; ns, not significant; see Methods).

Regional analyses clarified this global contrast. Group-mean difference maps localised ASD deviations primarily to deep grey matter, temporal cortex and the cerebellum (Fig. 5c). Among the 12 regions with the largest anomaly-score differences—including striatal (left caudate, right putamen, bilateral nucleus accumbens), thalamic and inferior/middle temporal structures—11 reached significance (*P <* 0.05; Fig. 5d), consistent with prior structural reports in ASD [47–49]. Despite the absence of a whole-brain MAS difference, six of these 12 regions—including the left caudate, right putamen and left lateral ventricle—showed significantly higher MAS in ASD (all *P <* 0.05; Fig. 5e), pointing to focal shifts towards older-appearing morphology. Within these 12 regions, ASD–NC differences in anomaly scores and MAS were not significantly correlated (*ρ* = 0.21, *P* = 0.51), suggesting that larger local deviations do not uniformly coincide with stronger age-like shifts.

#### Normorph generalises to out-of-distribution glioma and stroke

We evaluated cross-dataset generalisation on glioma and stroke cohorts that contributed no scans to training or validation. Because age and sex metadata were unavailable for these external scans, anomaly maps were averaged across 18 predefined age-by-sex conditions.

In this out-of-distribution evaluation, Normorph localised focal lesions more accurately than LTM in both cohorts (Fig. 6a–d). Normorph achieved higher mean AUROC than LTM in both glioma (0.788 versus 0.547) and stroke (0.850 versus 0.686), as well as higher mean Dice (0.320 versus 0.046 for glioma; 0.123 versus 0.045 for stroke; all *P <* 0.001). Representative anomaly maps showed more concentrated responses within pathological regions for Normorph, whereas those from LTM were weaker and more diffuse.

**Figure 6:**
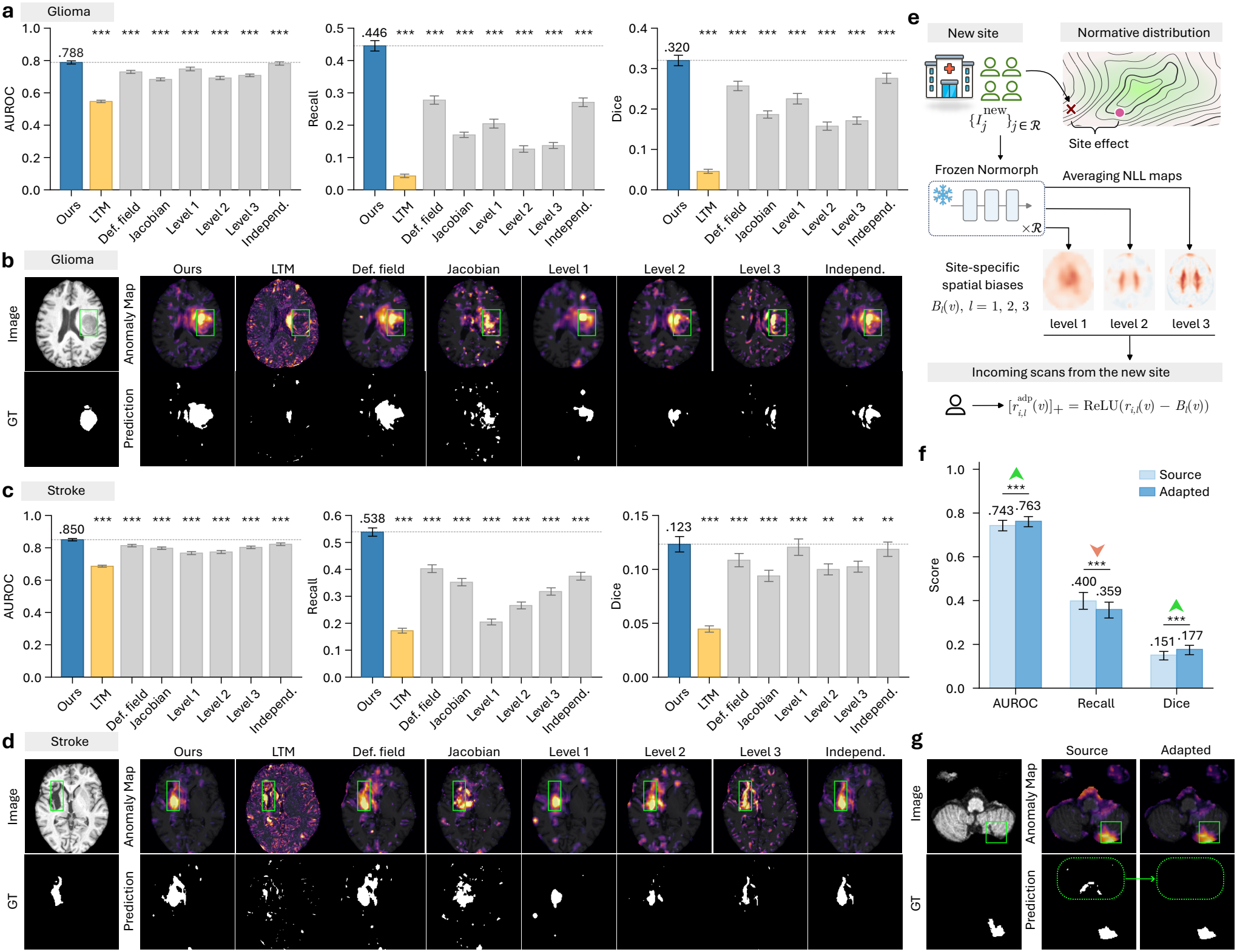
Generalisation to focal lesions, model ablations and site adaptation. **a,c**, AUROC, recall and Dice for glioma (**a**) and stroke (**c**) across Normorph, LTM and six ablations (mean with 95% CI). Ablations use displacement fields, Jacobian maps, individual feature levels or independently modelled multiscale levels; only the corresponding normalising flows were retrained. Stars indicate improvements of Normorph over each comparator (\*\**P* < 0.01, \*\*\**P* < 0.001). **b,d**, Example anomaly maps and binary predictions for glioma (**b**) and stroke (**d**), with inputs and lesion masks. **e**, Site adaptation estimates and removes level-specific spatial bias from target-site NLL maps before multiscale aggregation, with network parameters fixed. **f**, Paired performance before and after adaptation on 135 SOOP scans (mean with 95% CI), excluding the 32 adaptation scans. Stars indicate significant changes (\*\*\**P* < 0.001); arrows indicate improved or reduced performance. **g**, Example anomaly maps before and after adaptation, showing reduced extra-lesional responses.

#### Ablation analyses reveal contributions of learned representations and multiscale modelling

To test whether normative modelling of learned registration features improved lesion localisation over explicit deformation summaries, we kept the reference generator and registration network fixed and retrained the normalising flows for each ablation variant. Replacing the learned features with predicted displacement fields reduced mean AUROC from 0.788 to 0.730 for glioma and from 0.850 to 0.814 for stroke (Fig. 6a,c). Directly modelling Jacobian determinants of the displacement field, following prior voxel-wise normative modelling of local volumetric expansion and contraction [25], further reduced mean AUROC to 0.684 for glioma and 0.797 for stroke. Normative modelling of the learned registration features therefore localised focal lesions more effectively than modelling displacement fields or their Jacobian determinants.

The full three-level model also outperformed each of the three single-level variants trained on an individual feature scale. Retaining all three levels but modelling them independently without cross-scale conditioning reduced recall from 0.446 to 0.271 for glioma and from 0.538 to 0.375 for stroke, alongside lower Dice scores in both cohorts, demonstrating the benefit of cross-scale conditioning. Overall, Normorph significantly outperformed LTM and all six ablation variants across AUROC, recall and Dice in both cohorts (all *P <* 0.01; Fig. 6a,c).

### New-site adaptation of Normorph

Normative deviation estimates can be affected by systematic differences between imaging sites, which previous normative-modelling studies have addressed through site- or study-specific calibration [11, 51, 52]. Within the Normorph framework, we estimated level-specific spatial biases from standardised NLL maps of target-site reference scans and subtracted them before rectification and multiscale aggregation (Fig. 6e).

We evaluated this strategy on 167 scans from the Stroke Outcome Optimization Project (SOOP) cohort of ATLAS-R3. Because healthy controls were unavailable, the 32 scans with the smallest recorded lesion volumes served as a low-lesion-burden reference proxy, and pre- and post-adaptation performance was compared on the remaining 135 scans using the detection threshold fixed on the source validation set. After adaptation, mean AUROC and Dice increased by 2.6% and 17.3% relative to baseline, respectively, whereas recall decreased by 10.2% (all *P <* 0.001; Fig. 6f). Example anomaly maps showed reduced extra-lesional responses while preserving prominent lesion-associated signals (Fig. 6g). The decrease in recall may reflect attenuation of weaker lesion responses under the fixed source threshold.

### Model complexity and computational efficiency

The Normorph inference model comprises 3.18 million parameters across the conditional template generator, PRNet and conditional normalising flows (Supplementary Table 6). The 1.61-million-parameter PatchGAN discriminator is used only during training and is omitted at inference, while site adaptation leaves all network weights fixed and estimates spatial bias maps from target-site reference scans.

For a preprocessed 160 × 160 × 192-voxel scan, inference required 0.17 s and 2.34 GiB of peak GPU memory on an NVIDIA RTX A6000. The same inference could also be performed on an Intel Xeon Platinum 8358 CPU (using 16 threads), requiring 6.67 s and 4.69 GiB of peak system memory. On the GPU, inference without demographic information required 3.09 s per scan, while morphological ageing score estimation took 2.94 s. Estimating site-adaptation spatial biases required an average of 2.52 s per target-site reference scan when demographic metadata were available and 4.90 s when unavailable (Table 1).

**Table 1:** Inference efficiency of Normorph across tasks. Times are reported in seconds per scan. Site-adaptation times represent the average time per reference scan. Here, *c* denotes the age and sex condition; w/ and w/o indicate with and without known demographic information, respectively.

| **Device** | **Inference** |  | **MAS estimation** | **Site adaptation** |  |
|  | **w/** *c* | **w/o** *c* |  | **w/** *c* | **w/o** *c* |
|---|---|---|---|---|---|
| **GPU** | 0.17 | 3.09 | 2.94 | 2.52 | 4.90 |
| **CPU** | 6.67 | 76.69 | 50.83 | 11.27 | 171.02 |

## Discussion

A single Normorph model trained exclusively on healthy T1w MRI mapped diverse morphological abnormalities across disorders and throughout the lifespan, from focal lesions to distributed deviations in AD and ASD. Deformable registration grounds the multiscale representations in anatomical geometry, while cross-scale probability modelling assesses local morphology against healthy expectations that account for demographics and broader anatomical context. The MAS indicates where atypical anatomy appears older or younger than expected for age. Together, these maps support individual brain phenotyping and provide an interpretable basis for clinical MRI review and research on disease-related morphological heterogeneity.

Reconstruction and contrastive approaches learn features through image reproduction or discrimination [13, 15], whereas Normorph uses alignment with age- and sex-conditioned templates as an explicit geometric objective for learning multiscale morphological representations. Features retained before displacement projection preserve the matching patterns learned at each scale. Conditioning finer-scale distributions on coarser-scale representations captures their joint variation in healthy brains and places local morphology in its broader anatomical context. In the ablations, pre-projection features outperformed displacement fields and Jacobian determinants, supporting the use of learned matching patterns for anomaly detection (Fig. 6a,c). The best-performing level varied with anomaly type and size, and fusion improved localisation on average, indicating complementary sensitivity across scales (Fig. 3g–i). Gains over independently modelled levels further supported cross-scale conditioning. Normorph ranked second in AUROC for synthetic textured-noise anomalies, indicating that its registration-derived features also respond to texture changes. In the glioma example, responses extended outside the annotated tumour into tissue that appeared displaced or compressed (Fig. 6b), suggesting that some detections counted as false positives may reflect tumour-associated mass effects.

Beyond focal lesions, the same Normorph model mapped neurodevelopmental deviations in ASD (7–45 years, Fig. 5) and neurodegenerative changes in AD (55–98 years, Fig. 4). These often subtle, spatially heterogeneous abnormalities overlap with normal variation and lack clear individual-level ground truth for localisation. They remain underexplored in zero-shot anomaly detection. We compared whole-brain and regional scores between groups and related regional patterns to prior anatomical findings. In AD, abnormalities around the ventricles, deep grey matter and medial temporal structures, including the hippocampus, were consistent with known neurodegenerative patterns [43]. The caudate showed the largest AD–NC anomaly-score difference, in line with previous reports of caudate atrophy and shape alterations [53]. In ASD, subcortical, temporal and cerebellar abnormalities broadly overlapped findings from structural MRI and normative modelling studies [48, 49], including previously reported subcortical shape alterations [47]. Normorph captures such local geometry directly from greyscale T1w MRI using registration-derived representations, without requiring surface reconstruction.

Both AD and ASD showed higher whole-brain anomaly scores than their respective controls. In AD, higher whole-brain MAS also indicated a shift towards older-appearing morphology. In ASD, whole-brain MAS did not differ significantly between the ASD and control groups, although six of the 12 selected regions showed a shift towards older-appearing morphology. This less uniform pattern is compatible with longitudinal evidence that maturational differences in ASD vary across brain regions [50]. Overall, MAS profiles could help distinguish patients with similar anomaly scores but different patterns of morphological ageing.

Normorph can be adapted to a new imaging site using local reference scans without retraining. At SOOP, where healthy controls were unavailable, we estimated the spatial bias from stroke scans with the lowest lesion burden. Applying this correction improved AUROC and Dice on the held-out scans, although recall fell at the original detection threshold (Fig. 6f,g). Residual lesion signal may have contributed to the bias estimate, making expert-reviewed healthy scans preferable as references when available. On an NVIDIA RTX A6000 GPU, Normorph generated a voxel-wise anomaly map from a preprocessed scan in 0.17 s with known age and sex (Table 1). This makes it practical to map deviations from healthy brain morphology across large research cohorts and to inspect their location alongside an individual’s T1w scan during clinical review.

Several limitations should be acknowledged. First, age and sex capture only part of healthy anatomical variation, which is also shaped by socioeconomic and environmental factors [54]; incorporating richer covariates and broader demographic cohorts could further refine individualised baselines. Second, MAS is derived from cross-sectional age conditioning rather than longitudinal ageing rates; longitudinal imaging is needed to determine whether regional MAS patterns predict subsequent anatomical change or clinical outcomes, given differences between cross-sectionally inferred and observed longitudinal brain trajectories [55]. Third, relying solely on T1w MRI limits sensitivity to pathologies lacking overt geometric distortion (such as hyperacute ischaemia); extending Normorph to multiparametric MRI remains an important next step.

## Methods

### Datasets

We assembled T1w MRI from 19 datasets for model development and evaluation, spanning substantial variation in acquisition settings, demographics and clinical status. The development set comprised 4,200 normal-control scans spanning 5.9–95 years, drawn from the ten cohorts of OpenBHB [56], as well as ADNI [57]^1^, OASIS-1 [58], OASIS-2 [59], AIBL [60], the HLN and MMRR cohorts of Mindboggle101 [61] and NKI-RS [62]. Of these, 3,639 were used for training and 561 (13.4%) for model selection, NLL calibration and anomaly-threshold estimation. Training, validation and test partitions contained mutually exclusive participants; repeated scans from a participant were confined to a single partition.

Evaluation on held-out scans included both clinical abnormalities and controlled synthetic perturbations. The clinical test set comprised 4,324 scans from NC (*n* = 2, 170, aged 6–97 years), ASD (*n* = 303, aged 7–45 years), MCI (*n* = 1, 306, aged 55–92 years) and AD (*n* = 545, aged 55–98 years) groups. ASD scans were obtained directly from ABIDE I [63], with recorded diagnoses of autism, Asperger’s syndrome, pervasive developmental disorder not otherwise specified, or a combined label for the latter two. For dataset-level reporting, these ASD scans were grouped with the ABIDE I subcohort of OpenBHB. A further benchmark comprised 2,000 synthetic test images generated from control scans using signal voids, textured noise, CutPaste or local deformation, each paired with a ground-truth abnormality mask. External evaluation assessed generalisation to focal brain lesions using 537 glioma scans from BraTS2021 [64] and 1,434 stroke scans from ATLAS-R3 [65], with supplied lesion segmentations. Both datasets were unseen during training and lacked age and sex metadata. A separate site-adaptation experiment used the SOOP subset of ATLAS-R3, with 32 scans for adaptation and 135 for evaluation. Cross-dataset intensity variation and demographic distributions are shown in Supplementary Fig. 2 and Supplementary Tables 1–3, respectively.

### Image preprocessing

T1w images underwent N4 bias-field correction [66] and brain extraction using ANTsPyNet, followed by affine registration to the ICBM152 template [67] using ANTsPy [68]. Affinely registered images were resampled to a 160 × 192 × 224-voxel grid (1 mm isotropic). For all scans, foreground intensities were clipped to the 1st–99th percentiles and rescaled to [0, 1]. Images were then centrally cropped or zero-padded to 160 × 160 × 192 voxels. The same spatial transformations were applied to lesion masks using nearest-neighbour interpolation.

Additional processing provided tissue segmentations and anatomical parcellations for reference-template evaluation and regional analysis, respectively. Grey matter, white matter and cerebrospinal fluid were segmented using FSL FAST [69] to calculate tissue Dice in the anatomical-reference comparison. Harvard–Oxford cortical and subcortical probabilistic atlases [45, 46] were propagated to preprocessed individual-image space using FireANTs deformable registration [39] to calculate probability-weighted regional anomaly scores and MAS. Preprocessing and tissue-segmentation commands are provided in Supplementary Sections 1.2 and 1.3.

### Normorph formulation

Normorph models healthy variation in registration-derived morphological representations to assess individual anatomy relative to age- and sex-specific expectations (Fig. 1a). For scan *i*, we construct the reference *T_i_* using an intensity residual predicted by *G_ψ_* from the demographic condition **c***_i_*. The registration network *P_ω_* aligns *T_i_* to the preprocessed individual image *I_i_* and extracts morphological feature maps *F_i_*_,*l*_ at three spatial levels (*l* = 1, 2, 3). Conditional normalising flows *f_θl_* model the joint distribution of these representations in healthy controls. Normorph combines likelihood-based scores across the three levels to produce a continuous anomaly map *A_i_* on the preprocessed image grid Ω.

Training separates registration-based representation learning from estimation of the resulting feature distributions (Fig. 7a). In stage 1, the reference generator and registration network are jointly optimised on healthy control scans using *L*_morph_. In stage 2, both networks are frozen, and the conditional normalising flows are fitted to the features extracted from the control scans by minimising the level-balanced NLL objective *L*_norm_. Network architectures and implementation details are provided in Fig. 7b–d, Supplementary Section 3.1 and Supplementary Table 6.

**Figure 7:**
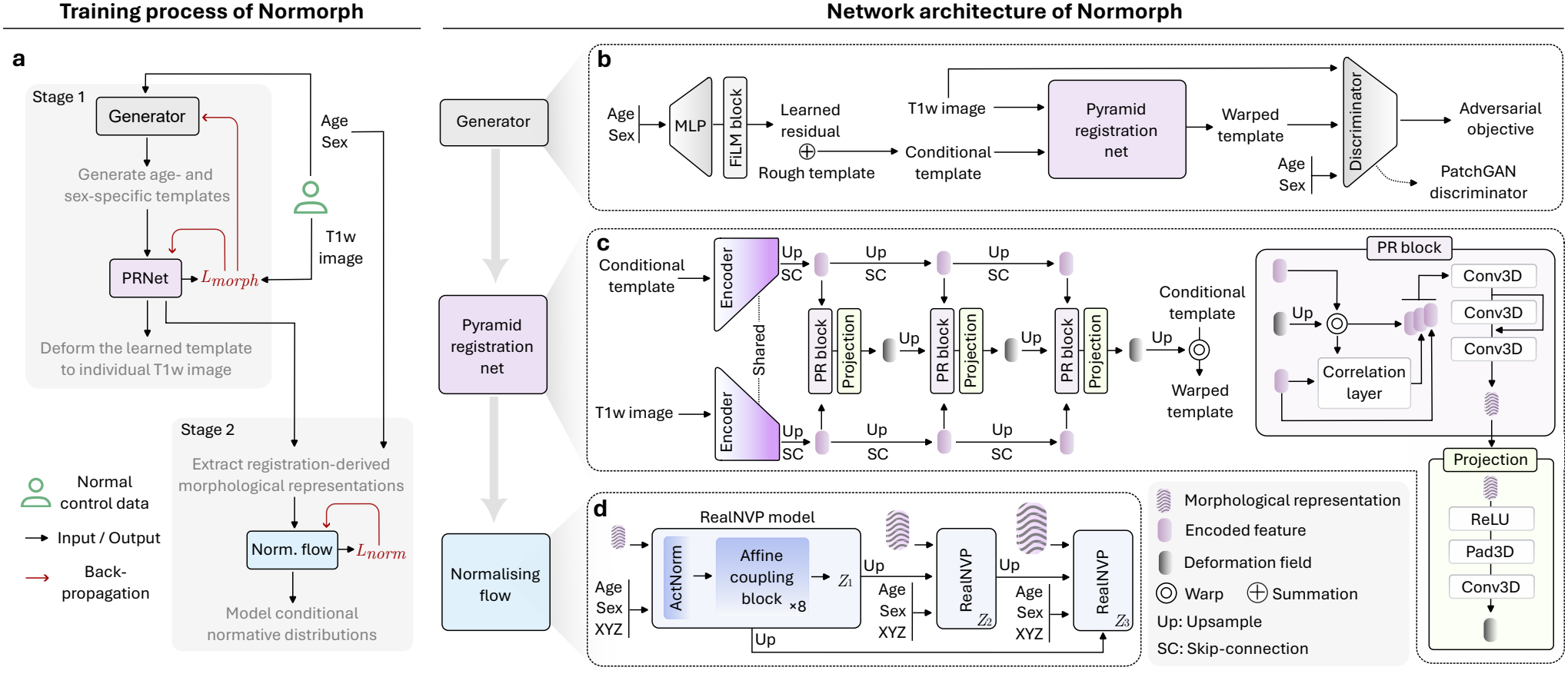
Two-stage training and network architecture of Normorph. **a**, Two-stage training on control scans. Stage 1 jointly optimises the reference generator and PRNet under *L*_morph_; stage 2 freezes both networks and trains conditional normalising flows under *L*_norm_. **b**, Age and sex are embedded by a multilayer perceptron to condition FiLM blocks in the reference generator. A learned residual is added to a rough template. The generator and PRNet are trained jointly with a conditional PatchGAN discriminator. **c**, A shared encoder and three pyramid registration blocks progressively estimate displacement fields. Morphological representations are extracted before ReLU and convolutional projection to displacement fields. **d**, Each conditional RealNVP flow contains ActNorm and eight affine coupling blocks. Age, sex and spatial coordinates condition all levels; upsampled Level 1 latents condition Levels 2–3, with Level 2 additionally conditioning Level 3.

### Age- and sex-conditioned healthy template generation

The reference generator represents expected healthy anatomy as a function of age and sex. Conditioning on demographics alone gives scans with the same age and sex a common population-derived reference. For scan *i*, the demographic condition is **c***_i_* = [*a_i_*/100, *s_i_*_,male_, *s_i_*_,female_], where *a_i_* is chronological age in years and *s_i_*_,male_ and *s_i_*_,female_ are one-hot sex indicators. Within the foreground of the rough template, we construct the conditional template by adding a bounded intensity residual,

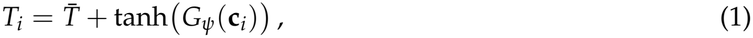

where *T̅* is the mean of 100 randomly selected training scans and *ψ* denotes the generator parameters. The rough template provides a common anatomical starting point, and the residual adjusts it to the specified age and sex. The generator maps **c***_i_* to an embedding that modulates its feature maps through feature-wise linear modulation (FiLM) [70]. FiLM scales and shifts feature channels according to age and sex, allowing a shared generator to produce sex-specific templates at continuous ages, including ages not observed during training.

### Registration-derived morphological representation learning

To describe individual anatomy relative to its demographic reference, we register the moving template *T_i_* to the fixed image *I_i_* using a three-level pyramid registration network PRNet *P_ω_*, adapted from Dual-PRNet [34]. A shared-weight feature pyramid encodes both images. At each finer level, the preceding displacement field is upsampled and used to warp the template features. This brings corresponding structures closer before finer-scale matching. A local correlation layer encodes feature correspondence, and a residual convolutional block combines the correlations with the image features. A projection head then predicts a displacement update, which is added to the preceding field after that field has been resampled and rescaled to the finer grid.

At each level *l ∈ {*1, 2, 3*}*, we extract the eight-channel feature map *F_i_*_,*l*_ before the final rectified linear unit (ReLU) and subsequent three-channel displacement projection (Fig. 1a, middle inset). Extracting the features at this point preserves both positive and negative matching responses. These features describe local shape and spatial relationships to the conditional template in individual-image space and serve as the morphological representations for normative modelling. We denote the spatial grid at level *l* by Ω*_l_* and the feature vector at location *v ∈* Ω*_l_* by *F_i_*_,*l*_(*v*) ∈ R^8^.

The finest pyramid level yields a displacement field in half-resolution voxel units. We trilinearly upsample this field to the individual-image grid Ω and double each component to obtain the backward displacement field *u_i_* in full-resolution voxel units. For each voxel *x ∈* Ω, the registered reference intensity *T̃_i_*(*x*) = *T_i_*(*x* + *u_i_*(*x*)) is evaluated by trilinear interpolation.

Joint reference and registration learning balances image similarity with reference centrality, deformation regularity and an adversarial image objective,

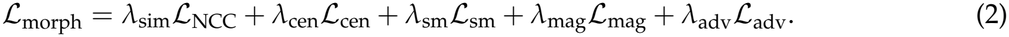

The similarity loss *L*_NCC_ is the negative local squared normalised cross-correlation (NCC) between the full-resolution images *T̃_i_* and *I_i_* in 9 × 9 × 9-voxel windows. The centrality loss *L*_cen_ penalises the squared age- and sex-conditioned mean displacement. This anchors the template near the geometric centre of the corresponding healthy population, providing an anatomical reference for age- and sex-specific expectations. The mean is estimated from age-weighted fields in a running history of up to 100 registrations per sex, with weights corrected for the training age distribution [33]. The smoothness loss *L*_sm_ and magnitude loss *L*_mag_ penalise mean squared spatial finite differences and squared amplitudes of the displacement field, respectively. Together, they favour spatially coherent deformations that help preserve anatomical topology while discouraging excessive displacement, providing geometric regularisation for learning morphological representations through anatomical alignment. The centrality, smoothness and magnitude losses are computed from the half-resolution displacement fields at the finest pyramid level. The adversarial loss *L*_adv_ uses a least-squares objective with an age- and sex-conditioned projection PatchGAN discriminator to distinguish observed images from warped references [32]. We used *λ*_sim_ = *λ*_cen_ = *λ*_sm_ = 1, *λ*_mag_ = 0.01 and *λ*_adv_ = 0.1. The discriminator also used an R1 gradient penalty 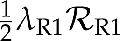, where *λ*_R1_ = 2 × 10^−3^ and *R*_R1_ is the mean squared norm of the discriminator gradient with respect to real input images.

### Conditional generative modelling of normative distributions

We modelled the healthy distributions of registration-derived morphological representations using three conditional RealNVP flows [36], with the reference generator and PRNet fixed. Each flow invertibly maps morphological features to latent variables for tractable density estimation. Multiscale feature hierarchies capture complementary information across resolutions [71], motivating cross-scale flow modelling [72]. In Normorph, age, sex and spatial coordinates condition all flows, while coarser-scale latents additionally condition finer-scale distributions, allowing local morphology to be evaluated within broader anatomical context.

At level *l*, the invertible transformation *Z_i_*_,*l*_ = *f_θl_* (*F_i_*_,*l*_; *H_i_*_,*l*_) maps the morphological feature tensor to a latent tensor of the same dimensions. Here, *θ_l_* denotes the flow parameters and *H_i_*_,*l*_ is the conditioning tensor,

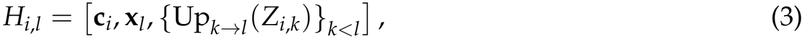

where **c***_i_* contains age and sex and is broadcast across the spatial grid, **x***_l_* contains spatial coordinates scaled to [−1, 1], and Up*_k→l_* denotes trilinear resampling from level *k* to level *l*. Brackets denote channel concatenation. Level 1 uses demographic and spatial conditioning alone, and levels 2 and 3 also receive the resampled latent maps from all preceding levels.

Each flow comprises a channel-wise affine normalisation layer (ActNorm) [73] followed by eight conditional affine coupling blocks. Each block retains one channel and affinely transforms the remaining seven. Its conditioning network predicts the scale and translation from the retained channel concatenated with *H_i_*_,*l*_. Spatial convolutions incorporate neighbouring features, and channel permutations allow successive blocks to transform different channel combinations. Implementation details are provided in Supplementary Section 3.1.

We assign a factorised standard Gaussian base density to the latent variables. The learned invertible transformation induces a conditional distribution over the original morphological features. By the change-of-variables formula, the channel-normalised NLL contribution at location *v* is

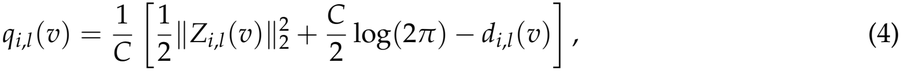

where *C* = 8 is the number of feature channels and *d_i_*_,*l*_(*v*) is the local contribution to the log absolute Jacobian determinant of the flow, with *H_i_*_,*l*_ held fixed. Summing *d_i_*_,*l*_(*v*) over locations gives log | det(*∂Z_i_*_,*l*_/*∂F_i_*_,*l*_)|. The NLL for the complete feature tensor is − log *p_θl_* (*F_i_*_,*l*_ *| H_i_*_,*l*_) = *C* ∑*_v∈_*_Ω_*_l_ q_i_*_,*l*_(*v*). The local contributions *q_i_*_,*l*_(*v*) provide spatially resolved scores for anomaly detection. We jointly optimised the three flows using the level-balanced NLL objective

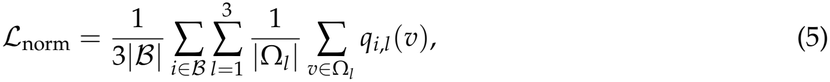

where *B* is the set of scan indices in a training minibatch. Averaging within each level before averaging across levels gives the three scales equal weight, irrespective of their grid sizes.

### Individual anomaly maps

To make NLL scores comparable across spatial locations and representation levels, we estimated a mean *µ_l_*(*v*) and standard deviation *σ_l_*(*v*) at each level *l* and location *v* from healthy control validation scans. Each validation scan was evaluated using its own age and sex, and the resulting statistics were held fixed during testing. We standardised each local score as *r_i_*_,*l*_(*v*) = [*q_i_*_,*l*_(*v*) − *µ_l_*(*v*)]/ max*{σ_l_*(*v*), *ɛ}*, with *ɛ* = 10^−3^ to stabilise division. We clipped negative scores to zero to prevent NLL values below the location-specific control mean from cancelling positive deviations at other levels. To integrate deviations across spatial scales, we upsampled the rectified maps to image resolution and averaged them across the three levels:

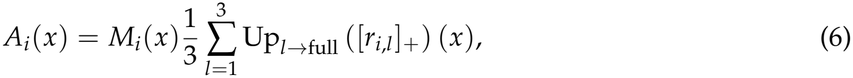

where [*·*]_+_ denotes rectification by ReLU and Up*_l→_*_full_ denotes trilinear resampling. We constructed the foreground mask *M_i_* by thresholding the individual image *I_i_* and the conditional template *T_i_* at an intensity of 0.01 and taking the union of the two masks. This union retains regions where *T_i_* indicates expected tissue and signal loss excludes those regions from the mask derived from *I_i_*. The resulting anomaly scores are non-negative and have no fixed upper bound. Their scale differs from that of a zero-centred z-score [16] or a centile scaled to [0, 1] [11]. Higher scores indicate larger positive standardised NLL deviations and thus less typical morphology under the learned healthy model.

For BraTS2021 and ATLAS-R3 scans without age and sex metadata, we evaluated each scan under 18 demographic conditions, covering both sexes and ages from 6 to 86 years in 10-year increments. We computed an anomaly map using Eq. 6 for each condition and averaged the 18 maps (Supplementary Section 2.7 and Supplementary Fig. 7).

### Morphological ageing score

The MAS characterises the age-related direction of local deviations by assessing whether the same anatomy becomes less unusual under younger or older normative conditions. For each scan, the image and sex were fixed while age was varied jointly in the reference generator and normalising flows. As illustrated in Fig. 4d, we evaluated ages from *a_i_ −* 5 to *a_i_* + 5 years at 1-year intervals. At each voxel, anomaly scores were averaged separately over the five younger and five older conditions. Each mean was subtracted from the score at chronological age, and negative differences were set to zero so that only reductions in anomaly score relative to chronological age contributed to the MAS. The voxel-wise MAS was the reduction under older conditions minus that under younger conditions. Positive and negative values indicate greater compatibility with older and younger normative conditions, respectively. Further details and examples are provided in Supplementary Section 2.5 and Supplementary Fig. 3.

### New-site adaptation

New-site adaptation adjusts for shared spatial bias in target-site NLL maps without updating the trained networks. When age and sex were unavailable, we first averaged the standardised NLL maps of each target-site reference scan across the 18 demographic conditions, separately at each level. At each level *l*, we applied mask-normalised Gaussian smoothing to the maps and averaged them across reference scans. The bias map *B_l_* was defined as this mean multiplied by a shrinkage factor *α ∈* [0, 1], which controls the fraction of the estimated spatial bias removed during correction. For each test condition, we used the same bias map *B_l_* to compute the corrected standardised score 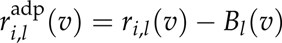. We then replaced [*r_i,l_*]_+_ with 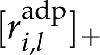 in Eq. 6. Bias correction was applied before rectification and multiscale aggregation (Fig. 6e). When age and sex metadata were unavailable, the resulting anomaly maps were averaged across the evaluated demographic conditions.

### Training and implementation

Networks were implemented using PyTorch and optimised with Adam [74]. Learning rates were 2 × 10^−4^ for the reference and registration models and 10^−4^ for the normalising flows, with weight decay 10^−5^ throughout. To reduce age-distribution imbalance, both training stages used inverse-frequency sampling across 5-year age bins. Scans were sampled with replacement, with weights inversely proportional to the number of training scans in each bin. Final models were selected based on validation performance, using mean validation NLL for the flows. Training required approximately 27 h for the conditional reference generator and PRNet and 8 h for the conditional normalising flows on one NVIDIA RTX A6000 GPU. Further details are provided in Supplementary Section 3.2 and Supplementary Fig. 9.

### Synthetic anomaly generation

We generated 2,000 synthetic images from control scans in the test set, with one abnormality per image. The benchmark comprised 509 local deformations, 487 signal voids, 494 textured-noise perturbations and 510 CutPaste abnormalities. Irregular masks were generated at randomly sampled brain locations, with radii sampled from 12, 20, 28, 36 and 44 voxels. Local deformation introduced smooth displacements of up to 16 voxels; signal voids set interior intensities to zero with a smooth transition at the mask boundary; textured noise filled the mask with multiscale, spatially correlated texture shifted towards brighter or darker intensities and smoothly blended with the original image; and CutPaste transferred a distant region from the same image to the target location [75]. Further details are provided in Supplementary Section 1.5.

### Comparison methods and evaluation metrics

Using the validation set, we compared the age- and sex-conditioned template with global and mismatched conditional templates derived from the development cohort, as well as ICBM152. Following previous template-generation studies [30, 32], we nonlinearly registered templates from all four settings to individual scans using the same FireANTs protocol [39]. We measured structural similarity (SSIM), tissue Dice, deformation magnitude (‖Def‖) and age-bin mean deformation magnitude (‖Mov. Def‖). SSIM compared each warped template with the individual image, whereas pairwise tissue Dice measured overlap between tissue segmentations from scans registered to the same template. ‖Def‖ and ‖Mov. Def‖ quantified individual displacement and mean displacement within each age bin, respectively. We separately compared PRNet and FireANTs using the same matched conditional references. For both comparisons, local folding was quantified as the proportion of voxels with a negative Jacobian determinant of the spatial transformation. Registration settings and metric definitions are provided in Supplementary Section 2.1 and Supplementary Table 4, respectively.

We evaluated unsupervised anomaly detection against seven normative representation modelling methods, including reconstruction-based methods (MorphAEus, LTM, AutoDDPM, GANomaly and PostCVAE) and distribution-based methods (CRADL and PriorCVAE). The methods used the same training and validation partitions, with architectures and input dimensions adapted to 3D MRI where required. We also compared the Level 1, Level 2 and Level 3 anomaly maps with their fused output from the full model. Ablations fitted normalising flows to displacement fields, Jacobian determinant maps or individual feature levels; an additional variant modelled all three levels without cross-scale conditioning. The reference generator and PRNet remained fixed across these ablations. Within the foreground mask *M_i_*, voxel-level AUROC was calculated from continuous anomaly scores, and recall and Dice from binary predictions. Each method’s threshold was estimated as the 98th percentile of pooled foreground anomaly scores sampled from its validation scans and fixed before testing. Foreground voxels with scores at or above this threshold were labelled abnormal. Metrics were calculated per scan and reported as means with 95% CIs. Further details are provided in Supplementary Sections 2.3, 2.4 and 2.9 and Supplementary Table 5.

### Longitudinal cognitive associations

Longitudinal cognitive analysis used 246 ADNI test participants with repeated MRI scans and matched MMSE and ADAS13 assessments. For each participant, linear regression against time since the first available visit, expressed in years, estimated annual rates of change in whole-brain anomaly scores and both cognitive measures. MMSE slopes were sign-reversed so that positive values indicated worsening, and anomaly-score slopes were divided by their within-method standard deviation. To limit the influence of extreme slope estimates, participants with either slope outside the 1st–99th percentile range were excluded, leaving 234 participants per association. Associations between cognitive and anomaly-score slopes were assessed using two-sided Spearman correlations, with Holm–Bonferroni correction across the two cognitive measures within each method.

### Regional anomaly and morphological ageing analyses

The following analyses were performed separately for AD–NC and ASD–NC comparisons. To characterise continuous voxel-wise patterns of group-level abnormality, individual images were registered to the ICBM152 template using FireANTs [39], and the resulting transformations were applied to their anomaly maps. Group-mean difference maps were calculated as the clinical-group mean minus the NC mean. Regional analyses instead quantified anomaly scores and MAS in individual-image space before group comparison. The HOA [45, 46] comprised 48 cortical and 21 subcortical probability maps. These maps were first mapped to ICBM152 space and then registered separately to each preprocessed individual image using FireANTs. For each participant, regional anomaly scores and MAS were calculated as probability-weighted means within each region. Group differences were then calculated from the group means of these individual regional scores. For each comparison, the 12 regions with the largest positive differences in anomaly scores were selected for joint presentation of anomaly scores and MAS. Regional MAS differences were visualised on the ICBM152 template. Spearman’s rank correlation was used to assess the association between regional differences in anomaly scores and MAS across the 12 selected regions in each comparison. Regional anomaly scores and MAS across all 69 regions are reported in Supplementary Section 2.6.

### Evaluation of new-site adaptation

Because no healthy control scans were available at SOOP, we used the 32 stroke scans with the lowest lesion volumes solely to estimate the spatial bias maps (shrinkage factor *α* = 0.5). We compared lesion localisation performance before and after adaptation on the remaining 135 scans. Both evaluations used the same standardisation statistics and detection threshold estimated from healthy controls in the source validation set.

### Statistical analysis

All statistical tests were two-sided. Template and registration evaluations, and localisation performance across baseline, ablation, anomaly-map fusion and site-adaptation experiments, were compared using paired Wilcoxon signed-rank tests, with Holm–Bonferroni correction per metric within each experiment. Uncertainty of mean performance estimates was quantified with 95% percentile bootstrap confidence intervals (10,000 resamples).

We adjusted diagnostic-group comparisons of anomaly scores and MAS for age (using cubic B-splines with four degrees of freedom) and sex to account for demographic effects. AD-spectrum whole-brain anomaly-score analyses also adjusted for dataset, whereas AD–NC whole-brain MAS and regional analyses used ADNI alone, and ASD–NC whole-brain and regional analyses adjusted for ABIDE release. AD-spectrum whole-brain anomaly-score comparisons used method-specific linear mixed-effects models with participant random intercepts for repeated scans, with pairwise contrasts assessed by Wald tests; other group comparisons used ordinary least squares (OLS) regression with HC3 robust standard errors. Holm–Bonferroni correction was applied within each method for AD-spectrum anomaly-score contrasts, across the two ASD whole-brain outcomes, and across all 69 regions per measure and group comparison.

Spearman’s rank correlation assessed associations between longitudinal changes in whole-brain anomaly scores and cognitive measures (Holm–Bonferroni-adjusted across the two cognitive measures per method), and between regional differences in anomaly scores and MAS across the 12 selected regions, separately for AD–NC and ASD–NC. Significance was set at *P <* 0.05 (multiplicity-adjusted where applicable); further details are provided in the Supplementary Information.

## Data availability

The third-party datasets analysed in this study are available from their original providers, subject to the applicable access conditions. All datasets were used in accordance with the citation and acknowledgement requirements specified by their respective providers.

The publicly released OpenBHB data are available at https://baobablab.github.io/bhb. The Mindboggle-101 data are available through the Open Science Framework at https://osf.io/nhtur. The NKI-RS neuroimaging data are openly available through Amazon Web Services, with access instructions provided at https://rocklandsample.org/accessing-the-neuroimaging-data-releases. The BraTS2021 data used in this study are openly available at https://www.med.upenn.edu/cbica/brats2021. ADNI data are available to approved researchers through the LONI Image and Data Archive at https://adni.loni.usc.edu/data-samples/adni-data, following application approval and compliance with the ADNI Data Use Agreement. The ABIDE I data used for the ASD analyses are available to approved researchers through the LONI Image and Data Archive at https://ida.loni.usc.edu/home/projectPage.jsp?project=ABIDE. OASIS-1 and OASIS-2 data are available through the OASIS access portal at https://sites.wustl.edu/oasisbrains, subject to submission of a data access request and acceptance of the OASIS Data Use Agreement. AIBL data are available to approved researchers following submission and approval of a data access request to the AIBL Management Committee at https://aibl.org.au. The ATLAS R3.0 dataset is available at https://fcon_1000.projects.nitrc.org/indi/retro/atlas.html, following acceptance of the Terms of Use administered by the University of Southern California (USC) and approval of a data access request.

## Code availability

The source code for Normorph will be made publicly available upon publication.

## Acknowledgements

This study was funded by National Natural Science Foundation of China [Nos. 81622025 and 62501061].

We thank the participants and investigators of the neuroimaging cohorts used in this study for making their data available. Data collection and sharing for the Alzheimer’s Disease Neuroimaging Initiative (ADNI) is funded by the National Institute on Aging (National Institutes of Health Grant U19AG024904). The grantee organization is the Northern California Institute for Research and Education. In the past, ADNI has also received funding from the National Institute of Biomedical Imaging and Bioengineering, the Canadian Institutes of Health Research, and private sector contributions through the Foundation for the National Institutes of Health (FNIH) including generous contributions from the following: AbbVie, Alzheimer’s Association; Alzheimer’s Drug Discovery Foundation; Araclon Biotech; BioClinica, Inc.; Biogen; BristolMyers Squibb Company; CereSpir, Inc.; Cogstate; Eisai Inc.; Elan Pharmaceuticals, Inc.; Eli Lilly and Company; EuroImmun; F. Hoffmann-La Roche Ltd and its affiliated company Genentech, Inc.; Fujirebio; GE Healthcare; IXICO Ltd.; Janssen Alzheimer Immunotherapy Research & Development, LLC.; Johnson & Johnson Pharmaceutical Research & Development LLC.; Lumosity; Lundbeck; Merck & Co., Inc.; Meso Scale Diagnostics, LLC.; NeuroRx Research; Neurotrack Technologies; Novartis Pharmaceuticals Corporation; Pfizer Inc.; Piramal Imaging; Servier; Takeda Pharmaceutical Company; and Transition Therapeutics.

## Author contributions

J.Z. conceived and designed the study with Shuyu Li, developed and implemented Normorph, conducted the experiments and statistical analyses, and wrote the first draft of the manuscript. Shuyu Li contributed to the conception and design of the study, supervised the research, and revised the manuscript for scientific content and clarity. T.C. contributed to the experimental design, helped interpret the results, and revised the manuscript. F.L. curated and preprocessed the MRI data and conducted the experiments and statistical analyses with J.Z. J.H. formalized the mathematical description of the method and revised the manuscript. J.Z. and F.L. performed quality control of the preprocessed MRI data. Z.Y., Shaoxian Li, Y.Z., and J.J. revised the manuscript. All authors approved the final manuscript.

## Footnotes

1 ADNI was launched in 2003 as a public–private partnership led by Michael W. Weiner to assess whether longitudinal imaging, biomarkers and clinical assessments could track progression in mild cognitive impairment and early Alzheimer’s disease. All ADNI data used in this study were downloaded from the ADNI database on 11 May 2026.

## References

[1] Flavia Nelson, Aziz Poonawalla, Sushmita Datta, Jerry Wolinsky, and Ponnada Narayana. Is 3d mprage better than the combination dir/psir for cortical lesion detection at 3 t mri? Multiple sclerosis and related disorders, 3(2):253–257, 2014.

[2] Lorna Harper, Giorgio G Fumagalli, Frederik Barkhof, Philip Scheltens, John T O’Brien, Femke Bouwman, Emma J Burton, Jonathan D Rohrer, Nick C Fox, Gerard R Ridgway, et al. Mri visual rating scales in the diagnosis of dementia: evaluation in 184 post-mortem confirmed cases. Brain, 139(4):1211–1225, 2016.

[3] Shangran Qiu, Matthew I Miller, Prajakta S Joshi, Joyce C Lee, Chonghua Xue, Yunruo Ni, Yuwei Wang, Ileana De Anda-Duran, Phillip H Hwang, Justin A Cramer, et al. Multimodal deep learning for alzheimer’s disease dementia assessment. Nature communications, 13(1):3404, 2022.

[4] Esten H Leonardsen, Karin Persson, Edvard Grødem, Nicola Dinsdale, Till Schellhorn, James M Roe, Didac Vidal-Piñeiro, Øystein Sørensen, Tobias Kaufmann, Eric Westman, et al. Constructing personalized characterizations of structural brain aberrations in patients with dementia using explainable artificial intelligence. NPJ digital medicine, 7(1):110, 2024.

[5] Sarthak Pati, Ujjwal Baid, Brandon Edwards, Micah Sheller, Shih-Han Wang, G Anthony Reina, Patrick Foley, Alexey Gruzdev, Deepthi Karkada, Christos Davatzikos, et al. Federated learning enables big data for rare cancer boundary detection. Nature communications, 13(1):7346, 2022.

[6] Ezequiel De La Rosa, Mauricio Reyes, Sook-Lei Liew, Alexandre Hutton, Roland Wiest, Johannes Kaesmacher, Uta Hanning, Arsany Hakim, Richard Zubal, Waldo Valenzuela, et al. Deepisles: a clinically validated ischemic stroke segmentation model from the isles’22 challenge. Nature communications, 16(1):7357, 2025.

[7] Charlotte Maschke, Peter N Hadar, Yicheng Zhang, Jian Li, Gauri Ganjoo, Andrew Hoopes, Alessandro Guazzo, Aditya Gupta, Manohar Ghanta, Bruce Nearing, et al. The brain imaging and neurophysiology dataset of large-scale multimodal neural data. Scientific Data, 2026.

[8] Shih-Shuan Fang and Shenghan Chen. Artificial intelligence in rare neurological diseases: a scoping review of the evidence landscape and framework for foundation model integration. The Egyptian Journal of Neurology, Psychiatry and Neurosurgery, 62(1):147, 2026.

[9] Yu Cai, Weiwen Zhang, Hao Chen, and Kwang-Ting Cheng. Medianomaly: A comparative study of anomaly detection in medical images. Medical Image Analysis, 102:103500, 2025.

[10] Andre F Marquand, Iead Rezek, Jan Buitelaar, and Christian F Beckmann. Understanding heterogeneity in clinical cohorts using normative models: beyond case-control studies. Biological psychiatry, 80(7):552–561, 2016.

[11] Richard AI Bethlehem, Jakob Seidlitz, Simon R White, Jacob W Vogel, Kevin M Anderson, Chris Adamson, Sophie Adler, George S Alexopoulos, Evdokia Anagnostou, Ariosky Areces-Gonzalez, et al. Brain charts for the human lifespan. Nature, 604(7906):525–533, 2022.

[12] Ruiyang Ge, Yuetong Yu, Yi Xuan Qi, Yu-nan Fan, Shiyu Chen, Chuntong Gao, Shalaila S Haas, Faye New, Dorret I Boomsma, Henry Brodaty, et al. Normative modelling of brain morphometry across the lifespan with centilebrain: algorithm benchmarking and model optimisation. The Lancet Digital Health, 6(3):e211–e221, 2024.

[13] Cosmin I Bercea, Benedikt Wiestler, Daniel Rueckert, and Julia A Schnabel. Evaluating normative representation learning in generative ai for robust anomaly detection in brain imaging. Nature Communications, 16(1):1624, 2025.

[14] Cosmin I. Bercea, Michael Neumayr, Daniel Rueckert, and Julia A Schnabel. Mask, stitch, and re-sample: Enhancing robustness and generalizability in anomaly detection through automatic diffusion models. In ICML 3rd Workshop on Interpretable Machine Learning in Healthcare (IMLH), 2023. URL https://openreview.net/forum?id=kTpafpXrqa.

[15] Carsten T Luth, David Zimmerer, Gregor Koehler, Paul F Jaeger, Fabian Isenensee, and Klaus H Maier-Hein. Contrastive representations for unsupervised anomaly detection and localization. In BVM Workshop, pages 246–252. Springer, 2023.

[16] Mai P Ho, Yang Song, Perminder S Sachdev, Lei Fan, Jiyang Jiang, and Wei Wen. A prior-sampling conditional variational autoencoder for neuroimaging normative modelling: Benchmarking deep learning against statistical approaches. Imaging Neuroscience, 4:IMAG–a, 2026.

[17] Ajay Nadig, Jakob Seidlitz, Cassidy L McDermott, Siyuan Liu, Richard Bethlehem, Tyler M Moore, Travis T Mallard, Liv S Clasen, Jonathan D Blumenthal, Francois Lalonde, et al. Morphological integration of the human brain across adolescence and adulthood. Proceedings of the National Academy of Sciences, 118(14):e2023860118, 2021.

[18] Neel Dey, Benjamin Billot, Hallee Wong, Clinton Wang, Mengwei Ren, Ellen Grant, Adrian Dalca, and Polina Golland. Learning general-purpose biomedical volume representations using randomized synthesis. In International Conference on Learning Representations, volume 2025, pages 32033–32064, 2025.

[19] Yuan Liu, Songyang Zhang, Jiacheng Chen, Zhaohui Yu, Kai Chen, and Dahua Lin. Improving pixel-based mim by reducing wasted modeling capability. In 2023 IEEE/CVF International Conference on Computer Vision (ICCV), pages 5338–5349. IEEE, 2023.

[20] Junru Zhao, Tianqin Li, Dunhan Jiang, Shenghao Wu, Alan Ramirez, and Tai Sing Lee. Perceptual inductive bias is what you need before contrastive learning. In 2025 IEEE/CVF Conference on Computer Vision and Pattern Recognition (CVPR), pages 9621–9630. IEEE, 2025.

[21] Yann LeCun, Yoshua Bengio, and Geoffrey Hinton. Deep learning. nature, 521(7553):436–444, 2015.

[22] Ali Hatamizadeh, Yucheng Tang, Vishwesh Nath, Dong Yang, Andriy Myronenko, Bennett Landman, Holger R Roth, and Daguang Xu. Unetr: Transformers for 3d medical image segmentation. In 2022 IEEE/CVF winter conference on applications of computer vision (WACV), pages 1748–1758. Ieee, 2022.

[23] Karoline Leiberg, Timo Blattner, Bethany Little, Victor BB Mello, Fernanda HP de Moraes, Christian Rummel, Peter N Taylor, Bruno Mota, and Yujiang Wang. Multiscale cortical morphometry reveals pronounced regional and scale-dependent variations across the lifespan. Cerebral Cortex, 35(6):bhaf154, 2025.

[24] John Ashburner, Chloe Hutton, Richard Frackowiak, Ingrid Johnsrude, Cathy Price, and Karl Friston. Identifying global anatomical differences: Deformation-based morphometry. Human brain mapping, 6(5-6):348–357, 1998.

[25] Nathalie E Holz, Mariam Zabihi, Seyed Mostafa Kia, Maximillian Monninger, Pascal-M Aggensteiner, Sebastian Siehl, Dorothea L Floris, Arun LW Bokde, Sylvane Desrivieres, Herta Flor, et al. A stable and replicable neural signature of lifespan adversity in the adult brain. Nature Neuroscience, 26(9):1603–1612, 2023.

[26] Yuting He, Boyu Wang, Rongjun Ge, Yang Chen, Guanyu Yang, and Shuo Li. Homeomorphism prior for false positive and negative problem in medical image dense contrastive representation learning. IEEE Transactions on Pattern Analysis and Machine Intelligence, 47(5):4122–4139, 2025.

[27] Jian Wang and Miaomiao Zhang. Geo-sic: learning deformable geometric shapes in deep image classifiers. Advances in Neural Information Processing Systems, 35:27994–28007, 2022.

[28] Alan Q Wang, Fangrui Huang, Bailey Trang, Wei Peng, Mohammad Abbasi, Kilian Pohl, Mert R Sabuncu, and Ehsan Adeli. Generating novel brain morphology by deforming learned templates. In International Conference on Medical Image Computing and Computer-Assisted Intervention, pages 207–217. Springer, 2025.

[29] Guoyuan Yang, Sizhong Zhou, Jelena Bozek, Hao-Ming Dong, Meizhen Han, Xi-Nian Zuo, Hesheng Liu, and Jia-Hong Gao. Sample sizes and population differences in brain template construction. NeuroImage, 206:116318, 2020.

[30] Jichang Zhang, Tongtong Che, Zekun Yang, Haoying Bai, Xiuying Wang, and Shuyu Li. Just: A joint universal and specific brain templates generation framework. NeuroImage, page 122140, 2026.

[31] Tony CW Mok and Albert CS Chung. Large deformation diffeomorphic image registration with laplacian pyramid networks. In International Conference on Medical Image Computing and Computer-Assisted Intervention, pages 211–221. Springer, 2020.

[32] Neel Dey, Mengwei Ren, Adrian V Dalca, and Guido Gerig. Generative adversarial registration for improved conditional deformable templates. In 2021 IEEE/CVF International Conference on Computer Vision (ICCV), pages 3909–3921. IEEE, 2021.

[33] Marianne Rakic, Andrew Hoopes, Mazdak S Abulnaga, Mert R Sabuncu, John V Guttag, Adrian V Dalca, Alzheimer’s Disease Neuroimaging Initiative, et al. Atlasmorph: Learning conditional deformable templates for brain mri. Medical image analysis, 110:103893, 2026.

[34] Miao Kang, Xiaojun Hu, Weilin Huang, Matthew R Scott, and Mauricio Reyes. Dual-stream pyramid registration network. Medical image analysis, 78:102379, 2022.

[35] Mingyuan Meng, Dagan Feng, Lei Bi, and Jinman Kim. Correlation-aware coarse-to-fine mlps for deformable medical image registration. In 2024 IEEE/CVF Conference on Computer Vision and Pattern Recognition (CVPR), pages 9645–9654. IEEE, 2024.

[36] Laurent Dinh, Jascha Sohl-Dickstein, and Samy Bengio. Density estimation using real nvp. arXiv preprint arXiv:1605.08803, 2016.

[37] Mark S Graham, Petru-Daniel Tudosiu, Paul Wright, Walter Hugo Lopez Pinaya, Petteri Teikari, Ashay Patel, Jean-Marie U-King-Im, Yee H Mah, James T Teo, Hans Rolf Jager, et al. Latent transformer models for out-of-distribution detection. Medical Image Analysis, 90:102967, 2023.

[38] Samet Akcay, Amir Atapour-Abarghouei, and Toby P Breckon. Ganomaly: Semi-supervised anomaly detection via adversarial training. In Asian conference on computer vision, pages 622–637. Springer, 2018.

[39] Rohit Jena, Pratik Chaudhari, and James C Gee. Adaptive riemannian optimization for multi-scale diffeomorphic matching. Nature Communications, 17(1):4774, 2026.

[40] Cosmin I Bercea, Daniel Rueckert, and Julia A Schnabel. What do aes learn? challenging common assumptions in unsupervised anomaly detection. In International Conference on Medical Image Computing and Computer-Assisted Intervention, pages 304–314. Springer, 2023.

[41] Ana Lawry Aguila, James Chapman, Mohammed Janahi, and Andre Altmann. Conditional vaes for confound removal and normative modelling of neurodegenerative diseases. In International Conference on Medical Image Computing and Computer-Assisted Intervention, pages 430–440. Springer, 2022.

[42] Serena Verdi, Saige Rutherford, Charlotte Fraza, Duygu Tosun, Andre Altmann, Lars Lau Raket, Jonathan M Schott, Andre F Marquand, James H Cole, and Alzheimer’s Disease Neuroimaging Initiative. Personalizing progressive changes to brain structure in alzheimer’s disease using normative modeling. Alzheimer’s & Dementia, 20(10):6998–7012, 2024.

[43] Liana G Apostolova, Amity E Green, Sona Babakchanian, Kristy S Hwang, Yi-Yu Chou, Arthur W Toga, and Paul M Thompson. Hippocampal atrophy and ventricular enlargement in normal aging, mild cognitive impairment and alzheimer’s disease. Alzheimer disease and associated disorders, 26(1):17, 2012.

[44] Didac Vidal-Pineiro, Øystein Sørensen, Marie Strømstad, Inge K Amlien, William Baare, David Bartres-Faz, Andreas M Brandmaier, Gabriele Cattaneo, Sandra Duzel, Paolo Ghisletta, et al. Vulnerability to memory decline in aging revealed by a mega-analysis of structural brain change. Nature Communications, 16(1):11488, 2025.

[45] Jean A Frazier, Sufen Chiu, Janis L Breeze, Nikos Makris, Nicholas Lange, David N Kennedy, Martha R Herbert, Eileen K Bent, Vamsi K Koneru, Megan E Dieterich, et al. Structural brain magnetic resonance imaging of limbic and thalamic volumes in pediatric bipolar disorder. American Journal of Psychiatry, 162(7):1256–1265, 2005.

[46] Rahul S Desikan, Florent Segonne, Bruce Fischl, Brian T Quinn, Bradford C Dickerson, Deborah Blacker, Randy L Buckner, Anders M Dale, R Paul Maguire, Bradley T Hyman, et al. An automated labeling system for subdividing the human cerebral cortex on mri scans into gyral based regions of interest. Neuroimage, 31(3):968–980, 2006.

[47] Manuela Schuetze, Min Tae M Park, Ivy YK Cho, Frank P MacMaster, M Mallar Chakravarty, and Signe L Bray. Morphological alterations in the thalamus, striatum, and pallidum in autism spectrum disorder. Neuropsychopharmacology, 41(11):2627–2637, 2016.

[48] Kuaikuai Duan, Lisa Eyler, Karen Pierce, Michael V Lombardo, Michael Datko, Donald J Hagler, Vani Taluja, Javad Zahiri, Kathleen Campbell, Cynthia Carter Barnes, et al. Differences in regional brain structure in toddlers with autism are related to future language outcomes. Nature communications, 15(1):5075, 2024.

[49] Milin Kim, Esten Leonardsen, Saige Rutherford, Geir Selbæk, Karin Persson, Nils Eiel Steen, Olav B Smeland, Torill Ueland, Genevieve Richard, Christian F Beckmann, et al. Mapping cerebellar anatomical heterogeneity in mental and neurological illnesses. Nature Mental Health, 2(10): 1196–1207, 2024.

[50] Charlotte M Pretzsch, Martina Arenella, Jason P Lerch, Michael V Lombardo, Christian Beckmann, Tim Schaefer, Johanna Leyhausen, Caroline Gurr, Anke Bletsch, Lisa M Berg, et al. Patterns of brain maturation in autism and their molecular associations. JAMA psychiatry, 81(12): 1253–1264, 2024.

[51] Ashlea Segal, Linden Parkes, Kevin Aquino, Seyed Mostafa Kia, Thomas Wolfers, Barbara Franke, Martine Hoogman, Christian F Beckmann, Lars T Westlye, Ole A Andreassen, et al. Regional, circuit and network heterogeneity of brain abnormalities in psychiatric disorders. Nature neuroscience, 26(9):1613–1629, 2023.

[52] Bethany Little, Nida Alyas, Alexander Surtees, Gavin P Winston, John S Duncan, David A Cousins, John-Paul Taylor, Peter Taylor, Karoline Leiberg, and Yujiang Wang. Brain morphology normative modelling platform for abnormality and centile estimation: brain monocle. Imaging Neuroscience, 3:imag a 00438, 2025.

[53] Sarah K Madsen, April J Ho, Xue Hua, Priya S Saharan, Arthur W Toga, Clifford R Jack Jr, Michael W Weiner, Paul M Thompson, Alzheimer’s Disease Neuroimaging Initiative, et al. 3d maps localize caudate nucleus atrophy in 400 alzheimer’s disease, mild cognitive impairment, and healthy elderly subjects. Neurobiology of aging, 31(8):1312–1325, 2010.

[54] Mark L Hatzenbuehler, Katie A McLaughlin, David G Weissman, and Mina Cikara. A research agenda for understanding how social inequality is linked to brain structure and function. Nature human behaviour, 8(1):20–31, 2024.

[55] Maria A Di Biase, Ye Ella Tian, Richard AI Bethlehem, Jakob Seidlitz, Aaron F Alexander-Bloch, BT Thomas Yeo, and Andrew Zalesky. Mapping human brain charts cross-sectionally and longitudinally. Proceedings of the National Academy of Sciences, 120(20):e2216798120, 2023.

[56] Benoit Dufumier, Antoine Grigis, Julie Victor, Corentin Ambroise, Vincent Frouin, and Edouard Duchesnay. Openbhb: a large-scale multi-site brain mri data-set for age prediction and debiasing. NeuroImage, 263:119637, 2022.

[57] Ronald Carl Petersen, Paul S Aisen, Laurel A Beckett, Michael C Donohue, Anthony Collins Gamst, Danielle J Harvey, Clifford R Jack Jr, William J Jagust, Leslie M Shaw, Arthur W Toga, et al. Alzheimer’s disease neuroimaging initiative (adni) clinical characterization. Neurology, 74 (3):201–209, 2010.

[58] Daniel S Marcus, Tracy H Wang, Jamie Parker, John G Csernansky, John C Morris, and Randy L Buckner. Open access series of imaging studies (oasis): cross-sectional mri data in young, middle aged, nondemented, and demented older adults. Journal of cognitive neuroscience, 19(9):1498–1507, 2007.

[59] Daniel S Marcus, Anthony F Fotenos, John G Csernansky, John C Morris, and Randy L Buckner. Open access series of imaging studies: longitudinal mri data in nondemented and demented older adults. Journal of cognitive neuroscience, 22(12):2677–2684, 2010.

[60] Kathryn A Ellis, Ashley I Bush, David Darby, Daniela De Fazio, Jonathan Foster, Peter Hudson, Nicola T Lautenschlager, Nat Lenzo, Ralph N Martins, Paul Maruff, et al. The australian imaging, biomarkers and lifestyle (aibl) study of aging: methodology and baseline characteristics of 1112 individuals recruited for a longitudinal study of alzheimer’s disease. International psychogeriatrics, 21(4):672–687, 2009.

[61] Arno Klein, Satrajit S Ghosh, Forrest S Bao, Joachim Giard, Yrjo Hame, Eliezer Stavsky, Noah Lee, Brian Rossa, Martin Reuter, Elias Chaibub Neto, et al. Mindboggling morphometry of human brains. PLoS computational biology, 13(2):e1005350, 2017.

[62] Kate Brody Nooner, Stanley J Colcombe, Russell H Tobe, Maarten Mennes, Melissa M Benedict, Alexis sL Moreno, Laura J Panek, Shaquanna Brown, Stephen T Zavitz, Qingyang Li, et al. The nki-rockland sample: a model for accelerating the pace of discovery science in psychiatry. Frontiers in neuroscience, 6:152, 2012.

[63] Adriana Di Martino, Chao-Gan Yan, Qingyang Li, Erin Denio, Francisco X Castellanos, Kaat Alaerts, Jeffrey S Anderson, Michal Assaf, Susan Y Bookheimer, Mirella Dapretto, et al. The autism brain imaging data exchange: towards a large-scale evaluation of the intrinsic brain architecture in autism. Molecular psychiatry, 19(6):659–667, 2014.

[64] Ujjwal Baid, Satyam Ghodasara, Suyash Mohan, Michel Bilello, Evan Calabrese, Errol Colak, Keyvan Farahani, Jayashree Kalpathy-Cramer, Felipe C Kitamura, Sarthak Pati, et al. The rsnaasnr-miccai brats 2021 benchmark on brain tumor segmentation and radiogenomic classification. arXiv preprint arXiv:2107.02314, 2021.

[65] Stuti Chakraborty, Mahir H Khan, Ezequiel de la Rosa, Octavio Marin-Pardo, Bethany P Tavenner, John Absher, Tim-Mathis Beutel, Felix Bitzer, Leonardo Bonilha, Michael R Borich, et al. An updated open-source, large dataset of t1-weighted stroke brain mris and lesion segmentation masks. medRxiv, pages 2026–11, 2026.

[66] Nicholas J Tustison, Brian B Avants, Philip A Cook, Yuanjie Zheng, Alexander Egan, Paul A Yushkevich, and James C Gee. N4itk: improved n3 bias correction. IEEE transactions on medical imaging, 29(6):1310–1320, 2010.

[67] Vladimir Fonov, Alan C Evans, Kelly Botteron, C Robert Almli, Robert C McKinstry, D Louis Collins, Brain Development Cooperative Group, et al. Unbiased average age-appropriate atlases for pediatric studies. Neuroimage, 54(1):313–327, 2011.

[68] Nicholas J Tustison, Philip A Cook, Andrew J Holbrook, Hans J Johnson, John Muschelli, Gabriel A Devenyi, Jeffrey T Duda, Sandhitsu R Das, Nicholas C Cullen, Daniel L Gillen, et al. The antsx ecosystem for quantitative biological and medical imaging. Scientific reports, 11(1):9068, 2021.

[69] Yongyue Zhang, Michael Brady, and Stephen Smith. Segmentation of brain mr images through a hidden markov random field model and the expectation-maximization algorithm. IEEE transactions on medical imaging, 20(1):45–57, 2001.

[70] Ethan Perez, Florian Strub, Harm De Vries, Vincent Dumoulin, and Aaron Courville. Film: Visual reasoning with a general conditioning layer. In Proceedings of the AAAI conference on artificial intelligence, volume 32, 2018.

[71] Tsung-Yi Lin, Piotr Dollar, Ross Girshick, Kaiming He, Bharath Hariharan, and Serge Belongie. Feature pyramid networks for object detection. In 2017 IEEE conference on computer vision and pattern recognition (CVPR), pages 936–944. Ieee, 2017.

[72] Yixuan Zhou, Xing Xu, Jingkuan Song, Fumin Shen, and Heng Tao Shen. Msflow: Multiscale flow-based framework for unsupervised anomaly detection. IEEE transactions on neural networks and learning systems, 36(2):2437–2450, 2024.

[73] Durk P Kingma and Prafulla Dhariwal. Glow: Generative flow with invertible 1×1 convolutions. Advances in neural information processing systems, 31, 2018.

[74] Diederik P Kingma and Jimmy Ba. Adam: A method for stochastic optimization. arXiv preprint arXiv:1412.6980, 2014.

[75] Chun-Liang Li, Kihyuk Sohn, Jinsung Yoon, and Tomas Pfister. Cutpaste: Self-supervised learning for anomaly detection and localization. In 2021 IEEE/CVF conference on computer vision and pattern recognition (CVPR), pages 9659–9669. IEEE, 2021.

