## Supplementary Information for "Normative modelling of morphological representations for zero-shot anomaly detection in brain MRI"

[1]State Key Laboratory of Cognitive Neuroscience and Learning, Beijing Normal University, Beijing, 100875, China
[2]School of Medical Science and Engineering, Beijing Institute of Technology, Beijing, 100081, China
[†]Corresponding authors: Shuyu Li, Tongtong Che
✉ shuyuli@bnu.edu.cn, che@bnu.edu.cn


#### Supplementary sections



| | | |
|---|---|---|
| **1** | **Data Details** | **3** |
| 1.1 | Dataset information | 3 |
| 1.2 | Image preprocessing | 3 |
| 1.3 | Brain tissue segmentation | 4 |
| 1.4 | Image quality control | 5 |
| 1.5 | Synthetic anomaly generation | 5 |
| **2** | **Experiment Details** | **7** |
| 2.1 | Registration protocols for evaluating anatomical references and registration methods | 7 |
| 2.2 | Evaluation metrics for anatomical references and registration | 8 |
| 2.3 | Evaluation metrics for anomaly localisation | 9 |
| 2.4 | Threshold selection | 9 |
| 2.5 | Morphological ageing score | 9 |
| 2.6 | Regional analysis of anomaly scores and MAS | 11 |
| 2.7 | Application to datasets without demographic information | 11 |
| 2.8 | New-site adaptation | 11 |
| 2.9 | Implementation of comparison methods | 14 |
| 2.10 | Statistical analysis | 16 |
| **3** | **Framework details** | **17** |
| 3.1 | Network architecture | 17 |
| 3.2 | Training details | 19 |



#### Supplementary tables



| | | |
|---|---|---|
| 1 | Demographic distributions by dataset | 5 |
| 2 | Demographic distributions of the ten OpenBHB cohorts | 6 |

| | | |
|---|---|---|
| 3 | Demographic distributions of the test data | 7 |
| 4 | Evaluation metrics for anatomical reference and registration assessment | 8 |
| 5 | Evaluation metrics for anomaly localisation | 9 |
| 6 | Architecture and parameter counts of Normorph | 19 |


#### Supplementary figures


| | | |
|---|---|---|
| 1 | Age and sex distributions of the development and test sets | 3 |
| 2 | Cross-dataset variation in image intensity and appearance | 4 |
| 3 | Derivation of morphological ageing maps | 10 |
| 4 | Adjusted age-band AD–NC differences in whole-brain anomaly scores and MAS in ADNI | 10 |
| 5 | Regional anomaly scores and MAS across 69 brain regions in AD | 12 |
| 6 | Regional anomaly scores and MAS across 69 brain regions in ASD | 13 |
| 7 | Demographic-condition averaging without age and sex information | 14 |
| 8 | Progressive registration and conditional morphological sampling | 18 |
| 9 | Training and validation loss trajectories of Normorph | 19 |

### 1 Data Details

#### 1.1 Dataset information

The development set comprised 3,639 training and 561 validation scans. Training, validation and test partitions contained mutually exclusive participants. Demographic summaries are scan-based and include repeated scans within each partition. Age and sex distributions of the development and test sets are shown in Supplementary Fig. 1. Dataset and OpenBHB subcohort distributions are reported in Supplementary Tables 1 and 2; test-group distributions are reported in Supplementary Table 3. As shown in Supplementary Fig. 2, the 19 datasets exhibited noticeable differences in both normalised intensity distributions and visual appearance.

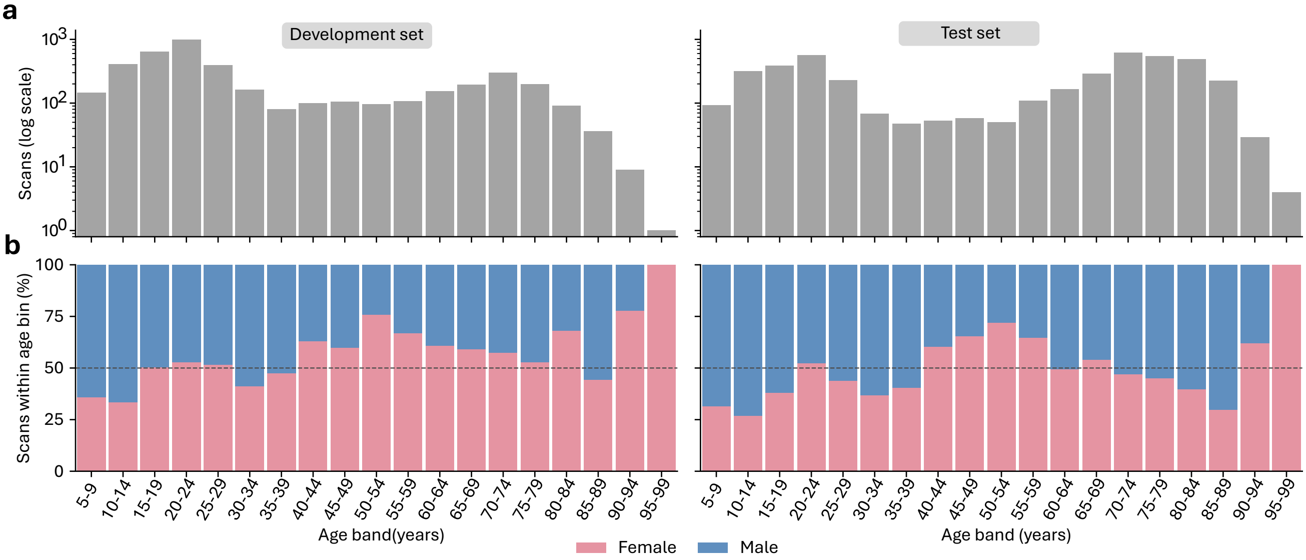


Supplementary Figure 1: **Age and sex distributions of the development and test sets.** The left column shows the 4,200 development scans and the right column the 4,324 acquired internal test scans. **a**, Scan counts in 5-year age bands, shown on a logarithmic scale. **b**, Percentages of scans from female (pink) and male (blue) participants within each age band. Dashed lines indicate 50%.

#### 1.2 Image preprocessing

T1-weighted (T1w) magnetic resonance imaging (MRI) scans underwent N4 bias-field correction, brain extraction and affine registration to ICBM152 using ANTsPy and ANTsPyNet, followed by resampling to a $160 \times 192 \times 224$-voxel grid. For each scan, foreground voxels were defined as those with finite intensities greater than 0.01 on the input grid. The 1st and 99th percentiles were computed from these foreground intensities, which were then clipped to the percentile bounds and linearly rescaled to $[0, 1]$. All other voxels were set to zero. The normalised image was then centrally cropped or zero-padded to $160 \times 160 \times 192$ voxels. We used the following ANTsPy[1] and ANTsPyNet[2] commands:

```
import ants
import antspynet

# N4 bias-field correction
corrected = ants.n4_bias_field_correction(
        image,
```

[1] https://github.com/ANTsX/ANTsPy/blob/main/ants/ops/bias_correction.py https://github.com/ANTsX/ANTsPy/blob/main/ants/registration/registration.py

[2] https://github.com/ANTsX/ANTsPyNet/blob/main/antspynet/utilities/brain_extraction.py

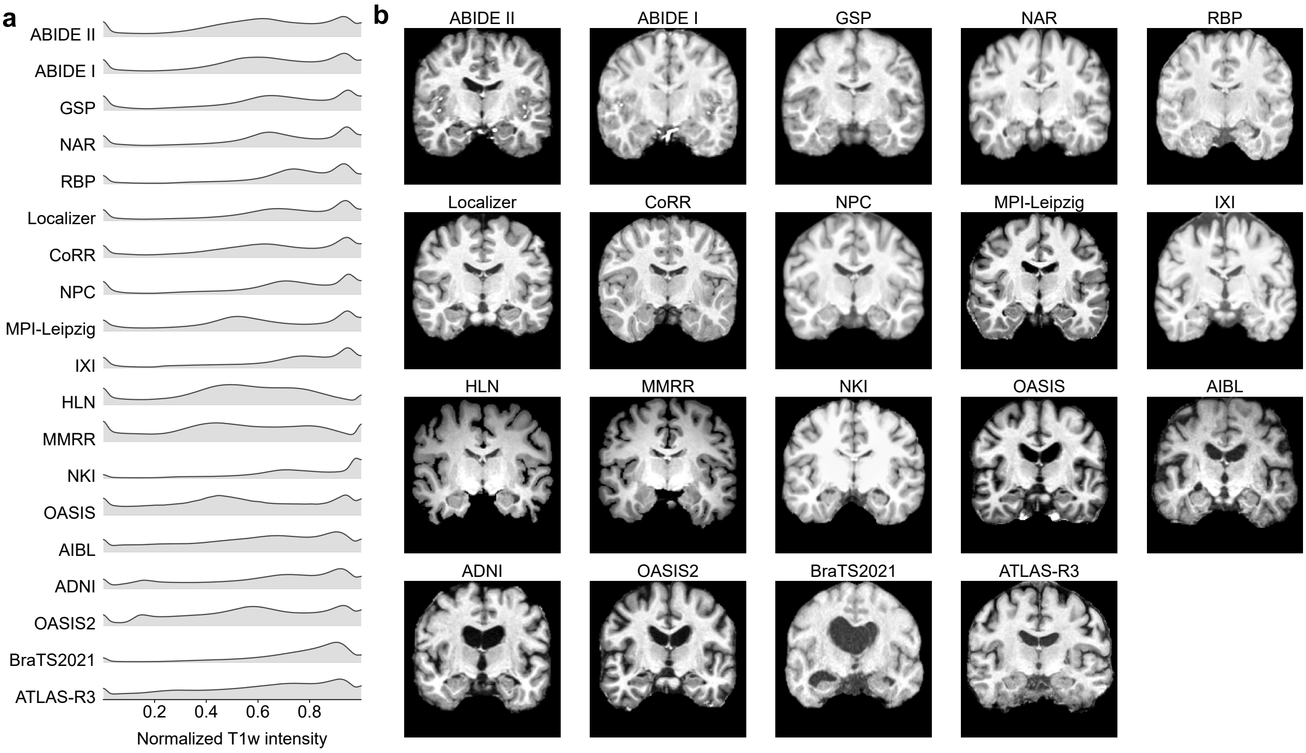


Supplementary Figure 2: **Cross-dataset variation in image intensity and appearance.** **a**, Intensity distributions of normalised brain images across all 19 datasets. **b**, Representative T1-weighted (T1w) images, with one scan randomly selected from each dataset.

```
        mask=ants.get_mask(image, cleanup=2),
        shrink_factor=4,
        convergence={"iters": [50, 50, 30, 20], "tol": 1e-7},
)

# Brain extraction
probability = antspynet.brain_extraction(
        corrected, modality="t1"
)
mask = ants.threshold_image(probability, 0.5, 1.0, 1, 0)
mask = ants.iMath(mask, "FillHoles")
mask = ants.iMath(mask, "GetLargestComponent")
mask = ants.iMath(mask, "MD", 1)
mask = ants.iMath(mask, "ME", 1)

# Affine registration
registration = ants.registration(
        fixed=template,
        moving=corrected * mask,
        type_of_transform="AffineFast",
        aff_metric="mattes",
        aff_sampling=32,
)
```

##### 1.3 Brain tissue segmentation

To evaluate template quality and registration accuracy, preprocessed, brain-extracted T1w images were segmented into cerebrospinal fluid, grey matter and white matter using FSL FAST. Hard segmentation

Supplementary Table 1: **Demographic distributions by dataset.** Age is reported as mean ± standard deviation (range). The development set includes training and validation scans. Dashes indicate unavailable demographic information. OpenBHB subcohorts are listed in Supplementary Table 2.

| Dataset | Split | Age, years | Female (%) | Male (%) |
| --- | --- | --- | --- | --- |
| ADNI | Development | 76.2 ± 4.8 (63.0–90.0) | 50.8 | 49.2 |
| | Test | 75.6 ± 7.2 (55.0–91.0) | 40.8 | 59.2 |
| AIBL | Development | 72.7 ± 5.9 (60.0–91.0) | 55.7 | 44.3 |
| | Test | 73.6 ± 7.1 (60.0–92.0) | 60.4 | 39.6 |
| HLN | Development | 28.0 ± 5.5 (23.0–39.0) | 44.4 | 55.6 |
| | Test | 27.3 ± 2.9 (24.0–29.0) | 66.7 | 33.3 |
| MMRR | Development | 31.5 ± 10.2 (22.0–61.0) | 52.9 | 47.1 |
| | Test | 29.7 ± 6.9 (25.0–42.0) | 16.7 | 83.3 |
| OpenBHB | Development | 25.0 ± 14.4 (5.9–86.3) | 47.9 | 52.1 |
| | Test | 23.1 ± 13.4 (6.0–88.0) | 40.2 | 59.8 |
| NKI–RS | Development | 39.9 ± 20.4 (6.0–80.0) | 61.1 | 38.9 |
| | Test | 40.5 ± 20.7 (7.0–80.0) | 62.4 | 37.6 |
| OASIS-1 | Development | 69.5 ± 13.5 (33.0–90.0) | 72.2 | 27.8 |
| | Test | 47.6 ± 25.6 (18.0–96.0) | 58.0 | 42.0 |
| OASIS-2 | Development | 76.0 ± 7.8 (61.0–95.0) | 66.7 | 33.3 |
| | Test | 77.1 ± 7.5 (60.0–98.0) | 52.7 | 47.3 |
| ATLAS-R3 | Test | – | – | – |
| BraTS2021 | Test | – | – | – |
| Synthetic | Test | 37.7 ± 24.5 (6.0–97.0) | 51.5 | 48.5 |

maps were centrally cropped or padded to match the corresponding images and used to calculate tissue Dice after registration, excluding the background. Tissue segmentation was an auxiliary step for this evaluation and is not required for Normorph inference. Segmentation was performed using the following command:

```
fast -t 1 -n 3 -H 0.1 -I 4 -l 20.0 brain_extracted_T1w.nii.gz
```

#### 1.4 Image quality control

After preprocessing, two researchers, each with several years of experience in MRI processing, manually reviewed all MRI scans across the study cohorts. Scans with inadequate preprocessing quality were excluded before the training, validation and test sets were defined.

#### 1.5 Synthetic anomaly generation

We generated 2,000 synthetic abnormal scans from control test images, with one anomaly per scan: 509 deformation, 487 signal-void, 494 textured-noise and 510 CutPaste scans. Anomaly type was randomly assigned, and the mask radius parameter was sampled from $\{12, 20, 28, 36, 44\}$ voxels. Irregular masks were generated within the brain by combining three low-resolution Gaussian random fields, trilinearly upsampling them and applying a spatial envelope, thresholding and connected-component selection.

Supplementary Table 2: **Demographic distributions of the ten OpenBHB cohorts.** Age is reported as mean ± standard deviation (range). The development set includes training and validation scans. Percentages describe the sex distribution within each cohort and partition. Scans from participants with autism spectrum disorder (ASD) were grouped with the ABIDE I subcohort of OpenBHB for reporting.

| OpenBHB cohort | Split | Age, years | Female (%) | Male (%) |
| --- | --- | --- | --- | --- |
| ABIDE I | Development | 17.0 ± 7.8 (6.5–48.0) | 19.3 | 80.7 |
| | Test | 16.6 ± 7.0 (7.0–56.2) | 13.4 | 86.6 |
| ABIDE II | Development | 15.2 ± 9.6 (5.9–64.0) | 25.3 | 74.7 |
| | Test | 14.5 ± 8.6 (6.4–51.0) | 32.9 | 67.1 |
| CoRR | Development | 24.4 ± 15.0 (6.0–83.0) | 52.7 | 47.3 |
| | Test | 25.4 ± 16.0 (6.0–88.0) | 49.2 | 50.8 |
| GSP | Development | 21.5 ± 2.8 (19.0–35.0) | 58.4 | 41.6 |
| | Test | 21.4 ± 2.8 (19.0–35.0) | 58.0 | 42.0 |
| IXI | Development | 48.9 ± 16.7 (20.2–86.3) | 53.9 | 46.1 |
| | Test | 47.8 ± 15.9 (20.0–83.5) | 57.2 | 42.8 |
| Localizer | Development | 24.8 ± 7.1 (18.0–49.0) | 47.9 | 52.1 |
| | Test | 22.1 ± 2.9 (18.0–29.0) | 70.6 | 29.4 |
| MPI-Leipzig | Development | 34.8 ± 17.4 (22.5–77.5) | 43.0 | 57.0 |
| | Test | 34.0 ± 17.3 (22.5–77.5) | 40.3 | 59.7 |
| NAR | Development | 21.9 ± 4.7 (18.0–47.0) | 61.9 | 38.1 |
| | Test | 22.0 ± 4.8 (18.0–53.0) | 54.3 | 45.7 |
| NPC | Development | 26.4 ± 4.1 (22.0–35.0) | 52.5 | 47.5 |
| | Test | 25.9 ± 4.6 (20.0–35.0) | 56.2 | 43.8 |
| RBP | Development | 23.0 ± 4.0 (18.0–32.0) | 59.1 | 40.9 |
| | Test | 23.2 ± 6.6 (18.0–40.0) | 33.3 | 66.7 |

Binary masks were retained as voxel-level ground truth, whereas smooth boundary weights were used to blend intensity alterations into the surrounding tissue. This construction follows the general anomaly-simulation principle of DRAEM [1], but uses multiscale Gaussian fields rather than Perlin noise.

The four anomaly types were generated as follows:

- **Local deformation:** a spatially weighted displacement field warped the image locally, with the radius controlling the affected extent and a maximum displacement amplitude of 16 voxels.

- **Signal void:** intensities were set to zero in the mask interior and smoothly blended with the original image at the boundary.

- **Textured noise:** multiscale Gaussian fields generated spatially correlated texture. Its mean intensity was shifted above or below the local tissue median by 1.0–1.2 times the brain intensity interquartile range, with texture amplitude scaled to 0.20 times this range. The resulting intensities were clipped to $[0, 1]$ and smoothly blended within the mask.

- **CutPaste:** image content from a distant region of the same scan was transferred to the masked location and blended with the surrounding tissue, introducing local structural inconsistencies [2].

Supplementary Table 3: **Demographic distributions of the test data.** Age is reported as mean ± standard deviation (range). NC, normal control; MCI, mild cognitive impairment; AD, Alzheimer's disease; ASD, autism spectrum disorder. Synthetic cases were generated from control-group test images. Dashes indicate unavailable demographic information.

| Group | Scans | Age, years | Female (%) | Male (%) |
| --- | --- | --- | --- | --- |
| NC | 2,170 | 37.1 ± 24.0 (6.0–97.0) | 52.1 | 47.9 |
| MCI | 1,306 | 75.7 ± 7.2 (55.0–92.0) | 36.9 | 63.1 |
| AD | 545 | 75.5 ± 7.6 (55.0–98.0) | 50.8 | 49.2 |
| ASD | 303 | 16.2 ± 6.4 (7.1–45.1) | 13.2 | 86.8 |
| Signal void | 487 | 37.1 ± 23.8 (7.0–93.0) | 50.1 | 49.9 |
| Textured noise | 494 | 36.9 ± 24.3 (6.0–97.0) | 48.2 | 51.8 |
| CutPaste | 510 | 37.5 ± 24.4 (6.4–91.0) | 52.2 | 47.8 |
| Local deformation | 509 | 39.0 ± 25.4 (6.7–94.0) | 55.2 | 44.8 |
| Glioma | 537 | – | – | – |
| Stroke | 1,434 | – | – | – |

### 2 Experiment Details

#### 2.1 Registration protocols for evaluating anatomical references and registration methods

We conducted two registration evaluations on the validation set to assess the anatomical templates and the registration network.

**Anatomical template evaluation.** Conditional, global, age/sex-mismatched conditional and ICBM152 templates were evaluated under identical FireANTs registration settings to isolate differences due to the reference templates. For image-alignment evaluation, each individual scan served as the fixed target with the template as the moving image. For pairwise tissue Dice, individual scans were registered to the same template and tissue labels were warped using nearest-neighbour interpolation. We used the following FireANTs registration configuration[3]:

```
from fireants.registration.greedy import GreedyRegistration

registration = GreedyRegistration(
        fixed_images=fixed,
        moving_images=moving,
        scales=[4, 2, 1],
        iterations=[100, 50, 20],
        loss_type="cc",
        cc_kernel_size=5,
        deformation_type="compositive",
        smooth_warp_sigma=0.5,
        smooth_grad_sigma=1.0,
        optimizer="Adam",
        optimizer_lr=0.5,
        reduction="mean",
)
registration.optimize()
warped_image = registration.evaluate(fixed, moving)
```

[3] https://github.com/rohitrango/FireANTs/blob/main/fireants/registration/greedy.py

Supplementary Table 4: **Evaluation metrics for anatomical reference and registration assessment.** Higher structural similarity (SSIM) and tissue Dice indicate better image similarity and tissue alignment, respectively. Lower deformation magnitudes indicate smaller displacements and reduced systematic deformation, whereas a lower folding ratio indicates fewer local foldings. Here, $I$ and $J$ denote the warped template and individual image; $\Omega$ is the evaluated spatial domain; $u_i$ is the displacement field for subject $i$; $\phi_i = \mathrm{Id} + u_i$ is the sampling transformation, with Id denoting the identity map; and $\bar{u}_b = |B_b|^{-1} \sum_{i \in B_b} u_i$ is the mean displacement field in 5-year age bin $b$.

| Metric | Definition | Interpretation |
| --- | --- | --- |
| SSIM ↑ | $\frac{(2\mu_I \mu_J + C_1)(2\sigma_{IJ} + C_2)}{(\mu_I^2 + \mu_J^2 + C_1)(\sigma_I^2 + \sigma_J^2 + C_2)}$ | Measures local structural similarity between the warped template and individual image, averaged over evaluated brain locations. $\mu$, $\sigma^2$, and $\sigma_{IJ}$ denote local means, variances, and covariance; $C_1$ and $C_2$ are stabilising constants. |
| Dice ↑ | $\frac{1}{K} \sum_{k=1}^{K} \frac{2\lvert S_{ik} \cap S_{jk} \rvert}{\lvert S_{ik} \rvert + \lvert S_{jk} \rvert}$ | Measures the overlap of corresponding tissue labels from two subjects after registration to the same template. $S_{ik}$ and $S_{jk}$ denote their aligned masks for tissue $k$; $K = 3$ for grey matter, white matter, and cerebrospinal fluid. |
| $\lVert \mathrm{Def} \rVert$ ↓ | $\frac{1}{\lvert \Omega \rvert} \sum_{x \in \Omega} \lVert u_i(x) \rVert_2$ | Measures the spatially averaged Euclidean displacement magnitude for each subject, expressed in voxel units. |
| $\lVert \text{Mov. Def} \rVert$ ↓ | $\frac{1}{\lvert \Omega \rvert} \sum_{x \in \Omega} \lVert \bar{u}_b(x) \rVert_2$ | Measures systematic displacement within each 5-year age bin. Vector fields are averaged before their magnitudes are computed; the resulting values are summarised across non-empty bins. |
| Folding ratio ↓ | $\frac{1}{\lvert \Omega \rvert} \sum_{x \in \Omega} \mathbf{1}[\det(\nabla \phi_i(x)) < 0]$ | Measures the proportion of voxels with a negative transformation Jacobian determinant, indicating local folding. |

**Registration method evaluation.** We further compared the pyramid registration network (PRNet) with FireANTs on the same control scans using the age- and sex-matched conditional template for each scan, holding the anatomical reference fixed while varying the registration method under the image-alignment and pairwise tissue Dice protocols above. For pairwise tissue Dice, PRNet was run with swapped fixed and moving inputs to estimate displacement fields mapping individual scans into the reference space.

#### 2.2 Evaluation metrics for anatomical references and registration

Both evaluations used five complementary metrics: structural similarity (SSIM), pairwise tissue Dice, deformation magnitude ($\lVert \mathrm{Def} \rVert$), age-bin mean deformation magnitude ($\lVert \text{Mov. Def} \rVert$) and folding ratio (Supplementary Table 4).

SSIM was computed between the warped reference template and the individual image. Pairwise tissue Dice measured the overlap between tissue segmentations from pairs of subjects after registration to the same reference template. Deformation magnitude and folding ratio were calculated per subject, with folding defined as the proportion of voxels with a negative Jacobian determinant of the spatial transformation and reported as a percentage. For $\lVert \text{Mov. Def} \rVert$, displacement fields were first averaged within each 5-year age bin, and the magnitude of the resulting mean field was then calculated.

Supplementary Table 5: **Evaluation metrics for anomaly localisation.** All metrics range from 0 to 1, with higher values indicating better performance. The area under the receiver operating characteristic curve (AUROC) is calculated from continuous anomaly scores, whereas recall and Dice require binary predictions. TP, FP, and FN denote true-positive, false-positive, and false-negative voxels, respectively; TPR and FPR denote the true-positive and false-positive rates.

| Metric | Definition | Interpretation | Threshold |
| --- | --- | --- | --- |
| AUROC ↑ | $\int_0^1 \mathrm{TPR}\, d(\mathrm{FPR})$ | Measures how well continuous anomaly scores distinguish abnormal from normal voxels. | No |
| Recall ↑ | $\frac{\mathrm{TP}}{\mathrm{TP} + \mathrm{FN}}$ | Measures the proportion of ground-truth abnormal voxels that are correctly detected. | Yes |
| Dice ↑ | $\frac{2\mathrm{TP}}{2\mathrm{TP} + \mathrm{FP} + \mathrm{FN}}$ | Measures the spatial overlap between predicted and ground-truth anomaly masks. | Yes |

#### 2.3 Evaluation metrics for anomaly localisation

Voxel-wise anomaly localisation was evaluated using the area under the receiver operating characteristic curve (AUROC), recall and Dice, as summarised in Supplementary Table 5. Metrics were calculated separately for each scan within the foreground mask $M_i$ and subsequently averaged across the test set.

#### 2.4 Threshold selection

A method-specific threshold was determined from the foreground anomaly scores pooled across the corresponding validation scans. For method $m$, the threshold was defined as the 98th percentile,

$$\tau_m = Q_{0.98}\left(S_m^{\mathrm{val}}\right), \tag{1}$$

where $S_m^{\mathrm{val}}$ denotes the pooled sample of foreground anomaly scores drawn from the corresponding validation scans for method $m$. Voxels with anomaly scores greater than or equal to $\tau_m$ were labelled abnormal. The threshold was fixed before test evaluation and used to calculate recall and Dice.

#### 2.5 Morphological ageing score

For each scan, the observed image and sex were held fixed, while the age condition was varied jointly in the reference generator and conditional normalising flows from 5 years younger to 5 years older than chronological age, in 1-year increments. All network parameters and validation calibration statistics remained fixed. Supplementary Fig. 3 illustrates this procedure for representative NC and AD scans.

For scan $i$, let $A_i(x; b)$ denote the calibrated anomaly score at full-resolution voxel $x$ under candidate age $b$, and let $a_i$ denote chronological age. The mean anomaly scores under older and younger conditions were

$$\bar{A}_{i,\pm 5}(x) = \frac{1}{5} \sum_{k=1}^{5} A_i(x; a_i \pm k). \tag{2}$$

Here, $\bar{A}_{i,+5}(x)$ and $\bar{A}_{i,-5}(x)$ denote mean anomaly scores over the five older and five younger age conditions, respectively. The voxel-wise morphological ageing score (MAS) was defined as

$$\mathrm{MAS}_i(x) = \left[A_i(x; a_i) - \bar{A}_{i,+5}(x)\right]_+ - \left[A_i(x; a_i) - \bar{A}_{i,-5}(x)\right]_+, \tag{3}$$

where $[t]_+ = \max(t, 0)$. Rectification was applied after averaging over age conditions. Positive and negative values indicate greater compatibility with older and younger normative conditions, respectively. The resulting voxel-wise scores form the morphological ageing map.

A fixed brain-envelope mask $M_i^{\mathrm{MAS}}$ was derived from each preprocessed image by thresholding at 0.01, retaining the largest connected component, applying three-dimensional morphological closing with a spherical radius of two voxels, and filling enclosed holes. This mask replaced the condition-dependent foreground mask used for routine anomaly scoring and was held fixed across all candidate ages. The morphological ageing map was smoothed within this mask using a mask-normalised Gaussian kernel with $\sigma_{\mathrm{s}} = 1$ voxel,

$$\widetilde{\mathrm{MAS}}_i(x) = M_i^{\mathrm{MAS}}(x) \frac{[G_{\sigma_{\mathrm{s}}} * (M_i^{\mathrm{MAS}} \, \mathrm{MAS}_i)](x)}{\max\{[G_{\sigma_{\mathrm{s}}} * M_i^{\mathrm{MAS}}](x), 10^{-8}\}}. \tag{4}$$

Here, $G_{\sigma_{\mathrm{s}}}$ is the Gaussian kernel and $*$ denotes convolution. The scan-level MAS was the mean of $\widetilde{\mathrm{MAS}}_i$ within $M_i^{\mathrm{MAS}}$.

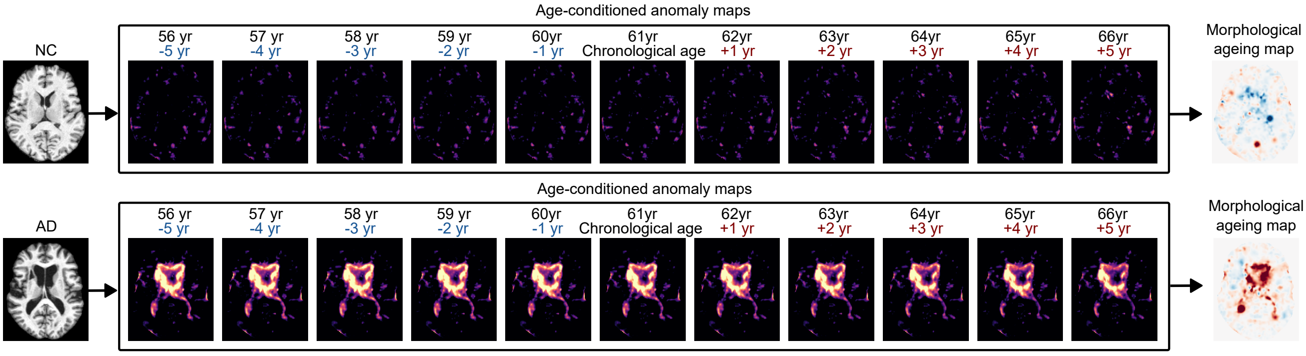


Supplementary Figure 3: **Derivation of morphological ageing maps from age-conditioned anomaly maps.** Representative scans from normal controls (NC) and participants with Alzheimer's disease (AD) are evaluated across age conditions from 5 years younger to 5 years older than chronological age, while the observed image and sex are held fixed. The anomaly map computed using the participant's chronological age serves as the reference. The resulting age-conditioned anomaly maps are combined to derive the morphological ageing map, with positive and negative values indicating older- and younger-appearing morphology, respectively, relative to chronological age.

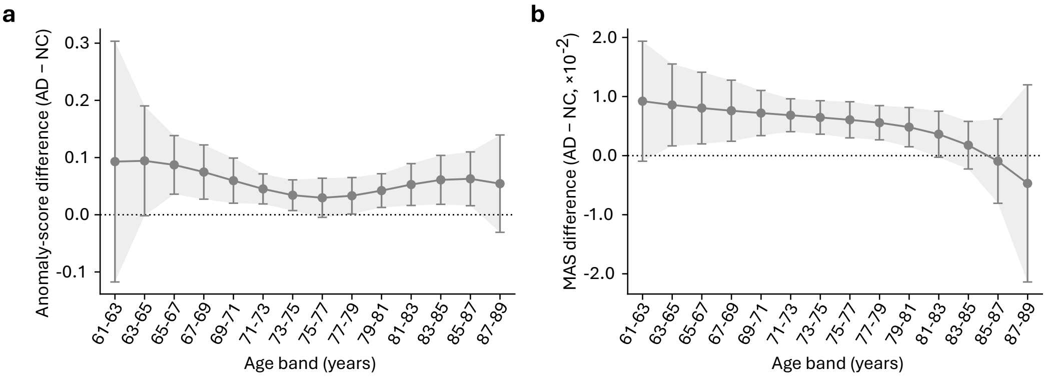


Supplementary Figure 4: **Adjusted age-band AD–NC differences in whole-brain anomaly scores and MAS in ADNI.** **a,b**, Age-specific differences between participants with Alzheimer's disease (AD) and normal controls (NC) in whole-brain anomaly scores (**a**) and morphological ageing scores (MAS, **b**), estimated from sex-adjusted spline models and summarised across 2-year age bands (Methods). Error bars and shading indicate pointwise 95% confidence intervals (CIs); dotted horizontal lines denote zero difference. Mean anomaly-score differences remained positive across age bands, whereas MAS differences were generally positive but smaller at older ages, potentially reflecting greater overlap between AD-related morphology and normal ageing at advanced ages [3], with sparse observations at the age extremes limiting interpretation.

#### 2.6 Regional analysis of anomaly scores and MAS

Group-mean regional anomaly scores and MAS, together with their AD–NC differences across all 69 regions, are shown in Supplementary Fig. 5. Across regions, AD–NC differences in anomaly scores correlated positively with those in MAS ($\rho = 0.645$). The correlation was weak across the 48 cortical regions ($\rho = 0.168$) but stronger across the 21 regions of the subcortical atlas ($\rho = 0.795$), remaining strong after excluding the bilateral cerebral cortex and white-matter summary regions ($\rho = 0.767$ across 17 regions). This regional contrast suggests that AD-associated morphological abnormalities differ in their alignment with age-related variation, with greater deviation more closely linked to older-appearing morphology in subcortical and ventricular regions than in the cortex.

Corresponding regional results for ASD are shown in Supplementary Fig. 6. Across all 69 regions, ASD–NC differences in anomaly scores correlated positively with those in MAS ($\rho = 0.470$). Correlations were weaker across the 48 cortical regions ($\rho = 0.244$) and the 21 regions of the subcortical atlas ($\rho = 0.305$), becoming negligible after excluding the same four cerebral cortex and white-matter summary regions ($\rho = -0.034$ across 17 regions).

#### 2.7 Application to datasets without demographic information

Normorph conditions anomaly estimation on age and sex. For BraTS2021 and ATLAS-R3, these variables were unavailable. We therefore evaluated each scan under 18 demographic conditions, comprising both sexes and ages from 6 to 86 years in 10-year increments. We held each scan and the trained model fixed and averaged the anomaly maps over all 18 conditions. Representative examples are shown in Supplementary Fig. 7.

#### 2.8 New-site adaptation

New-site adaptation was used to reduce spatial score biases shared across scans from the same target site without updating the trained model. Following the main-text notation, $q_{i,l}(v)$ denotes the channel-normalised local negative log-likelihood (NLL) contribution and $r_{i,l}(v) = [q_{i,l}(v) - \mu_l(v)] / \max\{\sigma_l(v), 10^{-3}\}$ is its source-standardised score before positive rectification. The mean $\mu_l(v)$ and standard deviation $\sigma_l(v)$ were estimated from source-validation scans and held fixed. Here, $i$ indexes scans, $l$ indexes representation levels, and $v$ denotes a location on the level-$l$ grid.

For each reference scan $j$, we averaged the standardised score maps at level $l$ across the evaluated demographic conditions (18 at SOOP) to obtain $\bar{r}_{j,l}$. For a target-site reference set $\mathcal{C}$, the shared spatial bias map at level $l$ was estimated as

$$B_l(v) = \frac{\alpha}{|\mathcal{C}|} \sum_{j \in \mathcal{C}} \mathcal{S}_l[\bar{r}_{j,l}](v), \tag{5}$$

where $\alpha \in [0, 1]$ is the shrinkage factor controlling the fraction of the estimated spatial bias subtracted. The operator $\mathcal{S}_l$ denotes mask-normalised Gaussian smoothing with a standard deviation of one voxel on the level-$l$ grid, restricted to the rough-template foreground.

For an evaluation scan $i$ under demographic condition $c$, let $r_{i,l,c}(v)$ denote its standardised score. The same $B_l$ was subtracted under every condition:

$$r_{i,l,c}^{\text{adp}}(v) = r_{i,l,c}(v) - B_l(v). \tag{6}$$

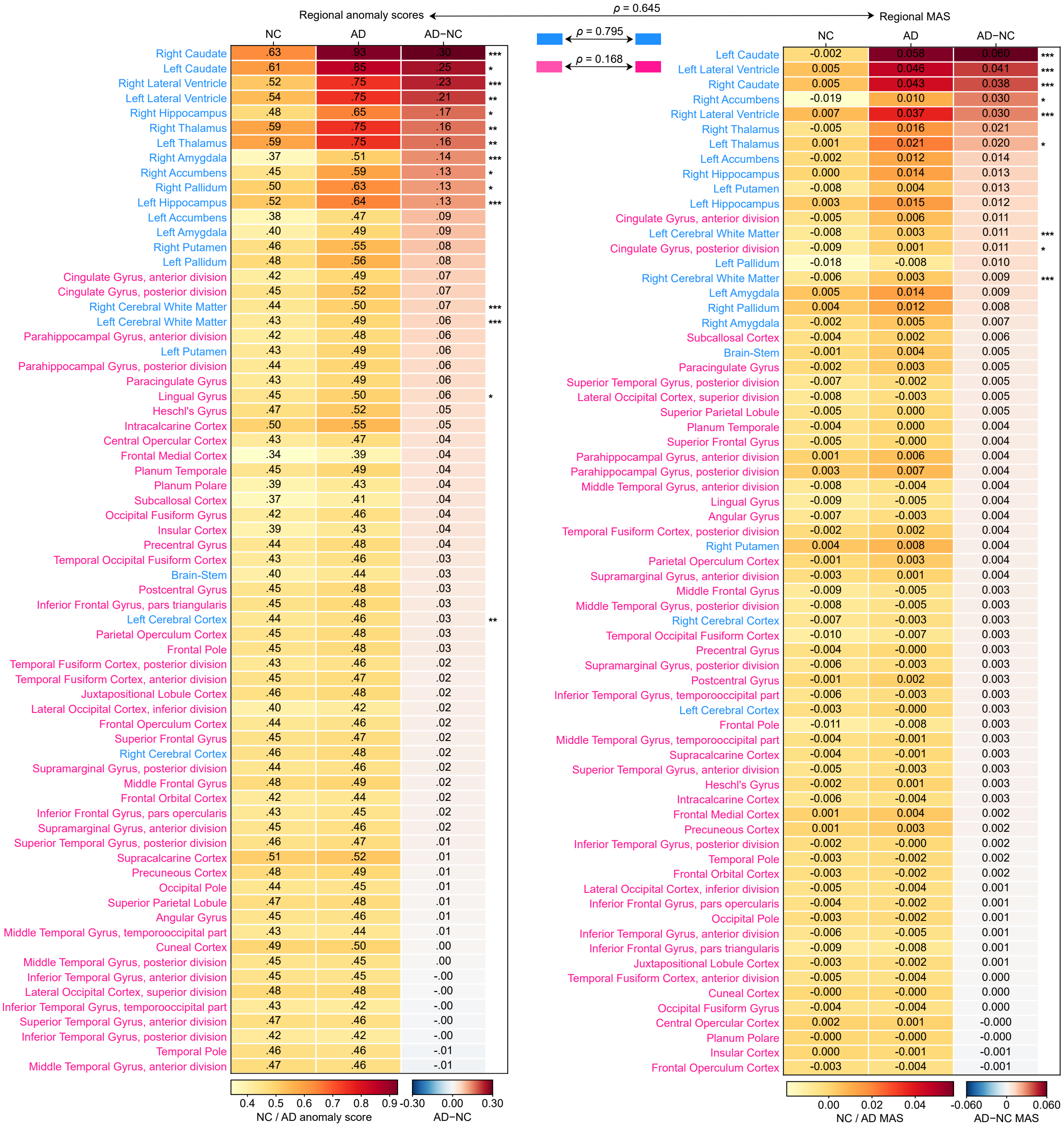



| | NC | AD | AD−NC | |
|---|---|---|---|---|
| Right Caudate | .63 | .93 | .30 | *** |
| Left Caudate | .61 | .85 | .25 | * |
| Right Lateral Ventricle | .52 | .75 | .23 | *** |
| Left Lateral Ventricle | .54 | .75 | .21 | ** |
| Right Hippocampus | .48 | .65 | .17 | * |
| Right Thalamus | .59 | .75 | .16 | ** |
| Left Thalamus | .59 | .75 | .16 | ** |
| Right Amygdala | .37 | .51 | .14 | *** |
| Right Accumbens | .45 | .59 | .13 | * |
| Right Pallidum | .50 | .63 | .13 | * |
| Left Hippocampus | .52 | .64 | .13 | *** |
| Left Accumbens | .38 | .47 | .09 | |
| Left Amygdala | .40 | .49 | .09 | |
| Right Putamen | .46 | .55 | .08 | |
| Left Pallidum | .48 | .56 | .08 | |
| Cingulate Gyrus, anterior division | .42 | .49 | .07 | |
| Cingulate Gyrus, posterior division | .45 | .52 | .07 | |
| Right Cerebral White Matter | .44 | .50 | .07 | *** |
| Left Cerebral White Matter | .43 | .49 | .06 | *** |
| Parahippocampal Gyrus, anterior division | .42 | .48 | .06 | |
| Left Putamen | .43 | .49 | .06 | |
| Parahippocampal Gyrus, posterior division | .44 | .49 | .06 | |
| Paracingulate Gyrus | .43 | .49 | .06 | |
| Lingual Gyrus | .45 | .50 | .06 | * |
| Heschl's Gyrus | .47 | .52 | .05 | |
| Intracalcarine Cortex | .50 | .55 | .05 | |
| Central Opercular Cortex | .43 | .47 | .04 | |
| Frontal Medial Cortex | .34 | .39 | .04 | |
| Planum Temporale | .45 | .49 | .04 | |
| Planum Polare | .39 | .43 | .04 | |
| Subcallosal Cortex | .37 | .41 | .04 | |
| Occipital Fusiform Gyrus | .42 | .46 | .04 | |
| Insular Cortex | .39 | .43 | .04 | |
| Precentral Gyrus | .44 | .48 | .04 | |
| Temporal Occipital Fusiform Cortex | .43 | .46 | .03 | |
| Brain-Stem | .40 | .44 | .03 | |
| Postcentral Gyrus | .45 | .48 | .03 | |
| Inferior Frontal Gyrus, pars triangularis | .45 | .48 | .03 | |
| Left Cerebral Cortex | .44 | .46 | .03 | ** |
| Parietal Operculum Cortex | .45 | .48 | .03 | |
| Frontal Pole | .45 | .48 | .03 | |
| Temporal Fusiform Cortex, posterior division | .43 | .46 | .02 | |
| Temporal Fusiform Cortex, anterior division | .45 | .47 | .02 | |
| Juxtapositional Lobule Cortex | .46 | .48 | .02 | |
| Lateral Occipital Cortex, inferior division | .40 | .42 | .02 | |
| Frontal Operculum Cortex | .44 | .46 | .02 | |
| Superior Frontal Gyrus | .45 | .47 | .02 | |
| Right Cerebral Cortex | .46 | .48 | .02 | |
| Supramarginal Gyrus, posterior division | .44 | .46 | .02 | |
| Middle Frontal Gyrus | .48 | .49 | .02 | |
| Frontal Orbital Cortex | .42 | .44 | .02 | |
| Inferior Frontal Gyrus, pars opercularis | .43 | .45 | .02 | |
| Supramarginal Gyrus, anterior division | .45 | .46 | .02 | |
| Superior Temporal Gyrus, posterior division | .46 | .47 | .01 | |
| Supracalcarine Cortex | .51 | .52 | .01 | |
| Precuneous Cortex | .48 | .49 | .01 | |
| Occipital Pole | .44 | .45 | .01 | |
| Superior Parietal Lobule | .47 | .48 | .01 | |
| Angular Gyrus | .45 | .46 | .01 | |
| Middle Temporal Gyrus, temporooccipital part | .43 | .44 | .01 | |
| Cuneal Cortex | .49 | .50 | .00 | |
| Middle Temporal Gyrus, posterior division | .45 | .45 | .00 | |
| Inferior Temporal Gyrus, anterior division | .45 | .45 | -.00 | |
| Lateral Occipital Cortex, superior division | .48 | .48 | -.00 | |
| Inferior Temporal Gyrus, temporooccipital part | .43 | .42 | -.00 | |
| Superior Temporal Gyrus, anterior division | .47 | .46 | -.00 | |
| Inferior Temporal Gyrus, posterior division | .42 | .42 | -.00 | |
| Temporal Pole | .46 | .46 | -.01 | |
| Middle Temporal Gyrus, anterior division | .47 | .46 | -.01 | |

| | NC | AD | AD−NC | |
|---|---|---|---|---|
| Left Caudate | -0.002 | 0.058 | 0.060 | *** |
| Left Lateral Ventricle | 0.005 | 0.046 | 0.041 | *** |
| Right Caudate | 0.005 | 0.043 | 0.038 | *** |
| Right Accumbens | -0.019 | 0.010 | 0.030 | * |
| Right Lateral Ventricle | 0.007 | 0.037 | 0.030 | *** |
| Right Thalamus | -0.005 | 0.016 | 0.021 | |
| Left Thalamus | 0.001 | 0.021 | 0.020 | * |
| Left Accumbens | -0.002 | 0.012 | 0.014 | |
| Right Hippocampus | 0.000 | 0.014 | 0.013 | |
| Left Putamen | -0.008 | 0.004 | 0.013 | |
| Left Hippocampus | 0.003 | 0.015 | 0.012 | |
| Cingulate Gyrus, anterior division | -0.005 | 0.006 | 0.011 | |
| Left Cerebral White Matter | -0.008 | 0.003 | 0.011 | *** |
| Cingulate Gyrus, posterior division | -0.009 | 0.001 | 0.011 | * |
| Left Pallidum | -0.018 | -0.008 | 0.010 | |
| Right Cerebral White Matter | -0.006 | 0.003 | 0.009 | *** |
| Left Amygdala | 0.005 | 0.014 | 0.009 | |
| Right Pallidum | 0.004 | 0.012 | 0.008 | |
| Right Amygdala | -0.002 | 0.005 | 0.007 | |
| Subcallosal Cortex | -0.004 | 0.002 | 0.006 | |
| Brain-Stem | -0.001 | 0.004 | 0.005 | |
| Paracingulate Gyrus | -0.002 | 0.003 | 0.005 | |
| Superior Temporal Gyrus, posterior division | -0.007 | -0.002 | 0.005 | |
| Lateral Occipital Cortex, superior division | -0.008 | -0.003 | 0.005 | |
| Superior Parietal Lobule | -0.005 | 0.000 | 0.005 | |
| Planum Temporale | -0.004 | 0.000 | 0.004 | |
| Superior Frontal Gyrus | -0.005 | -0.000 | 0.004 | |
| Parahippocampal Gyrus, anterior division | 0.001 | 0.006 | 0.004 | |
| Parahippocampal Gyrus, posterior division | 0.003 | 0.007 | 0.004 | |
| Middle Temporal Gyrus, anterior division | -0.008 | -0.004 | 0.004 | |
| Lingual Gyrus | -0.009 | -0.005 | 0.004 | |
| Angular Gyrus | -0.007 | -0.003 | 0.004 | |
| Temporal Fusiform Cortex, posterior division | -0.002 | 0.002 | 0.004 | |
| Right Putamen | 0.004 | 0.008 | 0.004 | |
| Parietal Operculum Cortex | -0.001 | 0.003 | 0.004 | |
| Supramarginal Gyrus, anterior division | -0.003 | 0.001 | 0.004 | |
| Middle Frontal Gyrus | -0.009 | -0.005 | 0.003 | |
| Middle Temporal Gyrus, posterior division | -0.008 | -0.005 | 0.003 | |
| Right Cerebral Cortex | -0.007 | -0.003 | 0.003 | |
| Temporal Occipital Fusiform Cortex | -0.010 | -0.007 | 0.003 | |
| Precentral Gyrus | -0.004 | -0.000 | 0.003 | |
| Supramarginal Gyrus, posterior division | -0.006 | -0.003 | 0.003 | |
| Postcentral Gyrus | -0.001 | 0.002 | 0.003 | |
| Inferior Temporal Gyrus, temporooccipital part | -0.006 | -0.003 | 0.003 | |
| Left Cerebral Cortex | -0.003 | -0.000 | 0.003 | |
| Frontal Pole | -0.011 | -0.008 | 0.003 | |
| Middle Temporal Gyrus, temporooccipital part | -0.004 | -0.001 | 0.003 | |
| Supracalcarine Cortex | -0.004 | -0.001 | 0.003 | |
| Superior Temporal Gyrus, anterior division | -0.005 | -0.003 | 0.003 | |
| Heschl's Gyrus | -0.002 | 0.001 | 0.003 | |
| Intracalcarine Cortex | -0.006 | -0.004 | 0.003 | |
| Frontal Medial Cortex | 0.001 | 0.004 | 0.002 | |
| Precuneous Cortex | 0.001 | 0.003 | 0.002 | |
| Inferior Temporal Gyrus, posterior division | -0.002 | -0.000 | 0.002 | |
| Temporal Pole | -0.003 | -0.002 | 0.002 | |
| Frontal Orbital Cortex | -0.003 | -0.002 | 0.002 | |
| Lateral Occipital Cortex, inferior division | -0.005 | -0.004 | 0.001 | |
| Inferior Frontal Gyrus, pars opercularis | -0.004 | -0.002 | 0.001 | |
| Occipital Pole | -0.003 | -0.002 | 0.001 | |
| Inferior Temporal Gyrus, anterior division | -0.006 | -0.005 | 0.001 | |
| Inferior Frontal Gyrus, pars triangularis | -0.009 | -0.008 | 0.001 | |
| Juxtapositional Lobule Cortex | -0.003 | -0.002 | 0.001 | |
| Temporal Fusiform Cortex, anterior division | -0.005 | -0.004 | 0.000 | |
| Cuneal Cortex | -0.000 | -0.000 | 0.000 | |
| Occipital Fusiform Gyrus | -0.004 | -0.004 | 0.000 | |
| Central Opercular Cortex | 0.002 | 0.001 | -0.000 | |
| Planum Polare | -0.000 | -0.000 | -0.000 | |
| Insular Cortex | 0.000 | -0.001 | -0.001 | |
| Frontal Operculum Cortex | -0.003 | -0.004 | -0.001 | |

Supplementary Figure 5: **Regional anomaly scores and MAS across 69 brain regions in AD.** Mean regional anomaly scores (left) and morphological ageing scores (MAS, right) for normal controls (NC) and participants with Alzheimer's disease (AD), together with their AD–NC differences. Regions are ranked separately by decreasing AD–NC difference for each measure. Region labels are coloured by atlas type (blue, subcortical; pink, cortical). Stars indicate AD–NC differences ($^{*}P < 0.05$, $^{**}P < 0.01$, $^{***}P < 0.001$); no star indicates no significant difference.

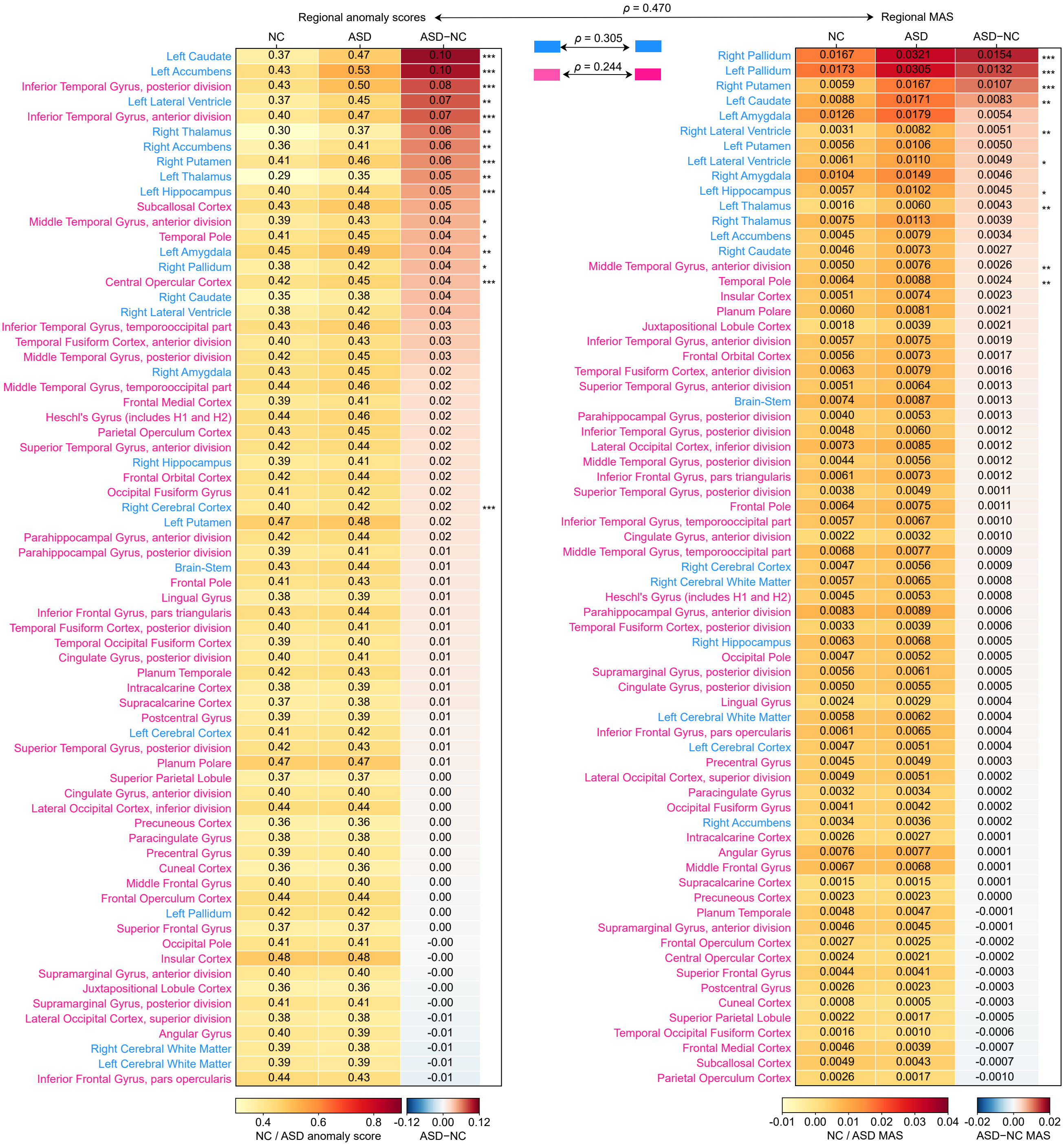



Regional anomaly scores

| | NC | ASD | ASD−NC | |
|---|---|---|---|---|
| Left Caudate | 0.37 | 0.47 | 0.10 | *** |
| Left Accumbens | 0.43 | 0.53 | 0.10 | *** |
| Inferior Temporal Gyrus, posterior division | 0.43 | 0.50 | 0.08 | *** |
| Left Lateral Ventricle | 0.37 | 0.45 | 0.07 | ** |
| Inferior Temporal Gyrus, anterior division | 0.40 | 0.47 | 0.07 | *** |
| Right Thalamus | 0.30 | 0.37 | 0.06 | ** |
| Right Accumbens | 0.36 | 0.41 | 0.06 | ** |
| Right Putamen | 0.41 | 0.46 | 0.06 | *** |
| Left Thalamus | 0.29 | 0.35 | 0.05 | ** |
| Left Hippocampus | 0.40 | 0.44 | 0.05 | *** |
| Subcallosal Cortex | 0.43 | 0.48 | 0.05 | |
| Middle Temporal Gyrus, anterior division | 0.39 | 0.43 | 0.04 | * |
| Temporal Pole | 0.41 | 0.45 | 0.04 | * |
| Left Amygdala | 0.45 | 0.49 | 0.04 | ** |
| Right Pallidum | 0.38 | 0.42 | 0.04 | * |
| Central Opercular Cortex | 0.42 | 0.45 | 0.04 | *** |
| Right Caudate | 0.35 | 0.38 | 0.04 | |
| Right Lateral Ventricle | 0.38 | 0.42 | 0.04 | |
| Inferior Temporal Gyrus, temporooccipital part | 0.43 | 0.46 | 0.03 | |
| Temporal Fusiform Cortex, anterior division | 0.40 | 0.43 | 0.03 | |
| Middle Temporal Gyrus, posterior division | 0.42 | 0.45 | 0.03 | |
| Right Amygdala | 0.43 | 0.45 | 0.02 | |
| Middle Temporal Gyrus, temporooccipital part | 0.44 | 0.46 | 0.02 | |
| Frontal Medial Cortex | 0.39 | 0.41 | 0.02 | |
| Heschl's Gyrus (includes H1 and H2) | 0.44 | 0.46 | 0.02 | |
| Parietal Operculum Cortex | 0.43 | 0.45 | 0.02 | |
| Superior Temporal Gyrus, anterior division | 0.42 | 0.44 | 0.02 | |
| Right Hippocampus | 0.39 | 0.41 | 0.02 | |
| Frontal Orbital Cortex | 0.42 | 0.44 | 0.02 | |
| Occipital Fusiform Gyrus | 0.41 | 0.42 | 0.02 | |
| Right Cerebral Cortex | 0.40 | 0.42 | 0.02 | *** |
| Left Putamen | 0.47 | 0.48 | 0.02 | |
| Parahippocampal Gyrus, anterior division | 0.42 | 0.44 | 0.02 | |
| Parahippocampal Gyrus, posterior division | 0.39 | 0.41 | 0.01 | |
| Brain-Stem | 0.43 | 0.44 | 0.01 | |
| Frontal Pole | 0.41 | 0.43 | 0.01 | |
| Lingual Gyrus | 0.38 | 0.39 | 0.01 | |
| Inferior Frontal Gyrus, pars triangularis | 0.43 | 0.44 | 0.01 | |
| Temporal Fusiform Cortex, posterior division | 0.40 | 0.41 | 0.01 | |
| Temporal Occipital Fusiform Cortex | 0.39 | 0.40 | 0.01 | |
| Cingulate Gyrus, posterior division | 0.40 | 0.41 | 0.01 | |
| Planum Temporale | 0.42 | 0.43 | 0.01 | |
| Intracalcarine Cortex | 0.38 | 0.39 | 0.01 | |
| Supracalcarine Cortex | 0.37 | 0.38 | 0.01 | |
| Postcentral Gyrus | 0.39 | 0.39 | 0.01 | |
| Left Cerebral Cortex | 0.41 | 0.42 | 0.01 | |
| Superior Temporal Gyrus, posterior division | 0.42 | 0.43 | 0.01 | |
| Planum Polare | 0.47 | 0.47 | 0.01 | |
| Superior Parietal Lobule | 0.37 | 0.37 | 0.00 | |
| Cingulate Gyrus, anterior division | 0.40 | 0.40 | 0.00 | |
| Lateral Occipital Cortex, inferior division | 0.44 | 0.44 | 0.00 | |
| Precuneous Cortex | 0.36 | 0.36 | 0.00 | |
| Paracingulate Gyrus | 0.38 | 0.38 | 0.00 | |
| Precentral Gyrus | 0.39 | 0.40 | 0.00 | |
| Cuneal Cortex | 0.36 | 0.36 | 0.00 | |
| Middle Frontal Gyrus | 0.40 | 0.40 | 0.00 | |
| Frontal Operculum Cortex | 0.44 | 0.44 | 0.00 | |
| Left Pallidum | 0.42 | 0.42 | 0.00 | |
| Superior Frontal Gyrus | 0.37 | 0.37 | 0.00 | |
| Occipital Pole | 0.41 | 0.41 | -0.00 | |
| Insular Cortex | 0.48 | 0.48 | -0.00 | |
| Supramarginal Gyrus, anterior division | 0.40 | 0.40 | -0.00 | |
| Juxtapositional Lobule Cortex | 0.36 | 0.36 | -0.00 | |
| Supramarginal Gyrus, posterior division | 0.41 | 0.41 | -0.00 | |
| Lateral Occipital Cortex, superior division | 0.38 | 0.38 | -0.01 | |
| Angular Gyrus | 0.40 | 0.39 | -0.01 | |
| Right Cerebral White Matter | 0.39 | 0.38 | -0.01 | |
| Left Cerebral White Matter | 0.39 | 0.39 | -0.01 | |
| Inferior Frontal Gyrus, pars opercularis | 0.44 | 0.43 | -0.01 | |



Regional MAS

| | NC | ASD | ASD−NC | |
|---|---|---|---|---|
| Right Pallidum | 0.0167 | 0.0321 | 0.0154 | *** |
| Left Pallidum | 0.0173 | 0.0305 | 0.0132 | *** |
| Right Putamen | 0.0059 | 0.0167 | 0.0107 | *** |
| Left Caudate | 0.0088 | 0.0171 | 0.0083 | ** |
| Left Amygdala | 0.0126 | 0.0179 | 0.0054 | |
| Right Lateral Ventricle | 0.0031 | 0.0082 | 0.0051 | ** |
| Left Putamen | 0.0056 | 0.0106 | 0.0050 | |
| Left Lateral Ventricle | 0.0061 | 0.0110 | 0.0049 | * |
| Right Amygdala | 0.0104 | 0.0149 | 0.0046 | |
| Left Hippocampus | 0.0057 | 0.0102 | 0.0045 | * |
| Left Thalamus | 0.0016 | 0.0060 | 0.0043 | ** |
| Right Thalamus | 0.0075 | 0.0113 | 0.0039 | |
| Left Accumbens | 0.0045 | 0.0079 | 0.0034 | |
| Right Caudate | 0.0046 | 0.0073 | 0.0027 | |
| Middle Temporal Gyrus, anterior division | 0.0050 | 0.0076 | 0.0026 | ** |
| Temporal Pole | 0.0064 | 0.0088 | 0.0024 | ** |
| Insular Cortex | 0.0051 | 0.0074 | 0.0023 | |
| Planum Polare | 0.0060 | 0.0081 | 0.0021 | |
| Juxtapositional Lobule Cortex | 0.0018 | 0.0039 | 0.0021 | |
| Inferior Temporal Gyrus, anterior division | 0.0057 | 0.0075 | 0.0019 | |
| Frontal Orbital Cortex | 0.0056 | 0.0073 | 0.0017 | |
| Temporal Fusiform Cortex, anterior division | 0.0063 | 0.0079 | 0.0016 | |
| Superior Temporal Gyrus, anterior division | 0.0051 | 0.0064 | 0.0013 | |
| Brain-Stem | 0.0074 | 0.0087 | 0.0013 | |
| Parahippocampal Gyrus, posterior division | 0.0040 | 0.0053 | 0.0013 | |
| Inferior Temporal Gyrus, posterior division | 0.0048 | 0.0060 | 0.0012 | |
| Lateral Occipital Cortex, inferior division | 0.0073 | 0.0085 | 0.0012 | |
| Middle Temporal Gyrus, posterior division | 0.0044 | 0.0056 | 0.0012 | |
| Inferior Frontal Gyrus, pars triangularis | 0.0061 | 0.0073 | 0.0012 | |
| Superior Temporal Gyrus, posterior division | 0.0038 | 0.0049 | 0.0011 | |
| Frontal Pole | 0.0064 | 0.0075 | 0.0011 | |
| Inferior Temporal Gyrus, temporooccipital part | 0.0057 | 0.0067 | 0.0010 | |
| Cingulate Gyrus, anterior division | 0.0022 | 0.0032 | 0.0010 | |
| Middle Temporal Gyrus, temporooccipital part | 0.0068 | 0.0077 | 0.0009 | |
| Right Cerebral Cortex | 0.0047 | 0.0056 | 0.0009 | |
| Right Cerebral White Matter | 0.0057 | 0.0065 | 0.0008 | |
| Heschl's Gyrus (includes H1 and H2) | 0.0045 | 0.0053 | 0.0008 | |
| Parahippocampal Gyrus, anterior division | 0.0083 | 0.0089 | 0.0006 | |
| Temporal Fusiform Cortex, posterior division | 0.0033 | 0.0039 | 0.0006 | |
| Right Hippocampus | 0.0063 | 0.0068 | 0.0005 | |
| Occipital Pole | 0.0047 | 0.0052 | 0.0005 | |
| Supramarginal Gyrus, posterior division | 0.0056 | 0.0061 | 0.0005 | |
| Cingulate Gyrus, posterior division | 0.0050 | 0.0055 | 0.0005 | |
| Lingual Gyrus | 0.0024 | 0.0029 | 0.0004 | |
| Left Cerebral White Matter | 0.0058 | 0.0062 | 0.0004 | |
| Inferior Frontal Gyrus, pars opercularis | 0.0061 | 0.0065 | 0.0004 | |
| Left Cerebral Cortex | 0.0047 | 0.0051 | 0.0004 | |
| Precentral Gyrus | 0.0045 | 0.0049 | 0.0003 | |
| Lateral Occipital Cortex, superior division | 0.0049 | 0.0051 | 0.0002 | |
| Paracingulate Gyrus | 0.0032 | 0.0034 | 0.0002 | |
| Occipital Fusiform Gyrus | 0.0041 | 0.0042 | 0.0002 | |
| Right Accumbens | 0.0034 | 0.0036 | 0.0002 | |
| Intracalcarine Cortex | 0.0026 | 0.0027 | 0.0001 | |
| Angular Gyrus | 0.0076 | 0.0077 | 0.0001 | |
| Middle Frontal Gyrus | 0.0067 | 0.0068 | 0.0001 | |
| Supracalcarine Cortex | 0.0015 | 0.0015 | 0.0001 | |
| Precuneous Cortex | 0.0023 | 0.0023 | 0.0000 | |
| Planum Temporale | 0.0048 | 0.0047 | -0.0001 | |
| Supramarginal Gyrus, anterior division | 0.0046 | 0.0045 | -0.0001 | |
| Frontal Operculum Cortex | 0.0027 | 0.0025 | -0.0002 | |
| Central Opercular Cortex | 0.0024 | 0.0021 | -0.0002 | |
| Superior Frontal Gyrus | 0.0044 | 0.0041 | -0.0003 | |
| Postcentral Gyrus | 0.0026 | 0.0023 | -0.0003 | |
| Cuneal Cortex | 0.0008 | 0.0005 | -0.0003 | |
| Superior Parietal Lobule | 0.0022 | 0.0017 | -0.0005 | |
| Temporal Occipital Fusiform Cortex | 0.0016 | 0.0010 | -0.0006 | |
| Frontal Medial Cortex | 0.0046 | 0.0039 | -0.0007 | |
| Subcallosal Cortex | 0.0049 | 0.0043 | -0.0007 | |
| Parietal Operculum Cortex | 0.0026 | 0.0017 | -0.0010 | |



Supplementary Figure 6: **Regional anomaly scores and MAS across 69 brain regions in ASD.** Mean regional anomaly scores (left) and morphological ageing scores (MAS, right) for normal controls (NC) and participants with autism spectrum disorder (ASD), together with their ASD–NC differences. Regions are ranked separately by decreasing ASD–NC difference for each measure. Region labels are coloured by atlas type (blue, subcortical; pink, cortical). Stars indicate ASD–NC differences ($^{*}P < 0.05$, $^{**}P < 0.01$, $^{***}P < 0.001$); no star indicates no significant difference.

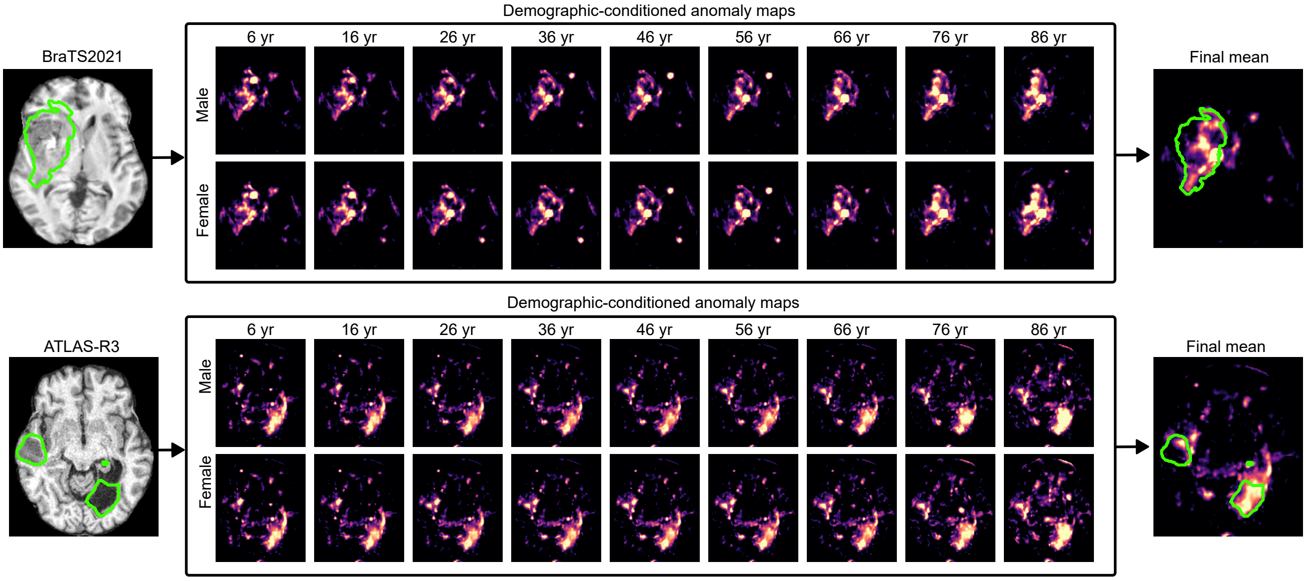


Supplementary Figure 7: **Demographic-condition averaging for datasets without age and sex information.** For BraTS2021 and ATLAS-R3 scans, subject age and sex were unavailable. Each scan was therefore evaluated under 18 demographic conditions, comprising both sexes and ages from 6 to 86 years in 10-year increments. This produced a set of demographically conditioned anomaly maps, which were averaged to obtain the final anomaly map. Examples are shown for one BraTS2021 glioma scan and one ATLAS-R3 stroke scan. Green contours indicate lesion masks.

For each condition, the corrected maps were rectified, upsampled, restricted to the corresponding foreground and averaged across levels. When age and sex were unavailable, the resulting 18 anomaly maps were averaged to obtain the final adapted map. Source-validation calibration statistics and the segmentation threshold remained unchanged. We used $\alpha = 0.5$ for the SOOP experiment.

#### 2.9 Implementation of comparison methods

**MorphAEus.** MorphAEus was implemented following the deformable autoencoder proposed by Bercea *et al.* [4]. The original architecture was adapted to three-dimensional MRI by replacing two-dimensional convolutional and deformation operations with their volumetric counterparts. The model generated a pseudo-healthy reconstruction and subsequently refined it using a learned dense deformation field. The original reconstruction and deformation objectives were retained, and the absolute difference between the input image and the deformed reconstruction was used as the voxel-wise anomaly map. Reference implementation: https://github.com/ci-ber/MorphAEus.

**LTM.** The latent transformer model (LTM) was adapted from Graham *et al.* [5]. A three-dimensional vector-quantised autoencoder represented each MRI volume as a sequence of discrete latent tokens, using a codebook containing 512 entries. A transformer with eight layers, eight attention heads and a hidden dimension of 256 was trained to model the distribution of reference-cohort token sequences. During inference, unlikely tokens were replaced with transformer predictions and decoded to produce a pseudo-healthy image. To enable voxel-level anomaly localisation, the absolute difference between the observed image and the restored image was used as the anomaly map. Reference implementation: https://github.com/marksgraham/transformer-ood.

**AutoDDPM.** AutoDDPM was implemented according to the mask–stitch–resample framework proposed by Bercea *et al.* [6]. A three-dimensional denoising diffusion model was trained on MRI volumes from the reference cohort. During inference, an initial reconstruction was generated at diffusion timestep 100, and its residual was thresholded at the within-scan 95th percentile to obtain a coarse candidate mask. The mask was dilated by one voxel and used for diffusion-based inpainting. To reduce the computational cost of full-volume inference, one resampling iteration was used instead of the five iterations in the original implementation. The initial and inpainted reconstruction residuals were combined to produce the final anomaly map. Reference implementation: https://github.com/ci-ber/autoDDPM.

**GANomaly.** GANomaly was implemented following the original encoder–decoder–encoder architecture of Akcay *et al.* [7]. The convolutional networks were adapted to three-dimensional MRI while retaining the original adversarial learning strategy. The generator consisted of an encoder, a decoder and a second encoder that mapped the reconstructed image back into the latent space. A discriminator was jointly trained to distinguish observed reference-cohort images from reconstructed images. The generator objective combined adversarial feature-matching loss, image-space contextual loss and latent consistency loss, using the original relative weights of 1, 50 and 1, respectively. For voxel-wise localisation, the absolute reconstruction residual was used as the anomaly map, while the encoder discrepancy provided an image-level anomaly score. Reference implementation: https://github.com/samet-akcay/ganomaly.

**CRADL.** CRADL was implemented following the contrastive representation-based anomaly detection and localisation framework of Lüth *et al.* [8]. A three-dimensional encoder generated a 512-dimensional image representation, and a 256-dimensional projection head was used for contrastive training. The distribution of reference-cohort representations was subsequently estimated using a RealNVP normalising flow containing eight affine coupling layers with a hidden dimension of 1024. During inference, the representation negative log-likelihood was used as the image-level anomaly score. Voxel-wise localisation was obtained by backpropagating this score to the input image and taking the absolute input gradient. The resulting anomaly map was median- and Gaussian-filtered before evaluation.

**PostCVAE.** PostCVAE was implemented following the posterior-sampling conditional variational autoencoder (CVAE) for neuroimaging normative modelling proposed by Lawry Aguila *et al.* [9]. The original model operates on regional neuroimaging measurements; we adapted its encoder and decoder to process three-dimensional T1w MRI volumes. Age and binary sex were supplied as covariates to both networks. Because the original latent deviation score does not provide direct voxel-wise localisation, we used the squared reconstruction residual within the brain mask as the voxel-wise anomaly map. Reference implementation: https://github.com/alawryaguila/normativecVAE.

**PriorCVAE.** PriorCVAE used the same trained CVAE architecture as PostCVAE but followed the prior-sampling inference strategy proposed by Ho *et al.* [10]. The observed test image was not supplied to the encoder when constructing its normative prediction. Instead, 1,000 latent vectors were sampled from the standard normal prior and decoded conditional on age and sex. The predictive mean was calculated by averaging the decoder means, while the predictive variance combined the mean decoder variance and the between-sample variance according to the law of total variance. To accelerate inference, predictions were cached separately for binary sex and five-year age bins. The absolute voxel-wise predictive Z-score was used as the anomaly map. Reference implementation: https://github.com/maiho24/BrainNormativeCVAE.

#### 2.10 Statistical analysis

**Template and registration evaluations.** Paired comparisons were performed between the age-conditional template and three alternative templates (global, age-mismatched and ICBM152) under FireANTs, and between FireANTs and PRNet under the age-conditional template. Metrics were matched at their respective evaluation units—scan level for SSIM and $\|\text{Def}\|$, scan-pair level for Dice, and age-bin level for $\|\text{Mov.Def}\|$—and assessed using two-sided Wilcoxon signed-rank tests. For the template comparisons, Holm–Bonferroni correction was applied across the three pairwise contrasts separately for each metric, whereas no multiplicity adjustment was required for the single pairwise registration comparison per metric. Uncertainty of mean estimates was quantified using 95% percentile bootstrap CIs (10,000 resamples) at each metric's evaluation unit.

**Localisation performance comparisons.** We used two-sided Wilcoxon signed-rank tests, paired by scan, to compare localisation performance between Normorph and baseline methods or ablation variants, between fused and level-specific anomaly maps, and before and after site adaptation. When an experiment involved multiple comparisons, we applied Holm–Bonferroni correction separately to the set of comparisons for each metric (AUROC, recall and Dice).

**Diagnostic-group comparisons of whole-brain scores.** All models included sex and a cubic B-spline for age (four degrees of freedom). The multisite AD-spectrum anomaly-score models also included dataset, and the ASD models included ABIDE release. The AD–NC MAS comparison used ADNI alone. Diagnosis, sex, dataset and release were treated as categorical variables. AD-spectrum anomaly-score comparisons used separate linear mixed-effects models for each method, with participant-specific random intercepts to account for repeated scans. The three pairwise contrasts between NC, MCI and AD were evaluated using Wald tests, with Holm–Bonferroni correction within each method. ASD–NC comparisons of anomaly scores and MAS, and AD–NC comparisons of MAS, used ordinary least squares (OLS) regression with HC3 heteroscedasticity-robust standard errors. Holm–Bonferroni correction was applied across the two ASD whole-brain outcomes. No additional multiple-testing correction was applied to the single prespecified AD–NC whole-brain MAS comparison.

**Regional anomaly scores and MAS.** Regional anomaly scores and MAS were analysed separately for AD–NC and ASD–NC comparisons using OLS regression. Models adjusted for sex and age modelled using a cubic B-spline with four degrees of freedom. AD–NC regional analyses were restricted to ADNI, whereas ASD–NC models additionally adjusted for ABIDE release. Tests of the diagnosis coefficient used HC3 robust standard errors. Models were fitted separately for each of the 69 Harvard–Oxford regions. Holm–Bonferroni correction was applied across all 69 regions separately for each measure and diagnostic-group comparison.

**Longitudinal cognitive associations.** Associations between longitudinal changes in whole-brain anomaly scores and cognitive performance were evaluated at the participant level. The analysis included 246 ADNI test participants with repeated MRI scans and matched Mini-Mental State Examination (MMSE) and 13-item Alzheimer's Disease Assessment Scale–Cognitive Subscale (ADAS13) assessments, shared across methods. For each participant, annual rates of change in whole-brain anomaly scores, MMSE and ADAS13 were estimated by fitting linear trends against elapsed time since the first scan. MMSE slopes were sign-reversed so that positive values indicated cognitive deterioration, while positive ADAS13 slopes directly indicated worsening cognition. Anomaly-score slopes were divided by their across-participant standard deviation within each method. For each association, participants with either the cognitive or anomaly-score slope outside the 1st–99th percentile range were excluded, leaving 234 participants.

Spearman’s rank correlation was used to assess associations between individual anomaly-score slopes and changes in MMSE or ADAS13. Correlations were calculated independently for each method and cognitive outcome. The two corresponding $P$ values for MMSE and ADAS13 were corrected using the Holm–Bonferroni method within each method.

**Regional correspondence between anomaly scores and MAS.** Regional associations between anomaly-score and MAS differences were assessed separately for AD–NC and ASD–NC comparisons. For each comparison, the 12 regions with the largest positive differences in mean anomaly scores were selected. Group differences were calculated from the corresponding group means for each metric, and Spearman’s rank correlation was computed across the 12 pairs of regional differences. Supplementary Section 2.6 extended both comparisons to all 69 regions and to cortical and subcortical atlas regions separately. Subcortical analyses were repeated after excluding the four cerebral cortex and white-matter summary regions.

All tests were two-sided, with significance defined as $P < 0.05$. Holm–Bonferroni-adjusted $P$ values were used for the multiple-comparison families specified above.

### 3 Framework details

#### 3.1 Network architecture

The framework comprises an age- and sex-conditioned normative reference generator, a three-level PRNet, and three conditional normalising flows.

**Reference generator.** A four-layer multilayer perceptron maps the demographic condition $\mathbf{c}_i$ to a 128-dimensional embedding. This embedding modulates a learned 16-channel low-resolution feature volume through feature-wise linear modulation (FiLM). The modulated features are projected to 32 channels, processed by six FiLM residual blocks and upsampled to the image grid of $160 \times 160 \times 192$ voxels. A convolutional head maps the upsampled features to the single-channel residual prediction. Spectral normalisation is applied to the generator’s linear and convolutional layers. After adding the bounded residual to the rough template, we apply the rough-template foreground mask, defined by voxel intensities greater than $10^{-2}$.

**PRNet.** The shared feature-pyramid encoder uses channel dimensions $(8, 8, 16, 16, 16)$. The three registration blocks operate on grids of $20 \times 20 \times 24$, $40 \times 40 \times 48$ and $80 \times 80 \times 96$ voxels. Each block computes a local $3 \times 3 \times 3$ correlation volume between template and individual-image features. At the coarsest level, the correlation uses the encoded template features directly. At the two finer levels, it uses the template features warped by the preceding displacement field. The finest-level field is resampled from $80 \times 80 \times 96$ to the individual-image grid of $160 \times 160 \times 192$ voxels.

Supplementary Fig. 8a,b illustrates progressive registration to a control scan and to a scan with a synthetic local deformation. Coarse-to-fine refinement improves anatomical correspondence and reduces the absolute intensity differences between the warped reference and the target. In the perturbed example, the warped reference develops a local indentation towards the apparent tissue deficit. The example shows that successful registration can reproduce an abnormal configuration. The displayed intensity residuals illustrate the progression of alignment, while Normorph assesses how unusual the underlying matching features are under the learned healthy distribution.

**Normalising flow.** The ActNorm layer in each flow is initialised using the first training batch. The conditioning networks in the affine coupling blocks use 64 hidden channels, convolutional kernels of $3 \times 3 \times 3$, $1 \times 1 \times 1$ and $3 \times 3 \times 3$, and leaky rectified linear unit (LeakyReLU) activations. The predicted log-scales are bounded using $1.5 \tanh(\cdot)$. Parameter counts are reported in Supplementary Table 6.

We also used inverse-flow sampling as a qualitative generative check of the learned conditional feature distributions (Supplementary Fig. 8c–e). At each level $l$, we independently drew a latent tensor $Z_l$ with the shape of its eight-channel feature map. Each entry was sampled independently from a standard Gaussian distribution. The latent tensors were inverted under fixed age, sex and spatial conditions, with coarser latent tensors supplying the cross-scale context. The sampled features, $\widetilde{F}_l = f_{\theta_l}^{-1}(Z_l; H_l)$, were passed through the rectified linear unit (ReLU) activation and trained displacement-projection heads to obtain displacement updates. These were accumulated from coarse to fine by upsampling the preceding field, rescaling its displacement amplitudes and adding the current update. The final field was resampled to image resolution and used to warp the corresponding conditional template. All network parameters remained fixed. The illustrated samples preserved recognisable anatomical organisation with variation between samples, whereas directly sampling a Gaussian displacement field produced a markedly disorganised image.

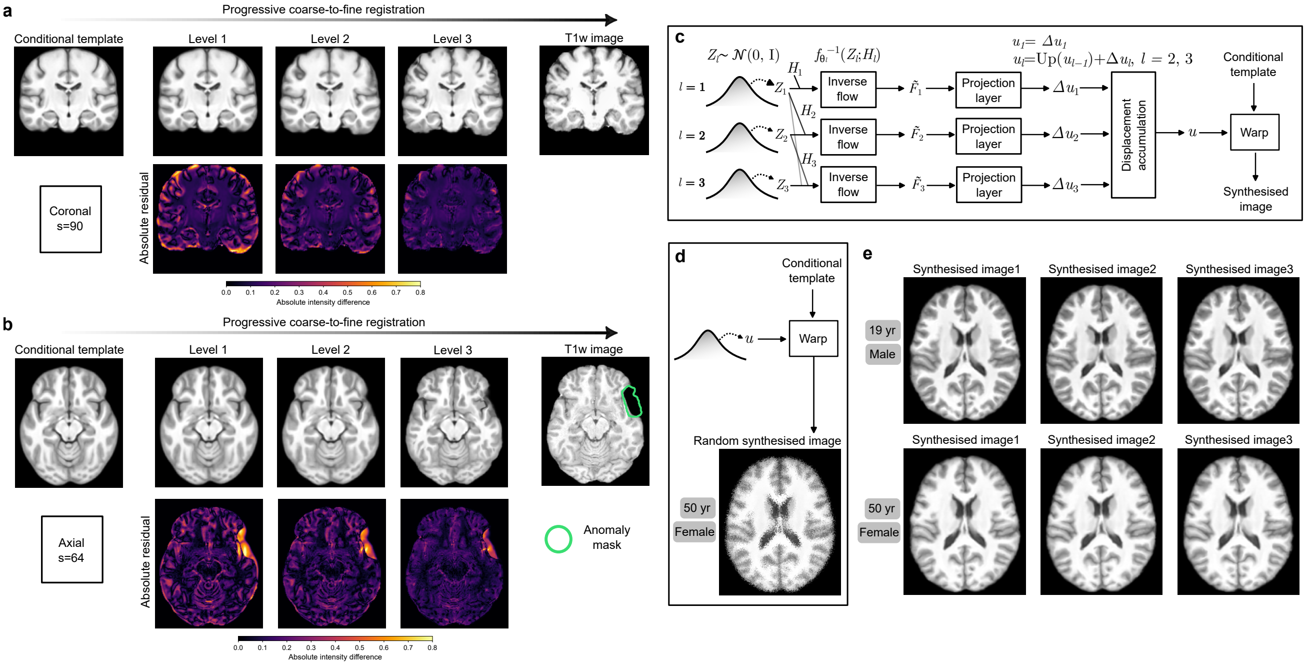



Supplementary Figure 8: **Progressive registration and conditional morphological sampling.** **a,b**, Conditional references warped through the three registration levels towards a T1-weighted (T1w) control scan (**a**) and a scan with a synthetic local deformation (**b**). Lower rows show absolute intensity differences between each warped reference and the target image. The green contour marks the synthetic abnormality; $s$ denotes the slice index. **c**, Conditional sampling through the trained inverse flows. Gaussian latent samples are transformed into morphological features, projected into displacement updates and accumulated across levels to warp the conditional template. $H_l$ denotes demographic, spatial and coarser-latent conditioning. Displacement upsampling includes amplitude rescaling. **d**, Direct Gaussian displacement sampling and the resulting warped template under the 50-year-old female condition. **e**, Three inverse-flow samples for each of two demographic conditions, a 19-year-old male and a 50-year-old female.

Supplementary Table 6: **Architecture and parameter counts of Normorph.** PRNet denotes the pyramid registration network. The discriminator is used only during conditional reference training and is excluded from the inference model.

| Component | Main configuration | Parameters | Inference |
| --- | --- | --- | --- |
| Conditional reference generator | 128-dimensional condition embedding; 32-channel residual backbone | 1,776,833 | Yes |
| PRNet | Three-level coarse-to-fine registration; channels $(8, 8, 16, 16, 16)$ | 103,113 | Yes |
| Conditional normalising flows | Three levels; eight coupling layers per level; 64 hidden channels | 1,304,448 | Yes |
| Projection PatchGAN discriminator | Base width 32; age and sex projection | 1,606,913 | No |
| Inference model | Reference generator + PRNet + normalising flows | 3,184,394 | Yes |

#### 3.2 Training details

Training was performed in two consecutive stages on one NVIDIA RTX A6000 graphics processing unit (GPU). In the first stage, the conditional reference generator, PRNet, and projection PatchGAN discriminator were jointly optimised for approximately 27 h. A rough template was initialised by averaging 100 randomly selected reference-cohort training scans. The reference generator and PRNet, together with the discriminator, were optimised using Adam with learning rates of $2 \times 10^{-4}$, a weight decay of $10^{-5}$, and a batch size of one. Automatic mixed precision was enabled. In both training stages, scans were sampled with replacement using inverse-frequency weights across 5-year age bins.

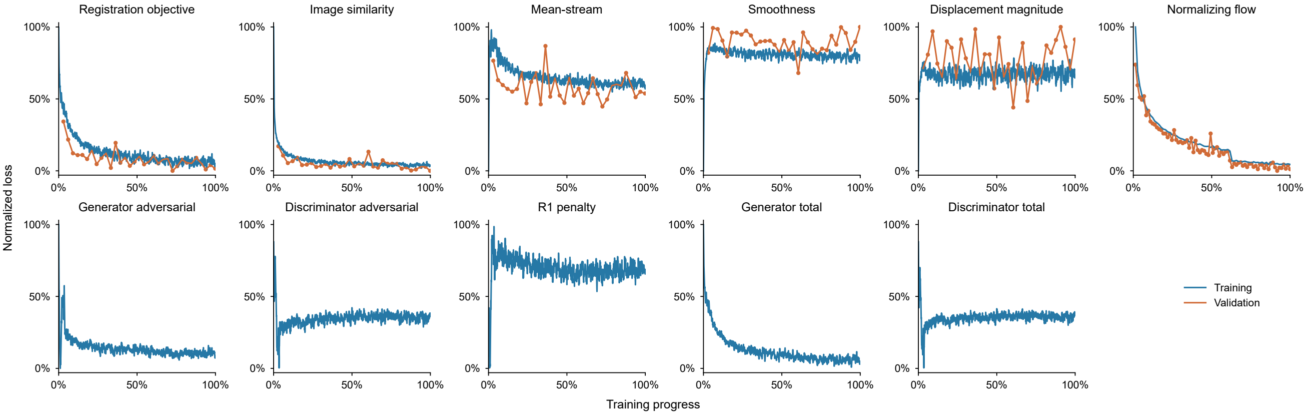


Supplementary Figure 9: **Training and validation loss trajectories of Normorph.** In each panel, the maximum loss across all plotted curves is set to 100%. During the first stage, the morphology-learning objective combines the normalised cross-correlation (NCC) image-similarity term ($\mathcal{L}_{\text{NCC}}$), centrality ($\mathcal{L}_{\text{cen}}$), smoothness ($\mathcal{L}_{\text{sm}}$), displacement-magnitude ($\mathcal{L}_{\text{mag}}$), and adversarial ($\mathcal{L}_{\text{adv}}$) terms. The registration objective shown in the figure denotes the combined non-adversarial registration terms. Mean-stream corresponds to the centrality term $\mathcal{L}_{\text{cen}}$. Generator total denotes the complete morphology-learning objective. Discriminator adversarial and the R1 penalty are the two components of discriminator optimisation, and discriminator total denotes their combined objective. Normalising flow shows the level-balanced negative log-likelihood optimised during the second training stage.

The morphology-learning objective comprised image similarity ($\mathcal{L}_{\text{NCC}}$), centrality ($\mathcal{L}_{\text{cen}}$), smoothness ($\mathcal{L}_{\text{sm}}$), displacement magnitude ($\mathcal{L}_{\text{mag}}$), and adversarial ($\mathcal{L}_{\text{adv}}$) terms. The local NCC between the warped reference and the individual image was calculated at full resolution in $9 \times 9 \times 9$-voxel windows. The centrality loss penalised the age- and sex-conditioned mean displacement, estimated from a running history of up to 100 fields per sex using age-kernel weights corrected for the training age distribution. The smoothness and magnitude terms penalised squared spatial finite differences and squared displacement amplitudes. The centrality, smoothness and magnitude terms were computed from the half-resolution displacement fields ($80 \times 80 \times 96$ voxels) at the finest pyramid level. The loss weights were $\lambda_{\text{sim}} = \lambda_{\text{cen}} = \lambda_{\text{sm}} = 1$, $\lambda_{\text{mag}} = 0.01$ and $\lambda_{\text{adv}} = 0.1$, as in the main-text objective $\mathcal{L}_{\text{morph}}$. The discriminator was trained using the least-squares adversarial objective with an R1 coefficient of $2 \times 10^{-3}$, multiplying one-half the mean squared real-input gradient norm. Training dynamics of these components are shown in Supplementary Fig. 9.

In the second stage, the reference generator and PRNet were frozen, and the conditional normalising flows were optimised using the level-balanced NLL objective $\mathcal{L}_{\text{norm}}$. Local channel-normalised NLL contributions were averaged within each level, then across the three levels and training scans. Adam was used with a learning rate of $10^{-4}$ and a weight decay of $10^{-5}$. Model selection was based on the mean validation negative log-likelihood. Normalising-flow training required approximately 8 h, resulting in a total training time of approximately 35 h.

### References


[1] Vitjan Zavrtanik, Matej Kristan, and Danijel Skočaj. Dræm–a discriminatively trained reconstruction embedding for surface anomaly detection. In *2021 IEEE/CVF International Conference on Computer Vision (ICCV)*, pages 8310–8319. IEEE, 2021.

[2] Chun-Liang Li, Kihyuk Sohn, Jinsung Yoon, and Tomas Pfister. Cutpaste: Self-supervised learning for anomaly detection and localization. In *2021 IEEE/CVF conference on computer vision and pattern recognition (CVPR)*, pages 9659–9669. IEEE, 2021.

[3] NH Stricker, Y-L Chang, C Fennema-Notestine, L Delano-Wood, DP Salmon, MW Bondi, AM Dale, and Alzheimer's Disease Neuroimaging Initiative. Distinct profiles of brain and cognitive changes in the very old with alzheimer disease. *Neurology*, 77(8):713–721, 2011.

[4] Cosmin I Bercea, Daniel Rueckert, and Julia A Schnabel. What do aes learn? challenging common assumptions in unsupervised anomaly detection. In *International Conference on Medical Image Computing and Computer-Assisted Intervention*, pages 304–314. Springer, 2023.

[5] Mark S Graham, Petru-Daniel Tudosiu, Paul Wright, Walter Hugo Lopez Pinaya, Petteri Teikari, Ashay Patel, Jean-Marie U-King-Im, Yee H Mah, James T Teo, Hans Rolf Jäger, et al. Latent transformer models for out-of-distribution detection. *Medical Image Analysis*, 90:102967, 2023.

[6] Cosmin I. Bercea, Michael Neumayr, Daniel Rueckert, and Julia A Schnabel. Mask, stitch, and re-sample: Enhancing robustness and generalizability in anomaly detection through automatic diffusion models. In *ICML 3rd Workshop on Interpretable Machine Learning in Healthcare (IMLH)*, 2023.

[7] Samet Akcay, Amir Atapour-Abarghouei, and Toby P Breckon. Ganomaly: Semi-supervised anomaly detection via adversarial training. In *Asian conference on computer vision*, pages 622–637. Springer, 2018.

[8] Carsten T Lüth, David Zimmerer, Gregor Koehler, Paul F Jaeger, Fabian Isenensee, and Klaus H Maier-Hein. Contrastive representations for unsupervised anomaly detection and localization. In *BVM Workshop*, pages 246–252. Springer, 2023.

[9] Ana Lawry Aguila, James Chapman, Mohammed Janahi, and Andre Altmann. Conditional vaes for confound removal and normative modelling of neurodegenerative diseases. In *International Conference on Medical Image Computing and Computer-Assisted Intervention*, pages 430–440. Springer, 2022.

[10] Mai P Ho, Yang Song, Perminder S Sachdev, Lei Fan, Jiyang Jiang, and Wei Wen. A prior-sampling conditional variational autoencoder for neuroimaging normative modelling: Benchmarking deep learning against statistical approaches. *Imaging Neuroscience*, 4:IMAG–a, 2026.
